# Differential adaptation and genic divergence underlying drought tolerance among rattlesnakes within a phylogenetic framework

**DOI:** 10.64898/2026.12.01.770528

**Authors:** Austin R. Biddy, Kenneth Ho, Griffin McDaniels, Derek Benson, Kenro Kusumi, Dale DeNardo, Greer A. Dolby

## Abstract

The genomic landscape of adaptation can encompass regulatory (*cis* or *trans*) or protein-coding regions, and mutations in these loci have different impacts on phenotype. How selection acts on these loci to generate complex phenotypes to environmental challenges, and how this varies over stages of divergence, are outstanding questions in evolutionary biology. The Sonoran Desert is spatio-temporally heterogeneous in the amount of precipitation received between the western and eastern portions of the desert. We used *Crotalus* rattlesnakes as a model species to study drought adaptations across this precipitation gradient with whole genome sequence data. Using a phylogenetically nested framework, we found diverged species had extensive adaptive evolution in many physiological systems, including metabolism, brain function and behavior, and vision, whereas less diverged comparisons had few to none. This implies that, despites inhabiting the same gradient of environmental challenges, populations under high gene flow may rely instead on epigenetic mechanisms for drought tolerance. If so, plastic mechanisms to accommodate environmental challenges may be an important resilience factor in response to future climate change.

## 1. INTRODUCTION

Elucidating the genomic loci underlying adaptation to environmental conditions is a central objective in evolutionary biology (Bomblies & Peichel, 2022). These loci can fall in *cis* or *trans* regulatory regions or within protein-coding genes, although mutations in these regions confer different molecular effects. Mutations in regulatory regions should be under less purifying selection because they primarily impact transcription factor binding and cueing of gene expression, but not protein composition or folding. For lineages under differential ecological selection, increasing divergence is expected to result in increasing accrual of mutations in protein-coding regions. Yet, theoretical work suggests early-stage adaptation may first occur in regulatory regions as a fast-acting way to meet environmental challenges (Stone & Wray, 2001; Wray et al., 2007; Ballinger et al., 2023). Depending on the environmental challenge, phenotypes can be simple (achieved through a single locus), but adaptive phenotypes to extreme environments may be complex, impacting multiple genes in multiple different physiological systems (Yeaman, 2022).

Some adaptations are predictable *a priori*, such as those to withstand hydrostatic pressure and improve lung capacity at ocean depth (Xu et al., 2025; Zhang et al., 2025), ion channel transport and vision in acidic, low-light watersheds (Ozerov et al., 2022), hypoxia and erythrocyte physiology at high altitudes (Zhang et al., 2021; Cicconardi et al., 2020), and energy metabolism and anti-freezing responses to cold deserts (Nowak et al., 2021, Bista et al., 2023, Dussex et al., 2025). Warm, arid environments serve as an excellent model system to investigate the evolution and adaption of complex phenotypes, as tolerance of such environments requires a suite of mechanisms ranging from behavioral to physiological adjustments. Canonical desert adaptations include modifications of water reabsorption in the kidney, UV DNA damage repair, and water and lipid metabolic budgets (Rocha et al., 2021; Peng et al., 2023). While perhaps not expected *a priori*, recent results found that circadian/circannual genes and associated promoters were under selection or highly differentiated in response to UV and precipitation differences in southwestern deserts (Baty et al., 2025; Mellor et al., 2025). While loci underlying circadian/circannual processes may be surprising, non-photic entrainment has been associated with resource availability (Trzeciak & Steele, 2022; Shankara et al., 2022) and is a logical adaptation in retrospect. Arid ecosystems can pose an extreme challenge to organisms due to the paucity of resources that may rely on precipitation, which is challenged by the tradeoff when resources are available during unfavorable thermal or hydric conditions.

Desert organisms often deploy a suite of physiological and behavioral strategies to survive prolonged drought conditions. For example, organisms, especially ectotherms, may use water stored in tissues as a reservoir to maintain a hydric state (Davis & DeNardo, 2007; Brusch et al., 2018), modulate activity to limit cutaneous water loss (Davis and DeNardo, 2009; Benson et al., 2025), lower metabolic rates to preserve energy stores (McCue, 2007), and avoid heat and UV radiation that can cause DNA damage. In addition to when water resources are limited, desert organisms must effectively process environmental information and cues when searching for scarce or patchily distributed resources. For example, African savannah elephants in semi-arid ecosystems use spatial memory and cognition to follow a least cost path to water resources (Polansky et al., 2015), reducing energy spent and water lost than if the movement was not informed by spatial memory. Sensory cues can influence spatial cognition and hippocampal activity (Bellistri et al., 2013) and therefore might be expected to play a role in resource-limited environments (Geva-Sagiv et al., 2015). When resources, such as water, occur seasonally, adapting to temporal cues can be important for resource acquisition. There could therefore be a mechanistic link between abiotic cues (e.g., light, somatosensation, olfaction, etc.), hippocampal activity, and spatio-temporal cognition. While adaptation to drought might be assumed to rely on physiological tolerance of high osmolality or efficient water retention, these examples show a variety of mechanisms that can also play a role in a complex phenotype such as drought tolerance.

The Sonoran Desert is a good natural laboratory for studying adaptation to xeric environments. It is spatially heterogeneous with 6 ecoregions, and it is climatically heterogeneous with a west-east seasonal precipitation gradient (Figure 1A). The desert experiences winter rains from the Pacific Ocean, and for the remainder of the year, the western portion receives minimal rainfall and is considered hyper-arid (Figure 1B). In contrast, the eastern portion experiences both winter storms and summer precipitation from the North American monsoon, and aridity fluctuates (Figure 1B). Although precipitation (especially the monsoon) is interannually variable, there is a contrasting arid index between these parts of the Sonoran Desert that is emphasized by contrasts in plant flowering phenology (Hart et al., 2025). It is predicted that this region will have an increase in summer temperatures by ∼5°C at the end of the century (Cayan et al., 2013) with lower water availability from snowmelt and watersheds (Miller et al., 2021). Understanding the protein coding vs. regulatory changes that underlie early evolution of complex arid phenotypes remains an important topic that is not well understood.

**Figure 1.**
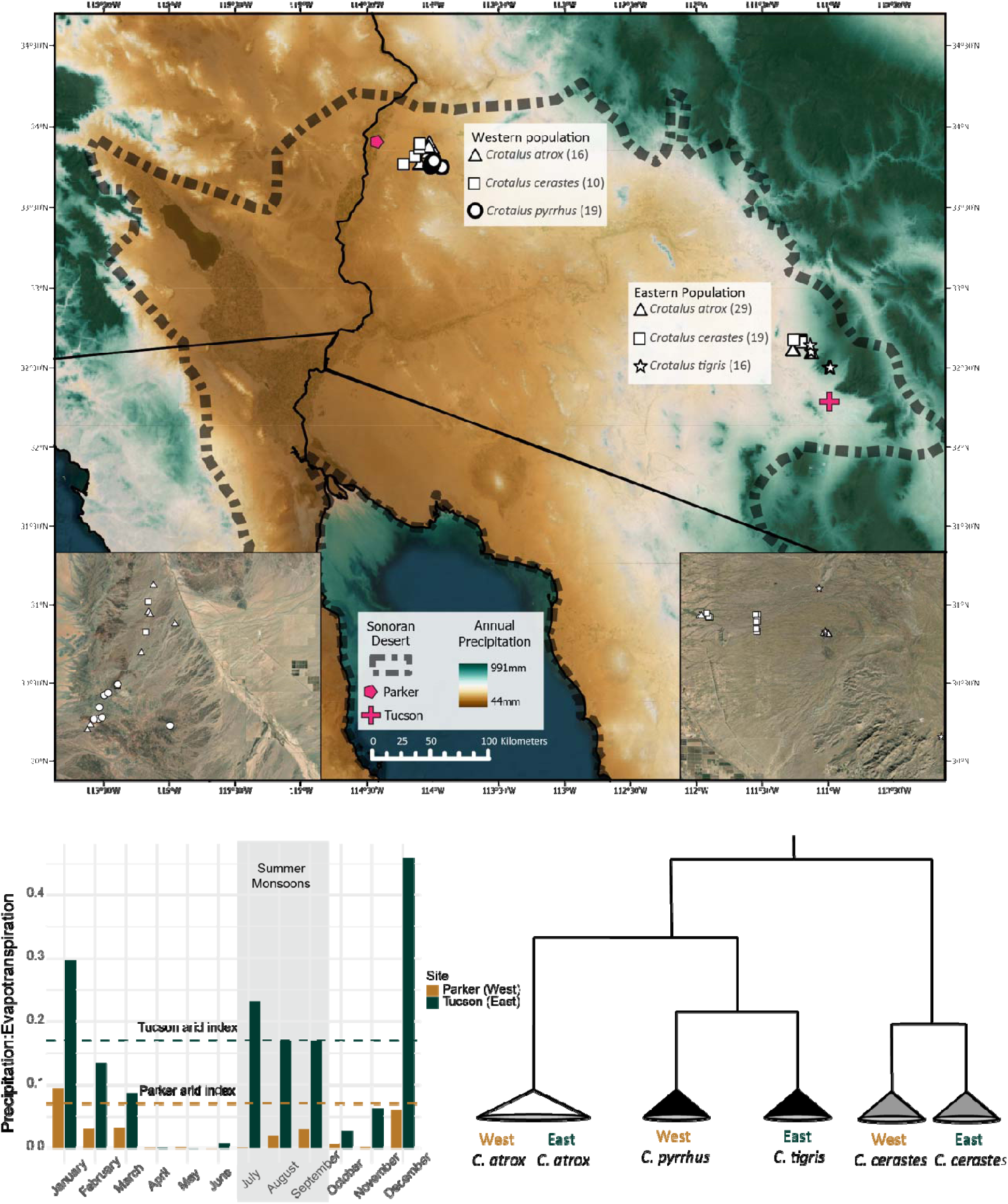
Spatio-temporal variation in precipitation and lineage divergence study design. A) Annual precipitation across the Sonoran Desert (outlined with a dashed line). In the west, we sampled 16 *Crotalus atrox* (triangles), 10 *C. cerastes* (squares), and 19 *C. pyrrhus* (circles). In the east, we sampled 29 *C. atrox*, 19 *C. cerastes*, and 16 *C. tigris* (stars). Inset maps at the bottom corners show the sampling at a finer scale in the west (bottom left) and east (bottom right). The pink polygons represent Arizona Meteorological (AZMet) stations; we curated precipitation and evapotranspiration data collected from these stations to quantify an arid index for each population sampled. B) Median precipitation:evapotranspiration from 2016-2025 varies between populations and seasonally. Upticks in this ratio coincides with summer monsoons. An annual mean value is reported for the arid index at the Tucson station (0.17) and the Parker station (0.7). C) A mock phylogenetic framework representing the study design. The distance between lineages and grayscale color gradation (corresponding to Fig 2 & 3) are indicative of predicted lineage divergence between sampled pairs.

**Figure 2.**
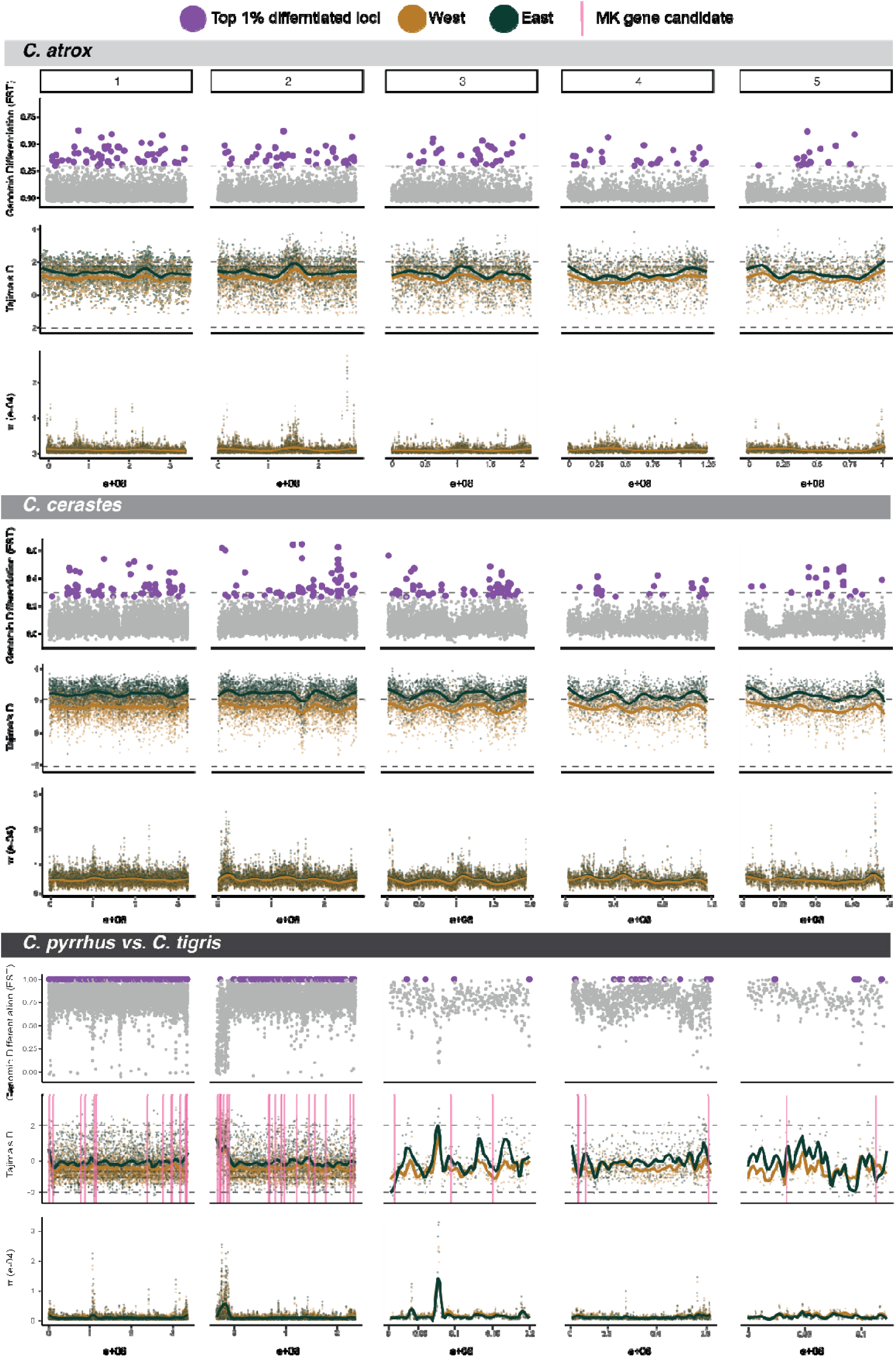
Distribution of population genetic statistics (FST, Tajima’s D, nucleotide diversity) along the first five chromosomes for *Crotalus atrox*, *C. cerastes*, and *C. pyrrhus* vs. *C. tigris.* The color of the text boxes corresponds to the predicted lineage divergence and correspond to Figs 1 & 3. The top 1% differentiated loci are in purple. For Tajima’s D and nucleotide diversity, windowed values are orange (west) and teal (east). Candidate loci under selection from the McDonald-Kreitman test are shown as pink bars in the Tajima’s D plot.

*Crotalus* (Viperidae) species are Nearctic rattlesnakes that are thought to have diversified in the Chihuahuan and Sonoran Desert during the late Miocene and early Pliocene (Rautsaw, 2022). Arid climatic niches are the putative ancestral niche for squamates (Pie et al., 2017), but many species have expanded into more mesic niches (e.g., *Crotalus adamanteus*). *Crotalus* phylogeography and speciation/diversification (Schield et al., 2015; Myers, 2017; Myers et al., 2019; Myers, 2021; Rautsaw, 2022; Myers et al., 2024; Farleigh et al., 2026), venom (Margres et al., 2021; Hirst et al., 2024), and chemosensory/vomeronasal systems (Hogan et al., 2021) have been well-characterized. *Crotalus* species have adapted a suite of physiological functions to survive prolonged droughts and resource pulses within these deserts, including tolerance of very high blood osmolality values (water:solute ratio), with high osmolality values indicating dehydration. Humans have an upper tolerance range of 285–295 mOsm kg^-1^ (Verbalis, 2003) while *Crotalus* osmolality can range from 277–436 mOsm kg^-1^ under experimental conditions (Brusch & DeNardo, 2017). However, Benson et al., (2025) found that *Crotalus* spp. in the western Sonoran Desert can maintain relatively moderate osmolalities (304-332 mOsm kg^-1^) during the summer despite increasing aridity and prolonged drought. Additional desert adaptations include remarkably low metabolism (McCue, 2007) and minimal daytime activity (Benson et al., 2025) to reduce exposure to heat and UV. Like desert tortoises, *Crotalus* spp. sense incoming rain (Medica et al., 1980) and will emerge prior to rainfall to opportunistically drink (Repp & Schuett, 2008; McIntyre et al., 2025). This is their main source of water because metabolic water does not sufficiently maintain their hydric state (Murphy & DeNardo, 2019). Despite being symbols of desert adaptation, we do not at present know the underlying genetic mechanisms that enable *Crotalus* species to adapt to xeric environments, whether selection repeatedly targets the same genic regions and physiological or behavioral themes across species, and whether the nature of these varies with phenotypic divergence.

To expand our knowledge about adaptations underlying prolonged drought in arid environments, we employed a phylogenetically nested framework across three lineage pair replicates that each have populations in the west and east portions of the Sonoran Desert xeric gradient (Figure 1): *C. atrox* (little divergence), *C. cerastes* (subspecies divergence), and *C. pyrrhus* and *C. tigris* (species-level divergence). At the ends of this design, *C. atrox* is expected to have high ongoing gene flow that can impede differential adaptation whereas *Crotalus tigris* and *C. pyrrhus* are closely related species without introgression (Farleigh et al., 2026) that we expect have evolved protein-coding differences, enabling us to assess the role of local genomic adaptation under different levels of gene flow. We hypothesize that increasing lineage divergence will associate with higher coding sequence changes, but the thematic targets of selection will be similar across pairs. We also hypothesize that genes under selection will relate to canonical physiology (e.g., kidney function) as well as resource acquisition (temporal or spatial cues).

## 2. METHODS

### 2.1 Arid index

To quantify the aridity gradient, we calculated the standard ratio of precipitation to evapotranspiration: the amount of rain received relative to the amount of water that plants lose via evapotranspiration. We pulled monthly precipitation and evapotranspiration data from 2016–2025 from the Arizona Meteorological Network (https://azmet.arizona.edu) and took the annual mean to quantify the arid index and then the median for each month and calculated the ratio because summer monsoons in the Sonoran Desert have high interannual variability. The seasonal fluctuations in precipitation:evapotranspiration demonstrate the changes in microclimate between the western and eastern sites. We plotted these ratios in R v4.4.0 (R Core Team, 2024) with ggplot2 v.4.0.3 (Wickham, 2016). We used standard arid index thresholds based on mean annual values to classify the arid index of each site (UNEP, 2026): hyperarid < 0.05, arid 0.05–0.2, and semi-arid > 0.2.

### 2.2 Sampling & sequencing

We sampled eastern and western Sonoran Desert populations of *Crotalus* spp. for whole genome sequencing (WGS) in 2022–2024 from late March to late May, with some *C. tigris* samples collected in September and October. Blood was drawn from the caudal vein with ethylenediaminetetraacetic acid (EDTA) coated syringes to prevent coagulation. Whole blood was submerged in RNA*later* (AM7020; ThermoFisher Scientific) and frozen at −80°C. Handling of wildlife followed ASU IACUC protocols 21-1860R and 24-2089R and was compliant with Arizona Game and Fish Department scientific activity licenses SP680481, SP798933, and SP483685. From the eastern Sonoran Desert, we sampled *C. atrox* (n = 29), *C. cerastes* (n = 11), and *C. tigris* (n = 16); from the western Sonoran Desert, and *C. atrox* (n = 16), *C. cerastes* (n = 10), and *C. pyrrhus* (n = 22). Blood samples were shipped to Yale Center for Genomic Analysis for DNA extraction, Illumina library preparation, and sequencing. Reads were sequenced on an Illumina NovaSeqX at a target of ∼10x per individual.

### 2.3 Data processing

We used FASTQC v0.11.5 (Andrews, 2010) and MULTIQC to assess quality of raw reads. Reads were trimmed with bbduk.sh with BBMAP v38.18 (Bushnell B., sourceforge.net/projects/bbmap/) via adapters identified by BBMAP and a kmer approach: ktrim=r k=23 mink=11 hdist=1 tpe=f tbo=f. We indexed the reference genome with BWA, and BWA-MEM was used to map sequences to the reference. Since ther were two published reference genomes available – *Crotalus pyrrhus* (Farleigh et al., 2026) and *Crotalus ruber* (Hirst et al., 2024) – with varying phylogenetic distances from our species, we mapped to both reference genomes and calculated mapping statistics with SAMTOOLS. We inspected box plots of mapping distributions and used this to inform which reference genome to use for each lineage comparison. We used a Wilcoxon signed-rank test in R to determine statistical differences between mapping rate percentages within each species for each reference genome (Fig S1). The reference with the better mapping rate was used for each population pair. We used MOSDEPTH (Pedersen & Quinlan, 2018) to calculate coverage of the mapped reads (Table S1).

SAMTOOLS v1.3.1 (Danecek et al., 2021) was used to convert SAM to BAM files and index the binary mapping files. Duplicate reads were marked and removed with PICARD v2.18.29-0 (http://broadinstitute.github.io/picard). We separated each reference genome scaffold into its own file and ran HaplotypeCaller in GATK4 v4.0.5.1-0 (Van der Auwera & O’Connor, 2020) in parallel with default settings. However, the mapping for *C. cerastes* was lower than the other species so we modified parameters to prevent VCF file truncation: --interval-padding 0 --min-pruning 1 --min-base-quality-score 0. Low-quality variants (e.g., missing, quality, depth) were removed downstream with VCFTOOLS. GATK defaults to calling variants on diploid chromosomes, so variants on sex chromosomes were called separately to control for ploidy differences (i.e., --ploidy 1 was set for female Z and W chromosomes separately). We created a database of all intervals with GenomicsDBImport, so we could use GenotypeGVCFs for genotyping on each individual scaffold. Thus, genotype quality on one scaffold (e.g., Z chromosomes) could not impact the genotype calls for another scaffold. For the remainder of our statistics, we only included autosomes; sex chromosomes were removed. Finally, all intervals were combined with PICARD’S MergeVcfs.

We assessed histograms of missingness, quality, and depth to determine filtering parameters for each lineage comparison separately, which differ due to differences in phylogenetic distance between our species and the reference genome. Minimum and maximum depth were selected based on the density peak and the mean depth multiplied by two for ploidy, respectively. These filtering parameters were implemented with VCFTOOLS. This produced the full, filtered dataset used for downstream tests of selection.

We made a second autosome dataset of unlinked SNPs using PLINK to prune for linkage disequilibrium, removing linked variants, with these parameters: --indep-pairwise 50 10 0.1 (a very conservative r^2^ coefficient). We used this output as a second dataset for analyses that require or assume independent alleles. We used PLINK and this unlinked dataset to generate a PCA per lineage comparison. In *C. atrox*, there was a split between sexes along PC2. We used PLINK2 to calculate allele loadings and then extracted the top 1% of loadings. We looked at their spatial distribution across the genome and ran linear models to determine if the sex split was driven by a batch effect (e.g., different sequencing lanes).

### 2.4 Population genetic statistics

Using the unlinked dataset, sliding window FST was calculated with VCFTOOLS for each lineage comparison, using standard 100 kb sliding windows and a 50 kb step size. Nucleotide diversity and Tajima’s D was calculated for each population with VCFTOOLS and the same window and step size as FST. We investigated genes within the top 1% of differentiated windows from FST to ascertain what loci may be differentiating inclusive of regulatory regions (promoter, UTRs). Promoters were defined as 1 kb upstream of the annotated transcription start site (Sur & Taipale, 2016). FST results were cross-referenced with genomic features (Fig S2) to see the quantity of distribution of features most differentiated by lineage pair.

### 2.5 Demographic history inference

Effective population size affects allelic loss and the efficacy of natural selection to act on beneficial alleles, both of which could affect our comparison of selection between lineage pairs. Therefore, we reconstructed ancestral demography per population with two complementary approaches.

#### 2.5.1 SMC++

We used REPEATMODELER v2.0.7 to generate de novo repeat libraries for both reference genomes, followed by REPEATMASKER v4.2.1 to mask interspersed repeats and low-complexity regions (Flynn et al., 2020; Smit et al., 2015). Additionally, we excluded sex chromosomes and autosomal scaffolds less than 200 kb from the reconstruction via a scaffold-level BED mask. For each population, we selected six individuals with comparably high sequencing coverage and low proportions of missing genotypes. Six was chosen as enough biological replicates while remaining computationally feasible. Mean sequence depth ranged from 4.33 – 7.59, and missingness ranged from 0.022 – 0.098 (Table S2). We generated population-level consensus masks by combining contiguous low-coverage tracts per individual (≤1x, ≥10 kb), retaining only regions shared by at least four of six individuals. Intervals from REPEATMASKER, population-level masks, and scaffold-level masks were merged via BEDTOOLS v2.31.1 to define final masked regions excluded from SMC++ (Quinlan and Hall, 2010; Terhorst et al., 2017). We ran SMC++ per-scaffold for each population, excluding the final masked region with the ‘--mask’ argument, using ‘--missing-cutoff 2000’, ‘--regularization-penalty 4’, and assuming a germline mutation rate of 1.0×10^-8^ mutations per site per generation (Bergeron et al., 2023; Perry et al., 2018; Schield et al., 2021). Demographic reconstruction models were initially run for up to 20 iterations. Because neither *C. cerastes* population met the convergence criterion within this limit, the maximum was increased to 30 iterations; the eastern and western populations subsequently converged at iterations 25 and 27, respectively (Table S3).

#### 2.5.2 StairwayPlot2

In a complementary approach that reconstructs more recent demography, we generated site frequency spectra (SFS) from the previously generated BAM files using ANGSD v0.940 and estimated effective population size (Ne) through time using STAIRWAYPLOT v2.1.3 (Liu & Fu, 2020). We filtered all BAM files to retain only autosomal scaffolds; we excluded the Z chromosome, W chromosome, and mitochondrial sequences, as these have different effective population sizes than autosomes. Filtered BAMs were produced using SAMTOOLS view with the scaffold list and subsequently indexed.

Site allele frequency (SAF) likelihood files were generated for each population using ANGSD v0.940 with the SAMTOOLS genotype likelihood model (-GL 1), treating the respective reference genomes as an ancestral state proxy (-doSaf 1). No additional quality filters (e.g., -minMapQ, -minQ) were applied because the VCFs were filtered prior. The folded SFS was then estimated from each SAF file using REALSFS with 100 EM iterations and 8 parallel threads (-maxIter 100 -P 8 -fold 1).

For each population, the L parameter was calculated by summing all SFS bins through the nseq/2 polymorphic bin. Only the polymorphic bins were passed to STAIRWAYPLOT. STAIRWAYPLOT v2.1.3 was run using a folded SFS configuration (whether_folded: true) with all singleton bins included (smallest_size: 1). We used a mutation rate of 1.0 x 10^-8^ substitutions per site per generation and a generation time of 3.3 years, consistent with published estimates for *Crotalus atrox* (Castoe, et al., 2007). Two hundred bootstrap replicates were run across four breakpoint configurations (nrand: 4, 8, 12, 16) with 67% of data used for training. The x-axis was scaled from 100 to 2,000,000 years to focus visualization on the biologically relevant time window and avoid compression of the demographic signal by the high density of recent time points generated by the model.

### 2.6 Selection scans

We used two different approaches to calculate loci under positive selection. Within each population, we calculated ω values from dN/dS with GENOMEGAMAP (Wilson et al., 2020), which calculates synonymous and nonsynonymous polymorphism ratio. We compared results between populations for each lineage comparison. Generally, a ω > 1 indicates positive selection. We took a conservative approach for detecting loci under positive selection; if ω was > 2 in one population but < 2 in the other population, we determined that locus was under divergent positive selection. If ω was > 2 for each population, that indicated parallel positive selection. While dN/dS was applied to all three lineage comparisons, the statistic relies on variation in allele frequencies in coding regions (Wilson et al., 2020), and there was an abundance of fixed differences between *C. pyrrhus* and *C. tigris*. Such fixed differences could impact loci under selection, although they can arise from neutral processes too.

To accommodate the fixed differences between *C. pyrrhus* and *C. tigris*, we used a McDonald-Kreitman (MK) test (McDonald & Kreitman, 1991) because it leverages a 2×2 contingency table for nonsynonymous/synonymous mutations and whether they are fixed/polymorphic. In RStudio, we calculated the allele frequencies and genotypes, calling which genotypes were fixed or polymorphic. The VARIANTANNOTATION v1.50.0 package was used to determine if variants were synonymous or nonsynonymous. We calculated a neutrality index (NI; (Pn/Ps)/(Fn/Fs)) to estimate deviations from neutral expectations (NI < 1 suggests positive selection and NI > 1 indicates purifying selection). Loci that had < 4 nonsynonymous variants were removed. In addition, we ran a Fisher’s exact test to calculate significance. We corrected for multiple hypothesis testing with the Benjamini-Hochberg method; however, none of the genes had significant adjusted p-values. This is unsurprising because the MK test lacks power if counts are low (Andolfatto, 2008; Parsch et al., 2009) and divergence is recent (River-Colón et al., 2026). Thus, genes that with a nominal p-value < 0.05 and had a NI < 1 (effect size) were selected as candidate genes under positive selection (Brown et al., 2025; Popkin-Hall et al., 2025). These genes were further validated with NCBI ORFFINDER and checked for pseudogenization. To determine putative functional effects, we used INTERPROSCAN (Blum et al., 2025; Paysan-Lafosse et al., 2025) to determine if fixed nonsynonymous substitutions were in known protein domains. INTERPROSCAN searches for protein signatures from multiple protein prediction databases (e.g, PFAM, SMART, etc.). Subsequently, we used ALPHAFOLD3 (Abramson et al., 2024) to generate protein structures; then, we used CHIMERAX and the command *matchmaker* (Meng et al., 2023) to calculate root mean square deviations (RMSD) between the protein structures. This statistic quantifies the differences between predicted biomolecular structures.

### 2.7 Functional enrichment and validation

We used two complementary approaches to summarize biologically meaningful themes from the candidate gene lists. First, we used g:Profiler to assess functional enrichment of the most differentiated loci from our FST results for each lineage pair, and we did this separately for loci under positive selection calculated by the MK test between *C. pyrrhus* and *C. tigris*. We used the human genome as the reference and used a Benjamini-Hochberg correction for multiple hypothesis testing. In a second complementary gene-based approach, we visualized protein-protein interaction networks with STRING v12.0 (STRING Consortium 2025), again selecting human as reference, medium confidence (0.40, default), and an epsilon parameter of 3 for DBSCAN clustering.

Using the themes provided above, we manually curated gene functions using GeneCards: The Human Gene Database (https://www.genecards.org/) and translated the known functions in model organisms to rattlesnakes accounting for fundamental differences in anatomy and physiology. Genes were manually reviewed by two researchers independently (AB and GD) and only agreeing interpretations were retained.

## 3. RESULTS

### 3.1 Sequencing

Across samples, read coverage ranged from 3.2x – 12.9x, with a median of 4.5x (*C. atrox*), 4.7x (*C. cerastes*), 4.6x (*C. pyrrhus*), and 5.1x (*C.tigris*) (Table S1). One *C. pyrrhus* individual deviated from the other individuals along PC2 in the PCA; its mean coverage was 0.3x and was subsequently removed from the dataset.

### 3.2 Mapping rates

Mapping rates varied by phylogenetic distance between species and the reference genome used. Against the *C. ruber* reference genome, mapping rates were 94.5% (*C. atrox*), 88.3% (*C. cerastes*), 92.5% (*C. pyrrhus*), and 92.9% (*C. tigris*). Against the *C. pyrrhus* reference genome, mapping rates were 93.9% (*C. atrox*), 89.3% (*C. cerastes*), 95.9% (*C. pyrrhus*), and 93.9% (*C. tigris*). Based on a Wilcoxon signed-rank test comparing mapping rates among species, there was a statistically significant difference (p < 0.05) among mapping rates to the reference genomes for each species (Figure S1). Therefore, we used the *C. pyrrhus* reference genome for the west and east *C. cerastes* lineage comparison and the *C. pyrrhus*/*C. tigris* lineage comparison; we used the *C. ruber* reference genome for the west and east *C. atrox* lineage comparison.

### 3.3 Variants after quality filtering and LD pruning

#### 3.3.1 C. atrox

After quality filtering with VCFTOOLS, there were 454,034 biallelic SNPs across autosomes: 74% intergenic, 22% intronic, 3% exonic, and 1% putative promoters (Fig S2). Strict linkage pruning resulted in 46,606 biallelic SNPs: 75% intergenic, 20% intronic, 2% exonic, and 2% putative promoters (Fig S2). Principal Components Analysis separated west/east *C. atrox* along PC1 (10.6 %). PC2 (6.5%) yielded a clear split between sexes (Figure S3A), which was unexpected as allele frequencies should not vary by sex on autosomes. Removing the top 1% of loadings (466 loci) on PC2 removed the sex-specific signal (Fig S3A). These loci were distributed across the genome with no clear spatial pattern. We used a linear model in R to determine if PC2 loadings were associated with sex and/or batch effects. Linear models showed that the strongest difference in PC2 loadings were driven by differences in sex (p < 0.0005). Batch effects had a significant effect on PC2 loading variability at one lane (p = 0.01), but the other four lanes had nonsignificant effects on PC2 loading variability (p > 0.05). Because sex-specific allele frequencies could be a technical artefact and impact population genetic inferences (Chen et al., 2025), we removed these loci if they were in high FST windows. We chose to remove these because our study design is not well suited to studying biological phenomena that underly changes in allele frequencies between sexes (e.g., sexual antagonistic selection, intralocus conflict) based on sequencing depth and sample size.

Between the west and east population, mean FST was 0.03, which is low and reflects our expectation of high gene flow where this is a comparison of populations with negligible divergence. The top 1% FST threshold was 0.30 (279 SNPs): Intergenic = 209 (73%), intron = 69 (25%), and putative promoter = 5 (2%) (Fig S2). Of these 5 putative promoter variants, only 1 was upstream of an annotated gene, *INSIG2* (Insulin Induced Gene 2).

For eastern *C. atrox*, mean Tajima’s D was 1.25 and mean nucleotide diversity (π) was 1.08e-05. For western *C. atrox*, mean Tajima’s D was lower but still positive at 0.94, and π was similar at 1.12e-05. This suggests that there is either balancing selection or recent population contraction in both populations.

#### 3.3.2 C. cerastes

After quality filtering with VCFTOOLS, there were 3,951,302 biallelic SNPs across autosomes: 76% intergenic, 21% intronic, 2% exonic, and 1% putative promoters (Fig S2). Strict linkage pruning resulted in 156,584 biallelic SNPs: 76% intergenic, 21% intronic, 2% exonic, and 1% putative promoters (Fig S2). Principal Components Analysis separated *C. cerastes* subspecies along PC1 (14.4%) (Fig S3.C). Between west and east populations, mean FST was low at 0.06, but slightly higher than *C. atrox* which supports that this lineage pair is slightly more differentiated than *C. atrox*. The top 1% FST threshold was 0.27 and yielded 1,274 SNPs (more than *C. atrox*): Intergenic = 1026 (80%), intron = 229 (18%), exon = 12 (1%), and putative promoter = 7 (1%). Variants in eighteen of the top differentiated regions co-located to promoters and coding regions (Figure 4). The *HAX1* gene (HCLS1-associated protein X-1) had a top differentiated variant in a putative promoter and exon. Ten of the top differentiated loci were involved in cytoskeletal processes (Fig S3). The top 1% differentiated loci in promoter and exon regions were not enriched for any GO terms. STRING interaction networks for both genomic features did not show clustering (Fig 3).

**Figure 3.**
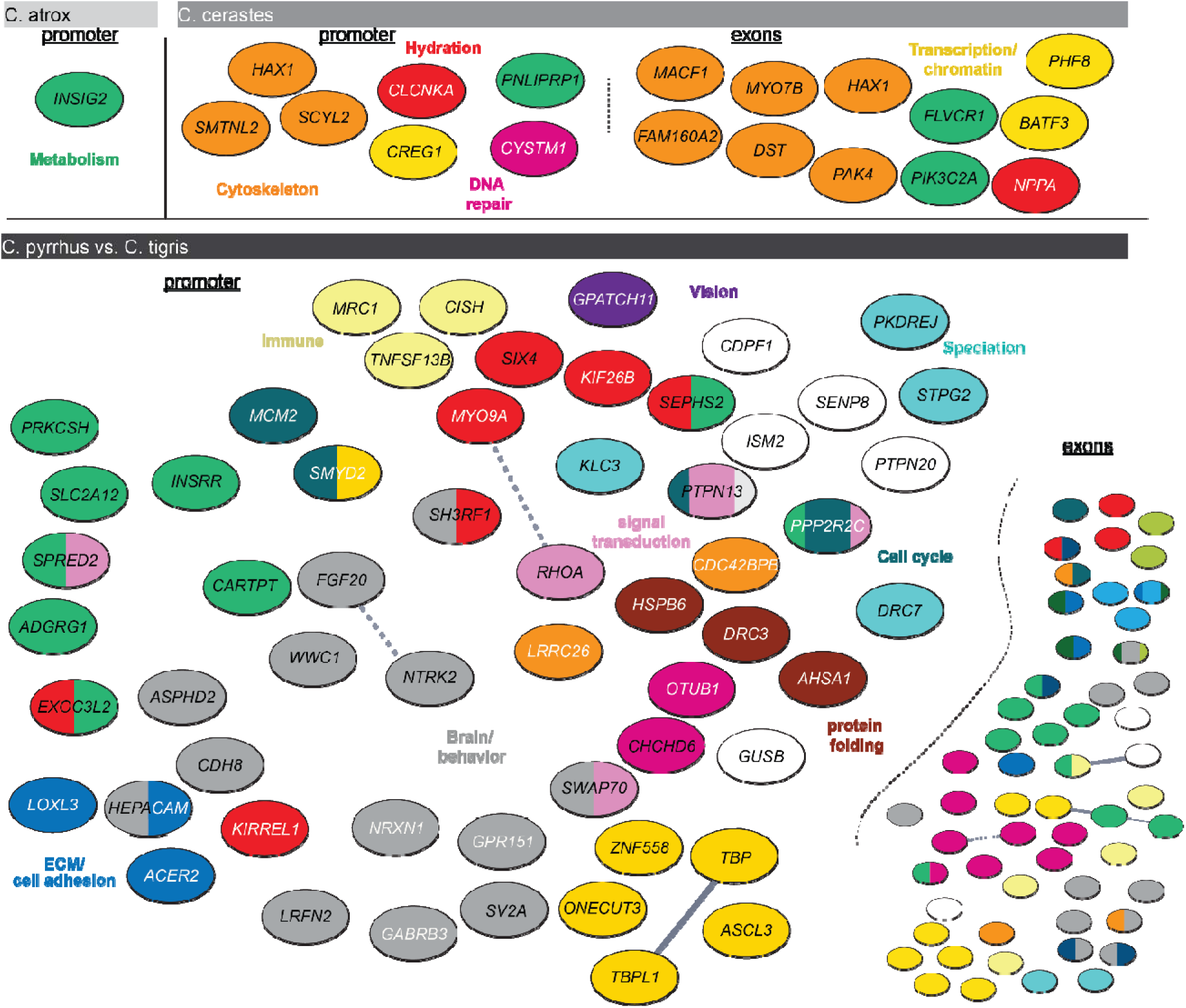
Protein interaction networks for highly differentiated genes (FST > 1%) for (a) *C. atrox*, (b) *C. cerastes*, and (c) *C. tigris* vs. *C. pyrrhus*. There were no exonic variants for *C. atrox* in highly differentiated windows. Genes are colored by the same functional themes as in Fig 4. The proportion of putatively functional promoter and exonic variants increase with phylogenetic distance (represented by darkness of the heading of each panel). For detailed gene IDs of exonic variants in panel C, see Fig S7.

**Figure 4.**
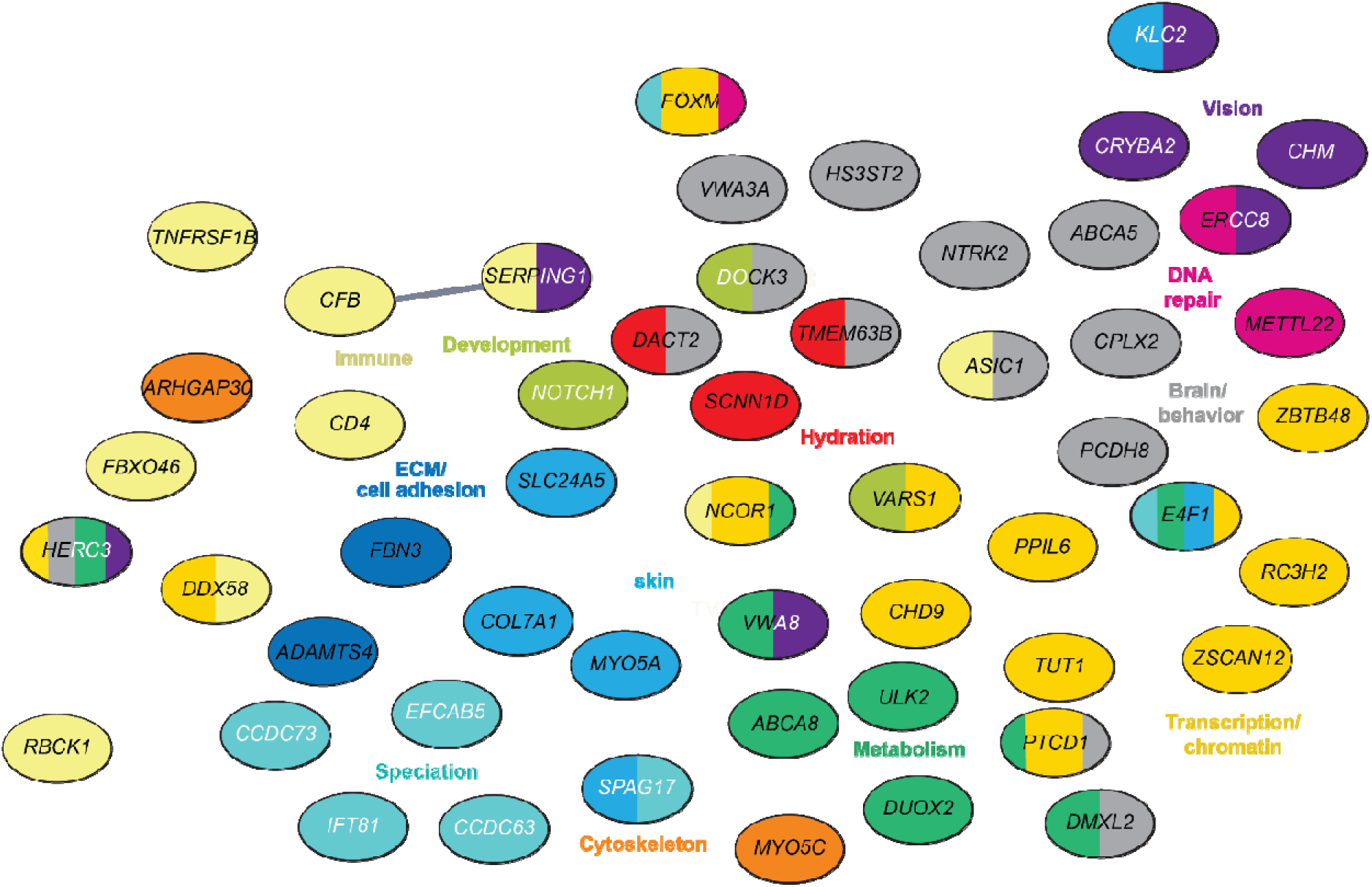
Protein interaction networks for genes under positive selection determined by McDonald-Kreitman test between *C. tigris* vs. *C. pyrrhus*. Genes are colored by the same functional themes as in Fig 3.

**Figure 5.**
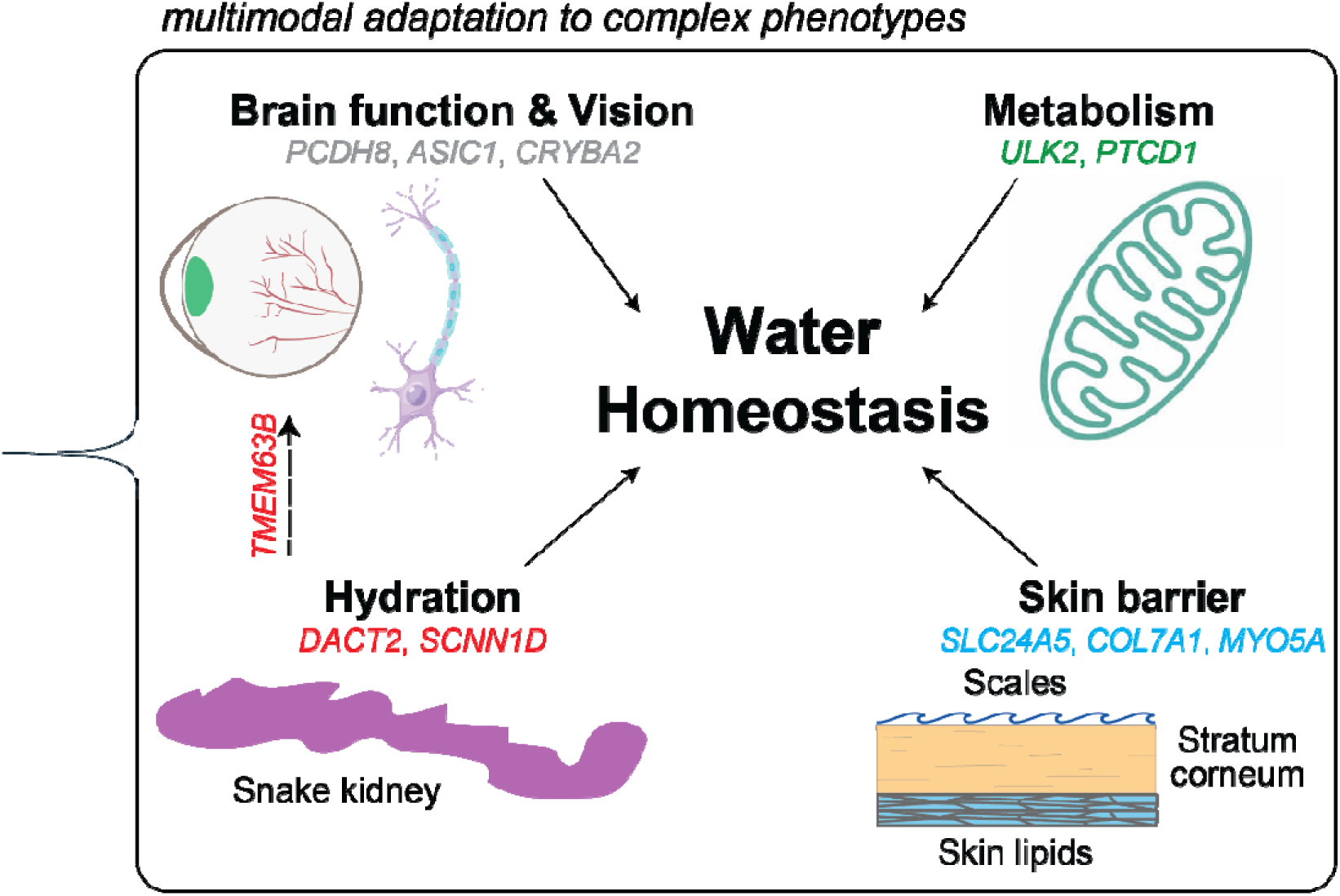
Conceptual diagram of the multimodal adaptations to complex phenotypes (e.g., water homeostasis). Gene ID colors correspond to Fig 4. Loci under selection are putatively involved in brain function, vision, metabolism, hydration, the renal system and skin barrier.

For eastern *C. cerastes*, mean Tajima’s D was 2.25, and mean π was 3.75e-05; For western *C. cerastes*, mean Tajima’s D was 1.50, and π was 3.53e-05, again suggesting that there is either balancing selection or recent population contraction occurring in both populations.

#### 3.3.3 C. pyrrhus and C. tigris

After quality filtering with VCFTOOLS, there were a large number (9,637,882) of biallelic SNPs across autosomes: 74% intergenic, 23% intronic, 2% exonic, and 1% putative promoters (Fig S2). Strict linkage pruning resulted in 192,626 biallelic SNPs: 74% intergenic, 23% intronic, 2% exonic, and 2% putative promoters (Fig S2). Principal Components Analysis separated *C. pyrrhus* and *C. tigris* along PC1 (84.7%) (Fig S3D). Between these species, mean pairwise FST = 0.80, which is much greater than that for *C. atrox* and *C. cerastes* population pairs, reflecting the fact that *C. pyrrhus* and *C. tigris* are closely related but distinct species. There was an excess of fixed alleles between these two species (∼5K SNPs): Intergenic = 3656 (74%), intron = 1152 (23%), exon = 74 (2%), and putative promoter = 71 (1%).

The top 1% differentiated loci in promoter regions were enriched for 46 biological processes GO terms (Table S4), with 10 involved in neuronal synaptic processes. The number of fixed alleles in promoter loci ranged from 1–6 (median = 1). Based on GO terms and detailed interpretation of gene functions, many of these loci were involved in metabolism, transcription, development, neurological processes, DNA damage response, renal collector cells, speciation, and immune responses. Several of the neurological-related loci interacted with each other in the STRING network (Fig 3). A unique process in this dataset protein folding (n = 3). Interestingly, there were eight genes involved in hippocampal processes, and the *NTRK2* promoter was the only promoter that had a fixed variant and was a candidate locus under selection (see below). The putative *TBPL1* promoter had the highest number of fixed alleles (6), and this gene is a transcription factor involved in sperm development. Five other putative promoter loci had 4 fixed variants: *CISH* (immune), *CYP2G1* (transcriptional regulation), *GUSB*, *ISM2* (DNA damage), *PRKCSH* (metabolism). Fixed variants in putative promoters between these two species likely have implications for altering transcription factor binding and expression of these genes. The top 1% differentiated loci in exons were not enriched for any biological processes GO terms. However, based on GeneCards and published data, many of these genes were involved in DNA repair, brain functions, and immune responses (Fig S7).

For *C. tigris*, mean Tajima’s D was −0.13, and mean π was 8.38e-06. For *C. pyrrhus*, mean Tajima’s D was −0.51, and π was 9.98e-06. This suggests that there is either an accumulation of rare alleles or population expansion.

### 3.4 Demographic history

Demographic reconstruction (SMC++) indicated that *C. atrox*, *C. pyrrhus*, and *C. tigris* had low Ne towards present-day, without much change or variation. *Crotalus cerastes* showed a decrease in Ne towards present-day. Outputs from STAIRWAYPLOT2 showed population contractions for both populations of *C. cerastes*. *Crotalus atrox*, *C. pyrrhus*, and *C. tigris* had population contractions with subsequent expansions. *Crotalus cerastes*, *C. pyrrhus*, and *C. tigris* reconstructions were consistent with Tajima’s D results, whereas *C. atrox* had positive Tajima’s D values – indicative of a population contraction and high intermediate-frequency alleles – while the demographic reconstructions showed a recent population expansion. Therefore, *C. pyrrhus*, *C. tigris*, and possibly *C. atrox* have more rare alleles from population expansion for natural selection to act upon.

### 3.5 Selection tests

We used two different selection statistics to estimate positive selection for our lineage pairs. dN/dS is a ratio of nonsynonymous to synonymous mutations. There were no loci under positive selection detected within *C. atrox* or *C. cerastes,* suggesting either local adaptation is swamped by gene flow or differential selection has not had time to arise. In contrast, comparing *C. pyrrhus* and *C. tigris* yielded 230 genes under selection. DBSCAN clustering in STRING showed among these genes were 5 density-based clusters, but all were couplets (Fig S8).

In a second complementary approach, the McDonald-Kreitman (MK) test yielded 57 candidate loci under selection between *C. pyrrhus* and *C. tigris* (Fig S9). This test could not be done on the other pairs because they had no fixed differences. The number of CDS variants ranged from 8–129 (median = 6). The number of putative promoter variants for these loci ranged from 0–34 (median = 10). Genes from the MK test were functionally enriched in three GO IDs: GO:1904747 (Positive Regulation of Apoptotic Process Involved in Development), GO:1902339 (Positive Regulation of Apoptotic Process Involved in Morphogenesis), GO:0003332 (Negative Regulation of Extracellular Matrix Constituent Secretion). However, only *NOTCH1* and *TNFRSF1B* were found in these GO IDs, and NOTCH1 is a hub gene involved in many developmental and post-developmental processes. With a relatively low number of candidate loci under selection, GO enrichment analyses might not yield many significant GO terms (Pavlidis et al., 2012). Our more detailed manual categorization of the 57 candidate loci based on gene function databases and knowledge from literature (Table 4) yielded several themes: hippocampus, kidney/hydration, metabolism, skin, transcription/chromatin remodeling, and vision. Two genes overlapped between dN/dS and MK tests: *SCNN1D* and *ASIC1*. Interestingly, both encode proteins involved in sodium channels that are activated by fluctuations in acidity.

### 3.6 Functional themes underlying selection between *C. pyrrhus* and *C. tigris*

#### Brain

We found ten genes related to brain function, neurotransmitter release, and learning. Four genes (*ABCA5*, *HERC3*, *ASIC1*, and *PCDH8*) were primarily involved in formation and function of (*Pcdh8*) or specifically expressed in (*ABCA5*, *HERC3*, *ASIC1*) the hippocampus, which is involved in memory. *NTRK2* (*neurotrophic receptor tyrosine kinase 2*) and *CPLX2* (*complexin 2*) have roles in learning and spatial learning specifically (Musumeci et al., 2009; Glynn et al., 2010). Interestingly, *C. tigris* had a premature stop codon in the last exon of *NTRK2*. *ABCA5* is a neuronal cholesterol transporter implicated in memory processes (Fu et al., 2015; Zhang & Liu, 2015). We found 3 fixed nonsynonymous substitutions in *Abca5* (Table S5), and one of them was in an ABC-2 Family Transporter protein domain (Table S6). *PCDH8* is highly expressed in the dentate gyrus—a critical part of the temporal lobe of the hippocampus—and impacts dentate gyrus circuitry, maintenance, and topography (Kim et al., 2010). *PCDH8* regulates the density of dendrites, which are involved in receiving information from another neuron. This could impact the amount of information that is being traveled along neurons. Notably, *PCDH8* gene had 53 coding changes (4 fixed nonsynonymous) between *C. pyrrhus* and *C. tigris*. Together, these genes could play a role in learning and spatial cognition differences between *C. pyrrhus* and *C. tigris* despite both being saxicolous (i.e., rock-dwelling) species for much of the year.

#### Metabolism

We found ten genes related to energy metabolism, specifically to fatty acid oxidation, lipid and glucose metabolism, and thyroid and insulin signaling. Some genes have endocrine functions and regulation of overall metabolism (*DUOX2*, *E4Ff1*, *NCOR1*). In particular, *DUOX2* is a candidate locus for metabolic adaptations in giant pandas (Rudolf et al., 2022); in our dataset, it has 5 fixed nonsynonymous mutations and no polymorphic nonsynonymous mutations, indicating strong differential purifying selection between the species or recent, hard selective sweeps (Table S5). All 5 fixed nonsynonymous substitutions in *DUOX2* located in a Heme-dependent peroxidase protein domain (Table S6), implying functional effects. *NCOR1* is a gene that regulates circadian rhythms for lipid metabolism and fatty acid oxidation (Alenghat et al., 2008). *NCOR1* had a relatively high RMSD score for the protein prediction between *C.* pyrrhus and *C. tigris* (Table S7). *DMXL2* had an astounding 84 coding changes between *C. pyrrhus* and *C. tigris*. Manual validation confirmed *DMXL2* had a complete open reading frame (ORF) and was not proximal to a gene copy, so we think the amount of coding changes is not reflective of pseudogenization or issues with orthology identification. Knockout experiments of the *DMXL2* gene show a reduction in olfactory cues/sensing and glucose metabolism (Gobé et al., 2019). We found 14 fixed nonsynonymous substitutions in *DMXL2* (Table S5), and two of them were in a Quinoprotein amine dehydrogenase protein domain (Table S6). These genes could play a role in modulating metabolic timing and cellular energetics between the deserts that have different rainfall timings.

#### Chromatin remodeling

Many (13) genes related to transcriptional repression, chromatin remodeling, and DNA damage repair. Two were primarily involved in DNA damage repair regulation (*FOXM1*, *METTL22*); *FOXM1* is a transcription factor involved in mitosis and acts as a cell cycle regulator in a circadian fashion in the epidermis (Mortimer et al., 2024). We found 11 fixed nonsynonymous substitutions in *FOXM1* (Table S5), and one of them was in Winged helix-like DNA-binding protein domain (Table S6). Additional genes have chromatin remodeling functions (*ZBTB48*, *CHD9*, *NCOR1*). *ZBTB48* regulates telomere length and is upregulated during oxidative stress (Jahn et al., 2017), although Benson et al., (2026a) did not find a strong association between oxidative stress and telomere length in eastern *Crotalus atrox*, which displayed telomere shortening across the active season (unpublished data). We found 7 fixed nonsynonymous substitutions in *ZBTB48* (Table S5), and three of them were in 3 separate protein domains: Broad complex, Potassium channel Kx1.1, and Classic Zinc Finger (Table S6). *NCOR1* is a HDAC3 remodeler gene that regulates circadian rhythms of lipid metabolism and fatty acid oxidation (Alenghat et al., 2008). It also epigenetically regulates osteogenesis and bone development. For *C. tigris*, there were two premature stop codons in *ZSCAN12*. *CHD9* had a remarkable 71 coding changes between *C. pyrrhus* and *C. tigris*. Manual validation showed *CHD9* had a complete ORF and was not proximal to a gene copy, so we also do not think this is impacted by pseudogenization or orthology assignment errors. We found 19 fixed nonsynonymous substitutions in *CHD9* (Table S5), and one of them was in Homeodomain-like protein domain (Table S6). These genes could play a role in circadian rhythm for DNA repair and metabolism, oxidative stress, and development.

#### Skin

Five genes were involved in skin pigmentation, epidermal homeostasis, and epidermal integrity, the latter of which are potentially related to water loss. Four were primarily involved in pigmentation and expression in melanocytes (*MYO5A*, *SLC24A5*, *KLC2*). *KLC2* is a part of a motor protein complex that migrates melanosomes to the cellular periphery (Ishida et al., 2015), and it was found to have high expression in the skin based on the Human Protein Atlas. Intriguingly, *KLC2* has the highest number of putative promoter SNPs (n = 34) of all the candidate loci, suggesting potentially strong regulatory evolution in this locus. This could have ramifications for species recognition, UV exposure, and camouflage. Interestingly, both *MYO5A* and MYO5A genes were differentially expressed in skin tissue between *C. pyrrhus* and *C. tigris* (unpublished data). We found 10 fixed nonsynonymous substitutions in *MYO5A* (Table S5), and two were in Myosin Large ATPase protein domain and one was in an IQ motif profile (Table S6). The other three genes (*E4F1*, *COL7A1*, *SPAG17*) have varying roles in modulating skin thickness and maintenance, either increasing thickness or affecting resilience. Nonsynonymous changes to *COL7A1* can result in skin fragility due to its role as a cell-adhesion (collagen) gene (Dang & Murrell, 2008). We found 17 fixed nonsynonymous substitutions in *COL7A1* (Table S5), and five of them were in Collagen triple helix repeat protein domain (Table S6), which are thought to cause epidermis bullosa (Dang & Murrell, 2008). *COL7A1* had a relatively high RMSD for the protein predictions between *C. pyrrhus* and *C. tigris* (Table S7). *E4F1* and *SPAG17* have been documented in preventing epidermal thickening, epidermal hyperplasia and skin fibrosis, respectively (Lacroix et al., 2010; Sapao, et al., 2023). These genes could contribute to skin pigmentation, thermoregulation, and epidermal skin integrity.

#### Vision

There were seven genes related to eye lens development, photosensitivity, and retinal development and structure. *CRYBA2* gene is a canonical vertebrate lens development gene (Day & Beck, 2011) and contained 15 variants. *CRYBA2* had a relatively high RMSD for the protein predictions between *C. pyrrhus* and *C. tigris* (Table S7). Two genes are implicated in light sensitivity and photoreception/visual processing (*ERCC8*, *CHM*) and along with *HERC3*, *SERPING1*, *CHM*, *IFT81*, *KLC2* are involved in retinal integrity. We found 6 fixed nonsynonymous substitutions in *ERCC8* (Table S5), and three of them were in WD repeats protein domain (Table S6). Interestingly, in exon 10 of 13, *C. tigris* had a premature stop codon in *ERCC8*. We found 13 fixed nonsynonymous substitutions in *CHM* (Table S5), and eight of them were in FAD/NAD(P)-binding domains and three of them were in Guanine Nucleotide Dissociation Inhibitor protein domains (Table S6). Mutations in these five genes can result in retinal dystrophy and degeneration.

#### Kidney and hydration

Lastly, three genes related to hydration and water loss and/or were involved in renal cell maintenance, blood pressure, and thirst response. *DACT2* is involved in ureteric bud morphogenesis and is expressed in renal collection cells, which collect urine before exiting via the ureter (Lee et al., 2010). Post-developmental expression of *DACT2* is involved in protecting renal cells from an apoptotic response to nephrotoxicity (Kim et al., 2023). We found 6 fixed nonsynonymous substitutions in *DACT2* (Table S5), and four of them were in DAPPER protein domains (Table S6). *DACT2* had the second largest RMSD differences between *C. pyrrhus* and *C. tigris* (Table S7), suggesting divergence in their protein structure and function. Indeed, CHIMERAX predicted discordant protein structures for *DACT2* between *C. pyrrhus* and *C. tigris* (Fig S10). There were two promoters with fixed alleles that were involved in ureteric bud formation (Fig 3; *KIF26b*, *SIX4*). Reptilian kidneys concentrate urine into uric acid post-renally, but their kidneys can adjust glomerular filtration rate, possibly related to osmotic sensitivity. *SCNN1D* is associated with regulating fluid:solute balances and blood pressure (Blobner et al., 2022), but currently, there is little to no research about snake blood pressure and hydration states. We found seven fixed nonsynonymous substitutions in *SCNN1D* (Table S5), and one of them was in an Acid-sensing ion channel protein domain (Table S6). Interestingly, *TMEM63B* is an osmosensitive cation channel that is activated by hypertonic stress and elicits a thirst response (Yang et al., 2024). Archer et al., (2024) found that *TMEM63B* was co-expressed under circadian sleep treatments, but there was no causal link with circadian genes. Overall, these genes could contribute to renal cell maintenance, blood filtration/collection, and osmotic sensitivity.

### 3.7 Substitutions in protein domains

Using InterProScan, we found 95 fixed nonsynonymous substitutions in protein domains across 23 genes (Table S6). These genes spanned several thematic categories; transcription/chromatin remodeling and metabolism had the most genes with fixed nonsynonymous substitutions in protein domains. Interestingly, *HERC3*, *CHM*, and *ABCA8A* had the largest number of substitutions: 20, 11, and 10, respectively. CHIMERAX quantified RMSD differences between *C. pyrrhus* and *C. tigris* predicted proteins, and the pruned (residues in conserved regions) RMSD ranged from 0.346 – 1.25 (Table S7). *DACT2* had the largest RMSD value (suggesting evolution in functional protein regions), and it is a putative renal system gene. These results reveal not just genes under selection, but those changes are in functional domains of the protein that might confer an adaptive phenotype between *C. pyrrhus* and *C. tigris*.

## 4. DISCUSSION

Overall, we analyzed 109 whole genome sequence samples within a phylogenetically nested design to understand adaptive controls on drought tolerance across an aridity gradient. We observed the expected trend where adaptive DNA variants increased with phylogenetic distance, where there was only one differentiated gene in our panmictic populations and a whole host of adapted genes underlying diverse phenotypic themes in our species level comparison. While we might *a priori* expect drought tolerance to rely directly and primarily on water retention, we found adaptation in circadian and learning processes, as well as kidney function, cell cycle, and vision—suggesting adaptation to drought may be complex and multi-trait in nature. Our results show that more differentiated lineages have evolved aridity tolerance through coding and regulatory changes, while less diverged species do not have these differences to rely on, and instead perhaps rely on behavioral or epigenetic mechanisms to achieve the same tolerance.

### 4.1 Neutral statistics and effective population size

Small effective population (Ne) sizes can increase the impact of genetic drift and reduce the efficacy of natural selection. *Crotalus atrox*, *C. pyrrhus*, and *C. tigris* had similar Ne patterns from both reconstruction methods: Ne is low but has been stable over several thousand generations. These patterns were shown by Farleigh et al., (2026) for *C. tigris* and *C. pyrrhus*. In contrast, *C. cerastes* demographic reconstructions show a recent population contraction, which is expected to result in a decrease in rare alleles and increase in intermediate-frequency alleles. Importantly, nucleotide diversity of *C. tigris* and *C. pyrrhus* was lower than the other comparisons (Table 3), which excludes standing variation as an explanation for the differences in selection results. Based on this, it is not likely that the lack of promoter or coding sequence adaptations in *C. atrox* is primarily due to demographic factors.

**Table 1.** VCFTools filters and quality thresholds used based on quality histograms. Minor allele frequency (MAF) was consistent (0.05). Missingness had a lower threshold for *Crotalus cerastes, C. pyrrhus*, and *C. tigris*. Genotype quality was consistent across lineage pairs. Minimum depth and maximum depth for each genotype varied, and this could be a function of the varying divergence times and the reference genome used.

| **VCFTools filters** | ***C. atrox*** | ***C. cerastes*** | ***C. pyrrhus* / *C. tigris*** |
|---|---|---|---|
| MAF | 0.05 | 0.05 | 0.05 |
| Missingness | 0.9 | 0.85 | 0.85 |
| Quality | 30 | 30 | 30 |
| Minimum depth | 3 | 3 | 2 |
| Maximum depth | 15 | 12 | 20 |

**Table 2.** Top 1% FST windows by genome feature for each lineage pair.

| **Lineage pair** | **Intergenic** | **Intron** | **Exon** | **Promoter** | **Total** |
|---|---|---|---|---|---|
| *C. atrox* | 209 (73%) | 69 (25%) | 0 | 5 (2%) | 279 |
| *C. cerastes* | 1026 (80%) | 229 (18%) | 12 (1%) | 7 (1%) | 1274 |
| *C. pyrrhus* / *C. tigris* | 3656 (74%) | 1152 (23%) | 74 (2%) | 71 (1%) | 4953 |

**Table 3.** Mean Tajima’s D and nucleotide diversity for each population.

| **Species – Population** | **Tajima’s D mean** | **Nucleotide diversity (π) mean** |
|---|---|---|
| *C. atrox* – East | 1.25 | 1.08e-05 |
| *C. atrox* – West | 0.94 | 1.12e-05 |
| *C. cerastes* – East | 2.25 | 3.75e-05 |
| *C. cerastes* – West | 1.50 | 3.53e-05 |
| *C. tigris* – East | -0.13 | 8.38e-06 |
| *C. pyrrhus* – West | -0.51 | 9.98e-06 |

### 4.2 Adaptation

*Crotalus atrox* and *C. cerastes* had low to negligible genetic differentiation between the two lineage pairs (FST = 0.03 and 0.06, respectively). For our species-level divergence pair, *C. pyrrhus* and *C. tigris* had an FST = 0.80. Selection scans detected 230 (dN/dS) and 57 (MK test) loci under positive selection between the two species (and zero for the other comparisons). Below we focus on adaptive differences between *C. pyrrhus* and *C. tigris*.

#### 4.2.1. Divergence in learning and memory processes

We found genes under selection involved in memory/learning and can be expressed in the hippocampus and amygdala (Table 4), suggesting selection on loci associated with processing spatial information and cognition. For example, mutant and knockout studies of *NTRK2* and *CPLX2* have shown a reduction in spatial learning (Musumeci et al., 2009; Glynn et al., 2010). *ASIC1* knockouts have reduced long-term strengthening of synapses from recurring activity and behavior (Wemmie et al., 2002). *HERC3* is highly expressed in the hippocampus (Davies et al., 2004), but its role beyond protein degradation is unknown. There were 16 top differentiated FST loci in putative promoters involved in hippocampus and neurodevelopment. Thus, there could be differences in the expression or regulation of these genes. The hippocampus (or medial cortex homologue in reptiles) and amygdala are structures in the brain that are involved in spatial memory and learning; while hippocampus structure varies among amniotes, the function is conserved (Striedter et al., 2016). Consistent with other squamate reptiles (Szabo et al., 2021), *Crotalus* species are capable of using spatial information (*C. atrox*: Landreth, 1973; *C. o. oreganus*: Holding et al., 2012; *C. tigris*: Beck, 1995; Jones et al., 2026). In particular, Holding et al. (2012) observed that translocated rattlesnakes could travel back to the near-exact spot from where they were collected in about a day. These individuals had a larger medial cortex relative to the snakes that were not translocated, consistent with navigation demands on the hippocampus (Maguire et al., 2000) and that the trait is plastic and responsive to individual experience. The Sonoran Desert varies spatiotemporally in resource availability, and selection may be acting on loci underlying hippocampal development and functions. This could contribute to differences in navigation and spatial habitat use for locating ambush sites, water resources, and thermal refugia between *C. pyrrhus* and *C. tigris*. Habitat use varies seasonally between the two species, and navigation to seasonal habitat is not aimless and likely relies on spatial memory and use patterns (Brown & Parker, 1976; Beck, 1995; Grimsley-Pardon et al., 2024).

**Table 4.**
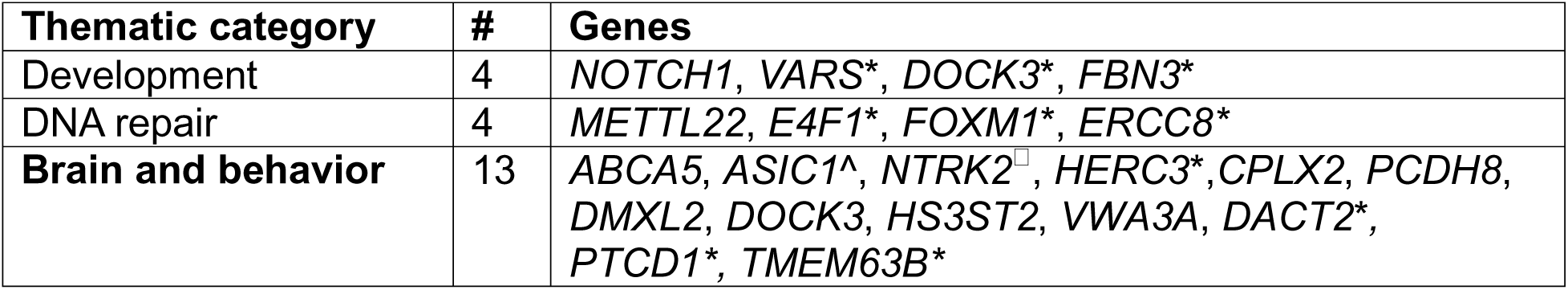
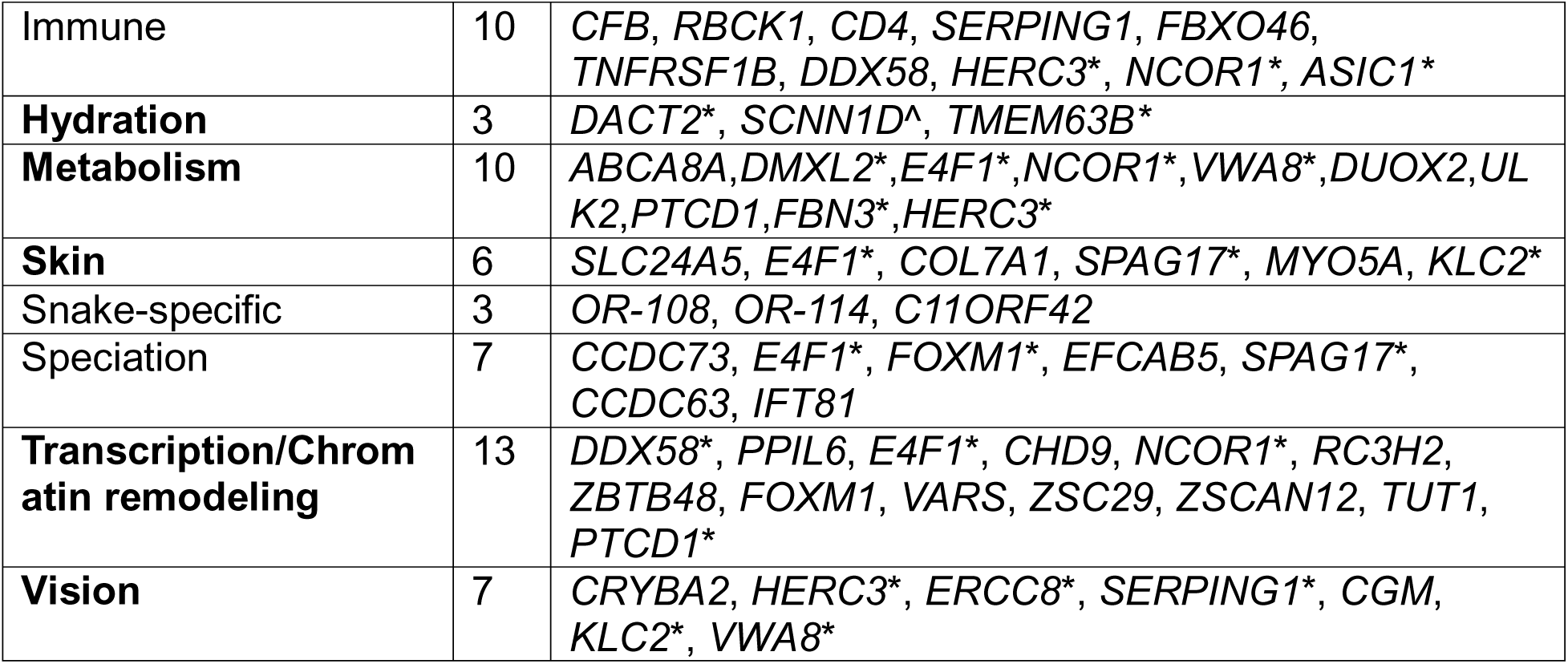
MK genes that are candidate loci under selection organized by thematic categories based on GeneCards annotations and empirical literature. Categories that are bolded are discussed, and genes that have an asterisk (*) overlap with other categories. Genes denoted with a (^) are shared between dN/dS and the MK test. Genes denoted with a () are shared between the MK test and top differentiated FST in promoters upstream of the gene.

| **Thematic category** | **#** | **Genes** |
|---|---|---|
| Development | 4 | *NOTCH1*, *VARS*\*, *DOCK3*\*, *FBN3*\* |
| DNA repair | 4 | *METTL22*, *E4F1*\*, *FOXM1*\*, *ERCC8*\* |
| **Brain and behavior** | 13 | *ABCA5*, *ASIC1*^, *NTRK2*<sup>□</sup>, *HERC3*\*,*CPLX2*, *PCDH8*, *DMXL2*, *DOCK3*, *HS3ST2*, *VWA3A*, *DACT2\*, PTCD1\*, TMEM63B\** |
| Immune | 10 | *CFB*, *RBCK1*, *CD4*, *SERPING1*, *FBXO46*, *TNFRSF1B*, *DDX58*, *HERC3*\*, *NCOR1\*, ASIC1\** |
| **Hydration** | 3 | *DACT2*\*, *SCNN1D*^, *TMEM63B\** |
| **Metabolism** | 10 | *ABCA8A*,*DMXL2*\*,*E4F1*\*,*NCOR1*\*,*VWA8*\*,*DUOX2*,*ULK2*,*PTCD1*,*FBN3*\*,*HERC3*\* |
| **Skin** | 6 | *SLC24A5*, *E4F1*\*, *COL7A1*, *SPAG17*\*, *MYO5A*, *KLC2*\* |
| Snake-specific | 3 | *OR-108*, *OR-114*, *C11ORF42* |
| Speciation | 7 | *CCDC73*, *E4F1*\*, *FOXM1*\*, *EFCAB5*, *SPAG17*\*, *CCDC63*, *IFT81* |
| **Transcription/Chromatin remodeling** | 13 | *DDX58*\*, *PPIL6*, *E4F1*\*, *CHD9*, *NCOR1*\*, *RC3H2*, *ZBTB48*, *FOXM1*, *VARS*, *ZSC29*, *ZSCAN12*, *TUT1*, *PTCD1*\* |
| **Vision** | 7 | *CRYBA2*, *HERC3*\*, *ERCC8*\*, *SERPING1*\*, *CGM*, *KLC2*\*, *VWA8*\* |

A potentially strong selection pressure is the monsoon-driven timing of resource availability between these two species. Lansink et al., (2012) demonstrated that rats’ hippocampal and ventral striatum neuronal activity increased when an outcome-predicting cue (e.g., light cue indicating a food resource) was presented, and over conditioning trials there was propensity to spatially orient and reliably navigate to the location of the time-structured reward after perceiving a cue. Thus, a sensory cue for an upcoming resource event could excite the hippocampus and downstream pathways (Verschure et al., 2014)—that *C. tigris* inhabits seasonal monsoon habitat while *C. pyrrhus* does not implies differential pressure on resource cues. *Crotalus* species are thought to be able to detect decreases in barometric pressure before a storm. This likely cues emergence so snakes can drink even when the rain is of short duration, which is often the case for desert summer rains (Repp & Schuett, 2008; McIntyre et al., 2025). For example, *C. horridus* activity and movement increased before a storm arrived (King & Meik, 2023). Increased activity corresponding to rain events could also act as a social cue and species-interactions and mating. Even in marine environments, Liu et al., (2010) found that sea snakes (*Laticauda* spp.) responded to low barometric pressure from an incoming cyclone and declined in abundance ahead of the storm. More studies are necessary to establish a causal link among brain activity, movement, sensory perception, and barometric pressure in snakes, but results suggest evolution in genes potentially conferring differential learning, activity, and hydration between these species. Collectively, results suggest that selection on cognition-associated loci could facilitate movement and habitat use for spatiotemporally cued resource availability.

#### 4.2.2 Divergence in metabolic and energetic loci

Genes were under selection between *C. pyrrhus* and *C. tigris* related to fatty acid oxidation, lipid and glucose metabolism, and hormone (e.g., thyroid and insulin) signaling, suggesting selection on loci associated with regulating metabolic physiology (Table 4). Snakes are known to binge-feed, fast, and suppress their metabolic rates for long periods of time (Beck, 1995). Snakes occupying the western Sonoran Desert have a spring pulse of prey availability and the east has a bimodal pulse of prey availability (Fig 1B), which is tied to the bimodality of rainfall pulses (Chesson et al., 2004).

In animals, lipids are sequestered as energy stores in preparation for food shortages during drought conditions (Olsen et al., 2021). An interesting candidate locus in our dataset is *NCOR1*, a circadian regulator of fatty acid oxidation and adipogenesis (Alenghat et al., 2008). While *NCOR1* works as a circadian regulator of metabolism, metabolic physiology could also broadly operate at a circannual (seasonal) scale based on shared regulatory pathways between circadian and circannual processes. *Crotalus* species brumate during the winter and emerge in the spring with increases in environmental temperatures and plant productivity; this is likely a storage-biased phase where *Crotalus* individuals often consume at least one large meal. It can be inferred that both populations enter a fasting-biased phase as seasonal temperatures rise and precipitation lessens, but eastern *C. atrox* individuals did not have a significant difference in activity throughout the year (Benson et al., 2025). Eastern populations then experience a second storage-biased phase after the onset of the monsoon rains. Therefore, genes underlying metabolic physiology and regulation of metabolic states should confer adaptive benefits when duration between resource availability differs.

#### 4.2.3 Divergence in skin loci

Multiple genes related to the epidermis were under positive selection, including those involved in pigmentation, homeostasis, and integrity (Table 4). The integument is the organ most sensitive to the environment due to direct physical and UV exposure, which varies across the Sonoran Desert. Some genes were involved in pigmentation and expressed in melanocytes. *Crotalus pyrrhus* has lighter coloration than *C. tigris*, and skin pigment determines how much light is reflected or absorbed. *KLC2* – a candidate locus under selection – had the highest number of promoter mutations (32). This gene moves melanosomes to the cellular periphery, likely to alter skin pigmentation (Ishida et al., 2015), and some snakes can seasonally adjust skin coloration to avoid UV damage (Goldenberg et al., 2024). Aside from amino acid differences between populations, there might be regulatory differences in *KLC2* expression and thus melanosome migration between the two species, further suggesting a regulatory and seasonal mechanism for altering skin pigmentation. In addition, *C. pyrrhus* has a diversity of color polymorphisms within its distribution, and this pigmentation diversity is not seen in *C. tigris*. There were genes under selection involved in the dermal-epidermal junction (DEJ), which is the tethering of the epidermis to the dermis with fibrous proteins (e.g., collagen). Varying aridity between populations could act as a selective pressure to maintain skin homeostasis via the DEJ and cell adhesion.

#### 4.2.4 Divergence in hydration loci

Genes were under selection related to hydration state and water reabsorption (Table 4), including kidney collection cells and a thirst response gene. There were 5 top differentiated FST loci in putative gene promoters involved in hydration maintenance; thus, there could be differences in the nature of expression of these genes. Maintaining a sufficient hydric state is one of the most salient adaptations needed to survive in xeric environments. Davis & DeNardo (2009) found that Gila monsters, *Heloderma suspectum*, supplemented with water will increase activity during times of high temperature and typical inactivity; thus, hydration state is an important predictor for activity, rather than just environmental temperatures. *Crotalus* species are known for reaching high osmolality values (solute:water ratio) and still eliciting physiological responses, such as enhanced innate immunity (Brusch & DeNardo, 2017). Indeed, Benson et al., (2025) found that osmolality (a proxy for hydration state) during the hot, dry summer was lower in the western Sonoran Desert specialist *C. pyrrhus* compared to sympatric and eastern Sonoran Desert populations of *C. atrox*.

Changes in kidney glomeruli filtration rate and tubule reabsorption likely contribute to hydration state differences. We had three loci that potentially underly ureteric bud formation and morphogenesis: *DACT2* (MK gene), *SIX4* (FST promoter loci), and *KIF26B* (FST promoter loci). Unlike mammals, reptiles can undergo post-embryonic nephrogenesis, and *SIX2* is thought to be a transcription factor implicated in juvenile and adult nephrogenesis in reptiles (Camarata et al., 2016). In addition, kidney size and glomerular filtration rates varied seasonally in a desert-adapted lizard (*Eremias multiocellata*), whereby kidney size and functionality was negatively proportional to prolonged drought (Zhong & Wang, 2022). Notably, *TMEM63B* is an osmosensitive cation channel that elicits a thirst response when hyperosmolality is detected in neurons of the subfornical organ of the brain (Yang et al., 2024). Therefore, amino acid substitutions in this gene may alter osmotic sensitivities to dehydration and how that impacts thirst drive (Yang et al., 2024). However, none of the observed substitutions occurred in known functional protein domains. Collectively, maintaining a hydric state for activity and the neurological detection of dehydration to prompt behavior is directly relevant to the ecological differences between *C. pyrrhus* and *C. tigris*.

#### 4.2.5 Divergence in vision loci

Seven genes were under selection related to ocular development, retinal maintenance, and photosensitivity (Table 4). The retinal composition of photoreceptors in squamate species reflects their diel activities: nocturnal species have more rods and cones than diurnal species (see review by Katti et al., 2019; Hauzman et al., 2025); although, rattlesnakes can alternate between diurnal and nocturnal activity depending on daytime temperatures. Western and eastern Sonoran Desert *Crotalus* are active at similar times of the day across seasons, but eastern populations are proportionally more diurnally active during the monsoon season (Benson et al., 2025), likely because the resource (water) and food availability makes this worthwhile despite UV and thermal stress of daytime activity. Therefore, differences in light exposure due to activity should act as a selective pressure on retinal maintenance between these species. Although opsin genes are conserved in snakes, adaptation may be in spectral tuning and retinal pigmentation, influenced by diel ecology of a species (Simões et al., 2016; Hauzman et al., 2025). However, the genes we found under selection might have differences in retinal maintenance rather than spectral tuning to different diel activities and exposure to light. Further investigation is needed about whether retinal maintenance, spectral tuning, or both are contributing to diel behaviors. In addition, *CRYBA2* – a crystallin lens development gene – was also found to be under positive selection between two desert tortoise species that span the same UV and precipitation gradient across southwestern deserts (Baty et al., 2025), suggesting similar adaptations to varying light regimes or activity times in distantly related reptiles in this shared environment. Photoperiod and light are common zeitgebers, entraining other circadian rhythm genes related to metabolism, epidermal DNA repair, and behavior. Selection appears to repeatedly act on vision systems in desert reptiles.

#### 4.2.6 Divergence in transcription and chromatin remodeling loci

Genes were under selection related to transcriptional repression, chromatin remodeling, and DNA repair (Table 4). Based on top differentiated FST loci, there were 7 genes in putative promoters in highly differentiated regions that were involved in transcription and chromatin remodeling. Thus, there could be differences in the expression of these genes. The precipitation seasonality across the Sonoran Desert would necessitate transcriptional regulation of genes that control many processes, rather than acting on simply the folding structure of a gene with many effects, which would be more likely to affect function than expression timing (Mellor et al., 2025). Many of these loci under selection were zinc-finger proteins with broad transcriptional activities that can have cascading effects. Changes to regulatory regions could be particularly useful for desert-adapted animals that experience seasonal precipitation or species that need to respond dynamically to sudden resource availability (Alvira-Iraizoz et al., 2025; Mellor et al., 2025).

Some genes were involved in DNA repair associated with environmental conditions. For example, *FOXM1* in particular is entrained to respond in a circadian fashion to DNA damage repair responses in the epidermis, peaking in the nighttime (Mortimer et al., 2024). A similar circadian-DNA repair connection was also found in desert tortoises, specifically in promoter divergence in several genes (Mellor et al., 2025). While daytime activities differ between the east and west populations (Benson et al., 2025), rattlesnakes are seldom fully exposed to direct sunlight and UV radiation. However, there is positive selection acting on DNA repair in the skin, likely mitigating any direct or indirect UV exposure they experience. In another example, *ZBTB48* is involved in regulating telomere lengths and preventing attrition when exposed to oxidative stress (Jahn et al., 2017), but oxidative stress was not higher in the western populations (Benson & DeNardo, 2026). Collectively, it can be inferred that selection might act on cis- and trans-regulatory elements to modulate gene expression and chromatin remodeling between species that face different seasonal physiology.

### 4.3 Within species comparisons of *C. atrox* and sub-species comparison of *C. cerastes*

Unlike the multifaceted, strong signals of adaptive divergence between *C. pyrrhus* and *C. tigris*, there were few regulatory and genic outliers for *C. atrox* and *C. cerastes* comparisons. This was expected to a degree based on high gene flow and low lineage divergence, but it was surprising to find almost no loci between west and east groups. Despite this, they inhabit the same rainfall gradient and cope with the same seasonal resource differences and prolonged drought in the west and bimodal resource availability in the east as *C. pyrrhus* and *C. tigris.* These results nonetheless rule out genomic adaptations as a main mechanism of their drought tolerance in this setting. We hypothesize that they must rely on other mechanisms, likely epigenetic and/or non-genetically controlled behavioral modifications to accommodate between-population environmental challenges. Desert snakes must also fast when prey are scarce due to high temperature or low precipitation. Benson et al. (2025) showed that monsoon rains reduced constraint on activity for eastern *C. atrox*, and they had an increase in proportional weight gain relative to the western populations. *Crotalus atrox* expended less energy during winter and spring compared to summer and the onset of monsoon rains (Beck, 1995), and *C. cerastes* similarly modulates their metabolic rate with activity and seasons (Secor & Nagy, 1994). *Crotalus atrox* seasonally modulate their cutaneous water loss and osmolarity (Benson et al., 2025) and exhibit spectral tuning of their spectral peaks relative to other viperid snakes (Gower et al., 2019) that occupy different environments (e.g., temperate). Despite these behavioral and physiological differences, our results strongly suggest they are not mediated by changes in protein coding genes. The seasonal regulation of physiological processes within *C. atrox* and *C. cerastes* we speculate are epigenetically controlled. Further studies with multi-omic data are needed to test this hypothesis.

### 4.4 Conclusion

While adaptation to some environmental challenges can be accomplished with evolution in a single functional category, tolerance to prolonged xeric conditions appears to solicit evolution along multiple orthogonal functions provided there is a sufficient genetic separation among populations. We find evidence for a variety of adaptive themes including spatial information processing, retinal integrity, energy homeostasis, osmoregulation, thirst detection, and the dermal-epidermal junction. Since these functional categories are physiologically distinct, there is a putative suite of xeric-adapted phenotypes that are multifaceted yet complementary. We suggest the main selective force is timing of precipitation between these desert regions, which in turn determines resource and habitat availability, hydration state, thermal stress, and prey activity.

## ACKNOWLEDGMENTS

We would like to thank the University of Alabama at Birmingham High-Performance Computer Cluster for resources to conduct analyses. Funding was provided by NSF-IOS Grant #2107975. We appreciate feedback from Jade Mellor.

## DATA AVAILABILITY STATEMENT

Sequence data generated for this study are available under PRJNA1570217 (sample accessions SAMN65849522-630

## Literature cited

Abramson J, Adler J, Dunger J, Evans R, Green T, Pritzel A, Ronneberger O, Willmore L, Ballard AJ, Bambrick J, et al. 2024. Accurate structure prediction of biomolecular interactions with AlphaFold 3. Nature 630:493–500.

Alenghat T, Meyers K, Mullican SE, Leitner K, Adeniji-Adele A, Avila J, Bućan M, Ahima RS, Kaestner KH, Lazar MA. 2008. Nuclear receptor corepressor and histone deacetylase 3 govern circadian metabolic physiology. Nature 456:997–1000.

Alvira-Iraizoz F, Gillard BT, Pauža AG, Lin P, Paterson A, Burger PA, Ali MH, Amor N, Alagaili AN, Adem A, et al. 2025. Reconstruction of the transcriptional regulatory networks in the kidney of desert-adapted species. Commun Biol 8:1719.

Andolfatto P. 2008. Controlling Type-I Error of the McDonald–Kreitman Test in Genomewide Scans for Selection on Noncoding DNA. Genetics 180:1767–1771.

Archer SN, Möller-Levet C, Bonmatí-Carrión M-Á, Laing EE, Dijk D-J. 2024. Extensive dynamic changes in the human transcriptome and its circadian organization during prolonged bed rest. iScience 27:109331.

Ballinger MA, Mack KL, Durkin SM, Riddell EA, Nachman MW. 2023. Environmentally robust *cis* -regulatory changes underlie rapid climatic adaptation. Proc. Natl. Acad. Sci. U.S.A. 120:e2214614120.

Baty SM, Araya-Donoso R, Paulsen A, Williams A, DeNardo DF, Kusumi K, Dolby GA. 2025. Strong Signatures of Selection on Candidate Genes Underlying Core Speciation Mechanisms in Desert Tortoises. Molecular Ecology Resources 25:e14098.

Beck DD. 1995. Ecology and Energetics of Three Sympatric Rattlesnake Species in the Sonoran Desert. Journal of Herpetology 29:211.

Benson DM, DeNardo DF. 2026. Evidence of adaptation of oxidative stress dynamics among desert rattlesnake populations. J Comp Physiol B 196:757–768.

Benson DM, Miller CR, DeNardo DF. 2025. Precipitation patterns drive seasonal and spatial variation in behavior and physiology within an arid-adapted snake genus, *Crotalus*. Journal of Experimental Biology 228:jeb251051.

Bergeron LA, Besenbacher S, Zheng J, Li P, Bertelsen MF, Quintard B, Hoffman JI, Li Z, St. Leger J, Shao C, et al. 2023. Evolution of the germline mutation rate across vertebrates. Nature 615:285–291.

Bista I, Wood JMD, Desvignes T, McCarthy SA, Matschiner M, Ning Z, Tracey A, Torrance J, Sims Y, Chow W, et al. 2023. Genomics of cold adaptations in the Antarctic notothenioid fish radiation. Nat Commun 14:3412.

Blobner BM, Kirabo A, Kashlan OB, Sheng S, Arnett DK, Becker LC, Boerwinkle E, Carlson JC, Gao Y, Gibbs RA, et al. 2022. Rare Variants in Genes Encoding Subunits of the Epithelial Na^+^ Channel Are Associated With Blood Pressure and Kidney Function. Hypertension 79:2573–2582.

Blum M, Andreeva A, Florentino LC, Chuguransky SR, Grego T, Hobbs E, Pinto BL, Orr A, Paysan-Lafosse T, Ponamareva I, et al. 2025. InterPro: the protein sequence classification resource in 2025. Nucleic Acids Research 53:D444–D456.

Bomblies K, Peichel CL. 2022. Genetics of adaptation. Proc. Natl. Acad. Sci. U.S.A. 119:e2122152119.

Brown WS, Parker WS, Elder JA. 1976. Thermal and Spatial Relationships of Two Species of Colubrid Snakes during Hibernation. Herpetologica 30:32–38

Brusch GA, DeNardo DF. 2017. When less means more: dehydration improves innate immunity in rattlesnakes. Journal of Experimental Biology:jeb.155028.

Brusch GA, Lourdais O, Kaminsky B, DeNardo DF. 2018. Muscles provide an internal water reserve for reproduction. Proc. R. Soc. B. 285:20180752.

Camarata T, Howard A, Elsey RM, Raza S, O’Connor A, Beatty B, Conrad J, Solounias N, Chow P, Mukta S, et al. 2016. Postembryonic Nephrogenesis and Persistence of Six2-Expressing Nephron Progenitor Cells in the Reptilian Kidney. Hohenstein P, editor. PLoS ONE 11:e0153422.

Castoe TA, Spencer CL, Parkinson CL. 2007. Phylogeographic structure and historical demography of the western diamondback rattlesnake (Crotalus atrox): A perspective on North American desert biogeography. Molecular Phylogenetics and Evolution 42:193–212.

Cayan DR, Tyree M, Kunkel KE, Castro C, Gershunov A, Barsugli J, Ray AJ, Overpeck J, Anderson M, Russell J, et al. 2013. Future Climate: Projected Average. In: Garfin G, Jardine A, Merideth R, Black M, LeRoy S, editors. Assessment of Climate Change in the Southwest United States. Washington, DC: Island Press/Center for Resource Economics. p. 101–125. Available from: http://link.springer.com/10.5822/978-1-61091-484-0_6

Chesson P, Gebauer RLE, Schwinning S, Huntly N, Wiegand K, Ernest MSK, Sher A, Novoplansky A, Weltzin JF. 2004. Resource pulses, species interactions, and diversity maintenance in arid and semi-arid environments. Oecologia 141:236– 253.

Cicconardi F, Krapf P, D’Annessa I, Gamisch A, Wagner HC, Nguyen AD, Economo EP, Mikheyev AS, Guénard B, Grabherr R, et al. 2020. Genomic Signature of Shifts in Selection in a Subalpine Ant and Its Physiological Adaptations. Su B, editor. Molecular Biology and Evolution 37:2211–2227.

Danecek P, Bonfield JK, Liddle J, Marshall J, Ohan V, Pollard MO, Whitwham A, Keane T, McCarthy SA, Davies RM, et al. 2021. Twelve years of SAMtools and BCFtools. GigaScience 10:giab008.

Dang N, Murrell DF. 2008. Mutation analysis and characterization of *COL7A1* mutations in dystrophic epidermolysis bullosa. Experimental Dermatology 17:553–568.

Davies W, Smith RJ, Kelsey G, Wilkinson LS. 2004. Expression patterns of the novel imprinted genes Nap1l5 and Peg13 and their non-imprinted host genes in the adult mouse brain. Gene Expression Patterns 4:741–747.

Davis JR, DeNardo DF. 2007. The urinary bladder as a physiological reservoir that moderates dehydration in a large desert lizard, the Gila monster *Heloderma suspectum*. Journal of Experimental Biology 210:1472–1480.

Davis JR, DeNardo DF. 2009. Water Supplementation Affects the Behavioral and Physiological Ecology of Gila Monsters (*Heloderma suspectum*) in the Sonoran Desert. Physiological and Biochemical Zoology 82:739–748.

Day RC, Beck CW. 2011. Transdifferentiation from cornea to lens in Xenopus laevis depends on BMP signalling and involves upregulation of Wnt signalling. BMC Dev Biol 11:54.

Dussex N, Bieker VC, Sun X, Le Moullec M, Ersmark E, Røed KH, Speakman JR, Loe LE, Dalén L, Hansen BB, Marin DM. 2025. The Genomic Basis of the Svalbard Reindeer’s Adaptation to an Extreme Arctic Environment. Genome Biology and Evolution. 17: evaf160

Farleigh K, Highland DK, Alderman MG, Francioli Y, Hirst SR, Faber EM, Perry BW, Holding ML, Castañeda-Gaytán G, Borja M, et al. 2026. Evolution of genome-wide barriers to gene flow during complex speciation in rattlesnakes. Proc. Natl. Acad. Sci. U.S.A. 123:e2609058123.

Flynn JM, Hubley R, Goubert C, Rosen J, Clark AG, Feschotte C, Smit AF. 2020. RepeatModeler2 for automated genomic discovery of transposable element families. Proc. Natl. Acad. Sci. U.S.A. 117:9451–9457.

Geva-Sagiv M, Las L, Yovel Y, Ulanovsky N. 2015. Spatial cognition in bats and rats: from sensory acquisition to multiscale maps and navigation. Nat Rev Neurosci 16:94–108.

Glynn D, Gibson HE, Harte MK, Reim K, Jones S, Reynolds GP, Morton AJ. 2010. Clorgyline-mediated reversal of neurological deficits in a Complexin 2 knockout mouse. Human Molecular Genetics 19:3402–3412.

Gobé C, Elzaiat M, Meunier N, André M, Sellem E, Congar P, Jouneau L, Allais-Bonnet A, Naciri I, Passet B, et al. 2019. Dual role of DMXL2 in olfactory information transmission and the first wave of spermatogenesis.O’Bryan MK, editor. PLoS Genet 15:e1007909.

Gower DJ, Sampaio FL, Peichl L, Wagner H-J, Loew ER, Mclamb W, Douglas RH, Orlov N, Grace MS, Hart NS, et al. 2019. Evolution of the eyes of vipers with and without infrared-sensing pit organs. Biological Journal of the Linnean Society 126:796–823.

Grimsley-Padron AA. Habitat Use, Spatial Ecology, and Management of Southwestern Speckled Rattlesnakes (Crotalus pyrrhus) in the Tinajas Altas Mountains of Yuma County, Arizona, USA. Herpetological Conservation and Biology 19:507–519.

Hirst SR, Rautsaw RM, VanHorn CM, Beer MA, McDonald PJ, Rosales García RA, Rodriguez Lopez B, Rubio Rincón A, Franz Chávez H, Vásquez-Cruz V, et al. 2024. Where the “*ruber*” Meets the Road: Using the Genome of the Red Diamond Rattlesnake to Unravel the Evolutionary Processes Driving Venom Evolution. Lohmueller K, editor. Genome Biology and Evolution 16:evae198.

Hogan MP, Holding ML, Nystrom GS, Lawrence KC, Broussard EM, Ellsworth SA, Mason AJ, Margres MJ, Gibbs HL, Parkinson CL, et al. 2025. Life history and chromosome organization determine chemoreceptor gene expression in rattlesnakes. Journal of Heredity 116:617–631.

Holding ML, Frazier JA, Taylor EN, Strand CR. 2012. Experimentally Altered Navigational Demands Induce Changes in the Cortical Forebrain of Free-Ranging Northern Pacific Rattlesnakes *(Crotalus o. oreganus)*. Brain Behav Evol 79:144–154.

Ishida M, Ohbayashi N, Fukuda M. 2015. Rab1A regulates anterograde melanosome transport by recruiting kinesin-1 to melanosomes through interaction with SKIP. Sci Rep 5:8238.

Jones MD, Smith SN, Averill-Murray RC, Goode M. 2026. Living on the edge: How do tiger rattlesnakes (*Crotalus tigris*) navigate a residential golf course development? Conservat Sci and Prac 8:e70313.

Katti C, Stacey-Solis M, Coronel-Rojas NA, Davies WIL. 2019. The Diversity and Adaptive Evolution of Visual Photopigments in Reptiles. Front. Ecol. Evol. 7:352.

Kim C, Kwak W, Won D-H, Kim J, Hwang D-B, Kim N, Kang M, Jeon Y, Park YI, Park JW, et al. 2023. Loss of Dact2 alleviates cisplatin-induced nephrotoxicity through regulation of the Igfl-MAPK pathway axis. Cell Biol Toxicol 39:3197–3217.

Kim SY, Mo JW, Han S, Choi SY, Han SB, Moon BH, Rhyu IJ, Sun W, Kim H. 2010. The expression of non-clustered protocadherins in adult rat hippocampal formation and the connecting brain regions. Neuroscience 170:189–199.

King C, Meik JM. 2023. Factors Influencing Activity and Detection of Species in a Cross Timbers Snake Assemblage. Diversity 15:952.

Lacroix M, Caramel J, Goguet-Rubio P, Linares LK, Estrach S, Hatchi E, Rodier G, Lledo G, De Bettignies C, Thépot A, et al. 2010. Transcription factor E4F1 is essential for epidermal stem cell maintenance and skin homeostasis. Proc. Natl. Acad. Sci. U.S.A. 107:21076–21081.

Lee W-C, Hough MT, Liu W, Ekiert R, Lindström NO, Hohenstein P, Davies JA. 2010. Dact2 is expressed in the developing ureteric bud/collecting duct system of the kidney and controls morphogenetic behavior of collecting duct cells. American Journal of Physiology-Renal Physiology 299:F740–F751.

Liu X, Fu Y-X. 2020. Stairway Plot 2: demographic history inference with folded SNP frequency spectra. Genome Biol 21:280.

Liu Y-L, Lillywhite HB, Tu M-C. 2010. Sea snakes anticipate tropical cyclone. Mar Biol 157:2369–2373.

Margres MJ, Rautsaw RM, Strickland JL, Mason AJ, Schramer TD, Hofmann EP, Stiers E, Ellsworth SA, Nystrom GS, Hogan MP, et al. 2021. The Tiger Rattlesnake genome reveals a complex genotype underlying a simple venom phenotype. Proc. Natl. Acad. Sci. U.S.A. 118:e2014634118.

McCue MD. 2007. Snakes survive starvation by employing supply- and demand-side economic strategies. Zoology 110:318–327.

McIntyre MG, Van Mierlo M, Parker MR, Goetz SM, Taylor EN, Boback SM. 2025. Rain-harvesting behavior in free-ranging prairie rattlesnakes (*Crotalus viridis*). Huang Z-S, editor. Current Zoology 71:1–13.

Medica PA, Bury RB, Luckenbach RA. 2026. Drinking and Construction of Water Catchments by the Desert Tortoise, Gopherus agassizii, in the Mojave Desert. Herpetologica 36:301–304.

Mellor NJ, Webster TH, Byrne H, Williams AS, Edwards T, DeNardo DF, Wilson MA, Kusumi K, Dolby GA. 2025. Divergence in Regulatory Regions and Gene Duplications May Underlie Chronobiological Adaptation in Desert Tortoises. Molecular Ecology 34:e17600.

Meng EC, Goddard TD, Pettersen EF, Couch GS, Pearson ZJ, Morris JH, Ferrin TE. 2023. UCSF ChimeraX : Tools for structure building and analysis. Protein Science 32:e4792.

Miller OL, Putman AL, Alder J, Miller M, Jones DK, Wise DR. 2021. Changing climate drives future streamflow declines and challenges in meeting water demand across the southwestern United States. Journal of Hydrology X 11:100074.

Mortimer T, Zinna VM, Atalay M, Laudanna C, Deryagin O, Posas G, Smith JG, García-Lara E, Vaca-Dempere M, Monteiro De Assis LV, et al. 2024. The epidermal circadian clock integrates and subverts brain signals to guarantee skin homeostasis. Cell Stem Cell 31:834–849.e4.

Murphy MS, DeNardo DF. 2019. Rattlesnakes Must Drink: Meal Consumption Does Not Improve Hydration State. Physiological and Biochemical Zoology 92:381–385.

Musumeci G, Sciarretta C, Rodríguez-Moreno A, Al Banchaabouchi M, Negrete-Díaz V, Costanzi M, Berno V, Egorov AV, Von Bohlen Und Halbach O, Cestari V, et al. 2009. TrkB Modulates Fear Learning and Amygdalar Synaptic Plasticity by Specific Docking Sites. J. Neurosci. 29:10131–10143.

Myers EA. 2021. Genome-wide data reveal extensive gene flow during the diversification of the western rattlesnakes (Viperidae: Crotalinae: Crotalus). Molecular Phylogenetics and Evolution 165:107313.

Myers EA, Hickerson MJ, Burbrink FT. 2017. Asynchronous diversification of snakes in the North American warm deserts. Journal of Biogeography 44:461–474.

Myers EA, Rautsaw RM, Borja M, Jones J, Grünwald CI, Holding ML, Grazziotin FG, Parkinson CL. 2024. Phylogenomic Discordance is Driven by Wide-Spread Introgression and Incomplete Lineage Sorting During Rapid Species Diversification Within Rattlesnakes (Viperidae: *Crotalus* and *Sistrurus*). Ruane S, editor. Systematic Biology 73:722–741.

Myers EA, Xue AT, Gehara M, Cox CL, Davis Rabosky AR, Lemos-Espinal J, Martínez-Gómez JE, Burbrink FT. 2019. Environmental heterogeneity and not vicariant biogeographic barriers generate community-wide population structure in desert-adapted snakes. Molecular Ecology 28:4535–4548.

Nowak MD, Birkeland S, Mandáková T, Roy Choudhury R, Guo X, Gustafsson ALS, Gizaw A, Schrøder-Nielsen A, Fracassetti M, Brysting AK, et al. 2021. The genome of *Draba nivalis* shows signatures of adaptation to the extreme environmental stresses of the Arctic. Molecular Ecology Resources 21:661–676.

Olsen L, Thum E, Rohner N. 2021. Lipid metabolism in adaptation to extreme nutritional challenges. Developmental Cell 56:1417–1429.

Pavlidis P, Jensen JD, Stephan W, Stamatakis A. 2012. A Critical Assessment of Storytelling: Gene Ontology Categories and the Importance of Validating Genomic Scans. Molecular Biology and Evolution 29:3237–3248.

Paysan-Lafosse T, Andreeva A, Blum M, Chuguransky SR, Grego T, Pinto BL, Salazar GA, Bileschi ML, Llinares-López F, Meng-Papaxanthos L, et al. 2025. The Pfam protein families database: embracing AI/ML. Nucleic Acids Research 53:D523– D534.

Pedersen BS, Quinlan AR. 2018. Mosdepth: quick coverage calculation for genomes and exomes. Hancock J, editor. Bioinformatics 34:867–868.

Peng X, Cheng J, Li H, Feijó A, Xia L, Ge D, Wen Z, Yang Q. 2023. Whole-genome sequencing reveals adaptations of hairy-footed jerboas (Dipus, Dipodidae) to diverse desert environments. BMC Biol 21:182.

Perry BW, Card DC, McGlothlin JW, Pasquesi GIM, Adams RH, Schield DR, Hales NR, Corbin AB, Demuth JP, Hoffmann FG, et al. 2018. Molecular Adaptations for Sensing and Securing Prey and Insight into Amniote Genome Diversity from the Garter Snake Genome. O’Connell M, editor. Genome Biology and Evolution 10:2110–2129.

Pie MR, Campos LLF, Meyer ALS, Duran A. 2017. The evolution of climatic niches in squamate reptiles. Proc. R. Soc. B. 284:20170268.

Polansky L, Kilian W, Wittemyer G. 2015. Elucidating the significance of spatial memory on movement decisions by African savannah elephants using state–space models. Proc. R. Soc. B. 282:20143042.

Quinlan AR, Hall IM. 2010. BEDTools: a flexible suite of utilities for comparing genomic features. Bioinformatics 26:841–842.

Rautsaw RM. Phylogenomics of Vipers and the Role of Competition on Venom Evolution.

Repp RA, Schuett GW. 2008. Western Diamond-Backed Rattlesnakes, Crotalus atrox (Serpentes: Viperidae), Gain Water by Harvesting and Drinking Rain, Sleet, and Snow. The Southwestern Naturalist 53:108–114.

Rocha JL, Godinho R, Brito JC, Nielsen R. 2021. Life in Deserts: The Genetic Basis of Mammalian Desert Adaptation. Trends in Ecology & Evolution 36:637–650.

Rudolf AM, Wu Q, Li L, Wang J, Huang Y, Togo J, Liechti C, Li M, Niu C, Nie Y, et al. 2022. A single nucleotide mutation in the dual-oxidase 2 (*DUOX2*) gene causes some of the panda’s unique metabolic phenotypes. National Science Review 9:nwab125.

Sapao P, Roberson EDO, Shi B, Assassi S, Skaug B, Lee F, Naba A, Perez White BE, Córdova-Fletes C, Tsou P-S, et al. 2023. Reduced SPAG17 Expression in Systemic Sclerosis Triggers Myofibroblast Transition and Drives Fibrosis. Journal of Investigative Dermatology 143:284–293.

Schield DR, Card DC, Adams RH, Jezkova T, Reyes-Velasco J, Proctor FN, Spencer CL, Herrmann H-W, Mackessy SP, Castoe TA. 2015. Incipient speciation with biased gene flow between two lineages of the Western Diamondback Rattlesnake (Crotalus atrox). Molecular Phylogenetics and Evolution 83:213– 223.

Schield DR, Perry BW, Nikolakis ZL, Mackessy SP, Castoe TA. 2021. Population Genomic Analyses Confirm Male-Biased Mutation Rates in Snakes.Bronikowski A, editor. Journal of Heredity 112:221–227.

Secor SM, Nagy KA. 1994. Bioenergetic Correlates of Foraging Mode for the Snakes Crotalus Cerastes and Masticophis Flagellum. Ecology 75:1600–1614.

Simões BF, Sampaio FL, Douglas RH, Kodandaramaiah U, Casewell NR, Harrison RA, Hart NS, Partridge JC, Hunt DM, Gower DJ. 2016. Visual Pigments, Ocular Filters and the Evolution of Snake Vision. Mol Biol Evol 33:2483–2495.

Stone JR, Wray GA. 2001. Rapid Evolution of cis-Regulatory Sequences via Local Point Mutations. Molecular Biology and Evolution 18:1764–1770.

Striedter GF. 2016. Evolution of the hippocampus in reptiles and birds. J of Comparative Neurology 524:496–517.

Sur I, Taipale J. 2016. The role of enhancers in cancer. Nat Rev Cancer 16:483–493.

Terhorst J, Kamm JA, Song YS. 2017. Robust and scalable inference of population history from hundreds of unphased whole genomes. Nat Genet 49:303–309.

Trzeciak JR, Steele AD. 2022. Studying food entrainment: Models, methods, and musings. Front. Nutr. 9:998331.

Verbalis JG. 2003. Disorders of body water homeostasis. Best Practice & Research Clinical Endocrinology & Metabolism 17:471–503.

Verschure PFMJ, Pennartz CMA, Pezzulo G. 2014. The why, what, where, when and how of goal-directed choice: neuronal and computational principles. Phil. Trans. R. Soc. B 369:20130483.

Vijaya Shankara J, Mistlberger RE, Antle MC. 2022. Anticipation of Scheduled Feeding in BTBR Mice Reveals Independence and Interactions Between the Light- and Food-Entrainable Circadian Clocks. Front. Integr. Neurosci. 16:896200.

Wemmie JA, Chen J, Askwith CC, Hruska-Hageman AM, Price MP, Nolan BC, Yoder PG, Lamani E, Hoshi T, Freeman JH, et al. 2002. The Acid-Activated Ion Channel ASIC Contributes to Synaptic Plasticity, Learning, and Memory. Neuron 34:463– 477.

Wickham H. 2009. Ggplot2: elegant graphics for data analysis. New York: Springer

Wilson DJ, Hernandez RD, Andolfatto P, Przeworski M. 2011. A Population Genetics-Phylogenetics Approach to Inferring Natural Selection in Coding Sequences. Nachman MW, editor. PLoS Genet 7:e1002395.

Wray GA. 2007. The evolutionary significance of cis-regulatory mutations. Nat Rev Genet 8:206–216.

Xu H, Fang C, Xu W, Wang C, Song Y, Zhu C, Fang W, Fan G, Lv W, Bo J, et al. 2025. Evolution and genetic adaptation of fishes to the deep sea. Cell 188:1393–1408.e13.

Yang G, Jia M, Li G, Zang Y-Y, Chen Y-Y, Wang Y-Y, Zhan S-Y, Peng S-X, Wan G, Li W, et al. 2024. TMEM63B channel is the osmosensor required for thirst drive of interoceptive neurons. Cell Discov 10:1.

Yeaman S. 2022. Evolution of polygenic traits under global *vs* local adaptation. Genetics 220:iyab134.

Zhang F, Zhang T, Dong H, Jiang J, Yang G, Seim I, Tian R. 2025. Comparative Genomics Uncovers Molecular Adaptations for Cetacean Deep-Sea Diving. Molecular Ecology 34:e17678.

Zhang J, Liu Q. 2015. Cholesterol metabolism and homeostasis in the brain. Protein Cell 6:254–264.

Zhang Tao, Chen J, Zhang J, Guo Y, Zhou X, Li M, Zheng Z, Zhang Tong-Zuo, Murphy RW, Nevo E, et al. 2021. Phenotypic and genomic adaptations to the extremely high elevation in plateau zokor (*Myospalax baileyi*/0. Molecular Ecology 30:5765–5779.

Zhong Q-M, Wang J-L. 2022. Seasonal flexibility of kidney structure and factors regulating water and salt in *Eremias multiocellata*. Comparative Biochemistry and Physiology Part A: Molecular & Integrative Physiology 274:111301.

