## Supplemental Material for "Differential adaptation and genic divergence underlying drought tolerance among rattlesnakes within a phylogenetic framework"


Biddy et al.



Table S1. Read coverage

Table S2. Range of read depth and missingness

Table S3. SMC++ results

Table S4. GO terms

Table S5. Variants per candidate gene

Table S6. MK genes and variants in functional domains

Table S7. Biomolecular structure results of functional variants from AlphaFold3 and ChimeraXl

Figure S1. Mapping rates per reference genome

Figure S2. Number of variants by genomic feature by species

Figure S3. Principal Components Analyses (PCAs)

Figure S4. Linear models with PC2 loadings from *Crotalus atrox* by lane and sex

Figure S5. StairwayPlot2 results per population.

Figure S6. SMC++ results per population.

Figure S7. Protein interaction networks for *Crotalus pyrrhus* and *C. tigris*.

Figure S8. STRING interaction network of the genes under selection between *Crotalus pyrrhus* and *C. tigris* based on dN/dS

Figure S9. Volcano plot of genes for MK test

Figure S10. Graphics Interchange Format (GIF) of predicted protein structures between *Crotalus pyrrhus* (beige) and *C. tigris* (blue).

Table S1. Minimum, maximum, mean, and median read coverage for each *Crotalus* species. See figure 1 for the which reference genome was used for mapping.

| Species | Min | Max | Mean | Median |
| --- | --- | --- | --- | --- |
| *C. atrox* | 3.17 | 12.22 | 4.92 | 4.51 |
| *C. cerastes* | 3.24 | 8.40 | 4.95 | 4.66 |
| *C. pyrrhus* | 3.19 | 12.89 | 6.27 | 4.625 |
| *C. tigris* | 3.67 | 8.94 | 5.26 | 5.06 |

Table S2. Range of read depth and missingness by individuals used for demographic reconstruction with SMC++. F_missing is the fraction of missing genotypes.

| Sample_ID | **Species** | **Population** | **Sex** | **Mean_Seq_Depth** | **F_Missing** |
| --- | --- | --- | --- | --- | --- |
| Ca10 | *Crotalus atrox* | East | F | 6.92126 | 0.0294797 |
| Ca22 | *Crotalus atrox* | East | F | 6.47486 | 0.0353659 |
| Ca05 | *Crotalus atrox* | East | M | 6.43591 | 0.0367209 |
| Ca04 | *Crotalus atrox* | East | M | 6.24688 | 0.0411997 |
| Ca21 | *Crotalus atrox* | East | F | 6.00087 | 0.0452961 |
| Ca33 | *Crotalus atrox* | East | M | 6.00016 | 0.0496174 |
| CaW4 | *Crotalus atrox* | West | F | 6.71305 | 0.0294818 |
| CaW7 | *Crotalus atrox* | West | F | 6.58744 | 0.0337547 |
| Ca42 | *Crotalus atrox* | West | M | 6.46769 | 0.0407165 |
| CaW8 | *Crotalus atrox* | West | F | 6.37856 | 0.0364772 |
| Ca49 | Crotalus atrox | West | M | 6.32251 | 0.0406115 |
| CaW3 | *Crotalus atrox* | West | M | 6.05251 | 0.0422984 |
| CcE3 | *Crotalus cerastes* | East | M | 6.92955 | 0.0506501 |
| CcE8 | *Crotalus cerastes* | East | M | 6.64607 | 0.0518898 |
| CcE4 | *Crotalus cerastes* | East | M | 6.59621 | 0.0537161 |
| Cc11 | *Crotalus cerastes* | East | M | 6.35705 | 0.0615613 |
| CcE7 | *Crotalus cerastes* | East | M | 6.0299 | 0.0623302 |
| Cc06 | *Crotalus cerastes* | East | M | 5.6932 | 0.0785829 |
| Cc45 | *Crotalus cerastes* | West | M | 7.59509 | 0.0977969 |
| CcW6 | *Crotalus cerastes* | West | M | 7.23801 | 0.0580295 |
| CcW8 | *Crotalus cerastes* | West | M | 6.07142 | 0.0627015 |
| CcW7 | *Crotalus cerastes* | West | M | 5.62895 | 0.0754034 |
| CcW5 | *Crotalus cerastes* | West | M | 5.57283 | 0.0783972 |
| CcW3 | *Crotalus cerastes* | West | M | 5.32775 | 0.0901765 |
| Cp01 | *Crotalus pyrrhus* | West | F | 4.90562 | 0.0682713 |
| Cp04 | *Crotalus pyrrhus* | West | M | 4.88393 | 0.0630141 |
| Cp26 | *Crotalus pyrrhus* | West | F | 4.86085 | 0.0779833 |
| Cp25 | *Crotalus pyrrhus* | West | M | 4.60887 | 0.0778185 |
| Cp20 | *Crotalus pyrrhus* | West | M | 4.34789 | 0.0911398 |
| Cp17 | *Crotalus pyrrhus* | West | F | 4.32826 | 0.096267 |
| CtL7 | *Crotalus tigris* | East | M | 6.46328 | 0.0218664 |
| Ct01 | *Crotalus tigris* | East | F | 6.21099 | 0.0308476 |

| | | | | | |
|---|---|---|---|---|---|
| CtL1 | *Crotalus tigris* | East | M | 6.00371 | 0.030249 |
| Ct03 | *Crotalus tigris* | East | F | 5.88919 | 0.0377565 |
| Ct10 | *Crotalus tigris* | East | F | 5.83783 | 0.0478564 |
| CtL2 | *Crotalus tigris* | East | M | 5.7014 | 0.037189 |

Table S3. SMC++ results and details for each *Crotalus* species: Maximum Expectation-Maximum (EM) iterations, number of iterations (Iters), binary convergence, total run time, and the final log-likelihood estimates.

| Population | Max EM iters | Iters run | Converged? | Final log-likelihood |
|---|---|---|---|---|
| atrox_e_central | 20 | 13 | Yes | -242,555.84 |
| atrox_w_central | 20 | 11 | Yes | -222,155.61 |
| cerastes_e_central | 20 | 25 | Yes | −1,503,944.75 |
| cerastes_w_central | 20 | 27 | Yes | −1,525,076.26 |
| pyrrhus_w_central | 20 | 17 | Yes | -1,021,852.74 |
| tigris_e_central | 20 | 14 | Yes | -503,452.87 |

Table S4. Biological processes GO terms, IDs, adjusted p-values, and intersection size for fixed FST promoters between *Crotalus pyrrhus* and *C. tigris*.

| source | term_name | term_id | adjusted_p_value | intersection_size |
|---|---|---|---|---|
| GO:BP | developmental process | GO:0032502 | 0.007054 | 31 |
| GO:BP | regulation of synapse structure or activity | GO:0050803 | 0.007054 | 7 |
| GO:BP | regulation of synapse organization | GO:0050807 | 0.007054 | 7 |
| GO:BP | anatomical structure development | GO:0048856 | 0.008238 | 29 |
| GO:BP | cell junction organization | GO:0034330 | 0.008567 | 10 |
| GO:BP | cell junction assembly | GO:0034329 | 0.008567 | 8 |
| GO:BP | synapse organization | GO:0050808 | 0.014604 | 8 |
| GO:BP | ureteric bud elongation | GO:0060677 | 0.026775 | 2 |
| GO:BP | regulation of intracellular signal transduction | GO:1902531 | 0.031354 | 14 |

| | | | | |
|---|---|---|---|---|
| GO:BP | establishment or maintenance of cell polarity | GO:0007163 | 0.038675 | 5 |
| GO:BP | fibroblast growth factor receptor signaling pathway | GO:0008543 | 0.038685 | 4 |
| GO:BP | multicellular organism development | GO:0007275 | 0.038685 | 23 |
| GO:BP | positive regulation of intracellular signal transduction | GO:1902533 | 0.039093 | 10 |
| GO:BP | anterograde trans-synaptic signaling | GO:0098916 | 0.039776 | 8 |
| GO:BP | trans-synaptic signaling, modulating synaptic transmission | GO:0099550 | 0.039776 | 2 |
| GO:BP | trans-synaptic signaling | GO:0099537 | 0.039776 | 8 |
| GO:BP | synaptic signaling | GO:0099536 | 0.039776 | 8 |
| GO:BP | establishment of cell polarity | GO:0030010 | 0.039776 | 4 |
| GO:BP | chemical synaptic transmission | GO:0007268 | 0.039776 | 8 |
| GO:BP | synapse assembly | GO:0007416 | 0.039776 | 5 |
| GO:BP | male sex determination | GO:0030238 | 0.039776 | 2 |
| GO:BP | DNA damage response, signal transduction by p53 class mediator | GO:0030330 | 0.039776 | 3 |
| GO:BP | response to fibroblast growth factor | GO:0071774 | 0.039776 | 4 |
| GO:BP | regulation of synapse assembly | GO:0051963 | 0.039776 | 4 |

| | | | | |
|---|---|---|---|---|
| GO:BP | regulation of multicellular organismal development | GO:2000026 | 0.039776 | 11 |
| GO:BP | negative regulation of cell adhesion mediated by integrin | GO:0033629 | 0.039776 | 2 |
| GO:BP | cellular response to fibroblast growth factor stimulus | GO:0044344 | 0.039776 | 4 |
| GO:BP | negative regulation of neuron apoptotic process | GO:0043524 | 0.039776 | 4 |
| GO:BP | intracellular signal transduction | GO:0035556 | 0.039776 | 17 |
| GO:BP | establishment of epithelial cell apical/basal polarity | GO:0045198 | 0.039776 | 2 |
| GO:BP | system development | GO:0048731 | 0.039776 | 20 |
| GO:BP | regulation of cell junction assembly | GO:1901888 | 0.039776 | 5 |
| GO:BP | positive regulation of MAPK cascade | GO:0043410 | 0.040346 | 6 |
| GO:BP | regulation of MAPK cascade | GO:0043408 | 0.043404 | 7 |
| GO:BP | cell adhesion | GO:0007155 | 0.043404 | 11 |
| GO:BP | regulation of alpha-beta T cell differentiation | GO:0046637 | 0.043897 | 3 |
| GO:BP | regulation of cell communication | GO:0010646 | 0.043897 | 18 |
| GO:BP | regulation of signaling | GO:0023051 | 0.043897 | 18 |

| | | | | |
|---|---|---|---|---|
| GO:BP | positive regulation of response to stimulus | GO:0048584 | 0.044151 | 14 |
| GO:BP | cell motility | GO:0048870 | 0.044601 | 12 |
| GO:BP | establishment of apical/basal cell polarity | GO:0035089 | 0.046575 | 2 |
| GO:BP | cell-cell signaling | GO:0007267 | 0.046575 | 10 |
| GO:BP | protein modification process | GO:0036211 | 0.046575 | 14 |
| GO:BP | sex determination | GO:0007530 | 0.046575 | 2 |
| GO:BP | positive regulation of signal transduction | GO:0009967 | 0.046575 | 11 |
| GO:BP | neuron migration | GO:0001764 | 0.046861 | 4 |

Table S5. The amount of fixed nonsynonymous (Fn), fixed synonymous (Fs), polymorphic nonsynonymous (Pn), and polymorphic synonymous (Ps) sites for each gene that were significant from a Fisher’s Exact Test and have a neutrality index < 1. Neutrality indices (NI) were calculated as a ratio: (Pn/Ps)/(Fn/Fs). Nominal p-values were calculated with a Fisher’s Exact test. Number of putative promoter mutations for each gene.

| Gene | Fn | Fs | Pn | Ps | NI | p-value | Promoter mutations |
|---|---|---|---|---|---|---|---|
| *E4F1* | 5 | 3 | 2 | 14 | 0.086 | 0.021 | 0 |
| *RC3H2* | 10 | 11 | 8 | 31 | 0.28 | 0.04 | 0 |
| *ADAMTS4* | 10 | 13 | 4 | 26 | 0.2 | 0.026 | 0 |
| *FOXM1* | 11 | 5 | 8 | 17 | 0.214 | 0.028 | 0 |
| *HERC3* | 21 | 12 | 1 | 10 | 0.058 | 0.004 | 0 |
| *VARS* | 6 | 4 | 9 | 38 | 0.158 | 0.015 | 1 |
| *VWA8* | 7 | 2 | 7 | 31 | 0.064 | 0.001 | 1 |
| *CD4* | 14 | 3 | 0 | 4 | 0 | 0.006 | 1 |
| *COL7A1* | 17 | 9 | 4 | 10 | 0.212 | 0.046 | 1 |
| *PCDH8* | 4 | 4 | 7 | 38 | 0.184 | 0.048 | 2 |
| *NOTCH1* | 10 | 26 | 11 | 82 | 0.349 | 0.035 | 2 |
| *RBCK1* | 3 | 0 | 6 | 15 | 0 | 0.041 | 3 |
| *DOCK3* | 5 | 6 | 0 | 9 | 0 | 0.038 | 3 |

| | | | | | | | |
|---|---|---|---|---|---|---|---|
| *DACT2* | 6 | 4 | 2 | 22 | 0.061 | 0.003 | 3 |
| *DUOX2* | 5 | 0 | 0 | 3 | 0 | 0.018 | 4 |
| *ARHGAP30* | 13 | 5 | 13 | 20 | 0.25 | 0.04 | 4 |
| *ULK2* | 3 | 2 | 5 | 36 | 0.092 | 0.031 | 5 |
| *CCDC73* | 8 | 1 | 1 | 4 | 0.031 | 0.023 | 5 |
| *NTRK2* | 16 | 1 | 10 | 7 | 0.089 | 0.039 | 5 |
| *ABCA8A* | 19 | 8 | 10 | 17 | 0.248 | 0.028 | 5 |
| *SCNN1D* | 7 | 10 | 1 | 13 | 0.11 | 0.045 | 6 |
| *VWA3A* | 3 | 0 | 3 | 12 | 0 | 0.024 | 8 |
| *ZSC29* | 4 | 0 | 7 | 12 | 0 | 0.037 | 8 |
| *CRYBA2* | 8 | 0 | 3 | 4 | 0 | 0.02564103 | 8 |
| *CHD9* | 19 | 25 | 5 | 22 | 0.29904306 | 0.041 | 8 |
| *TMEM63B* | 6 | 6 | 0 | 7 | 0 | 0.044 | 9 |
| *SERPING1* | 11 | 4 | 0 | 3 | 0 | 0.043 | 9 |
| *ZBTB48* | 7 | 1 | 2 | 10 | 0.028 | 0.004 | 10 |
| *EFCAB5* | 8 | 1 | 23 | 25 | 0.115 | 0.031 | 10 |
| *IFT81* | 9 | 8 | 2 | 14 | 0.127 | 0.025 | 11 |
| *METTL22* | 10 | 3 | 4 | 10 | 0.12 | 0.021 | 11 |
| *DDX58* | 3 | 2 | 2 | 17 | 0.078 | 0.042 | 13 |
| *MYO5A* | 5 | 6 | 12 | 57 | 0.253 | 0.049 | 13 |
| *ERCC8* | 6 | 1 | 0 | 3 | 0 | 0.033 | 13 |
| *DMXL2* | 14 | 28 | 4 | 40 | 0.2 | 0.008 | 13 |
| *ABCA5* | 3 | 1 | 4 | 25 | 0.053 | 0.023 | 14 |
| *PTCD1* | 3 | 0 | 9 | 25 | 0 | 0.028 | 14 |
| *CCDC63* | 6 | 3 | 0 | 5 | 0 | 0.031 | 14 |
| *MYO5A* | 10 | 15 | 5 | 31 | 0.242 | 0.0334 | 14 |
| *ASIC1* | 12 | 5 | 0 | 3 | 0 | 0.049 | 14 |
| *CHM* | 13 | 7 | 0 | 4 | 0 | 0.031 | 14 |
| *PPIL6* | 8 | 5 | 0 | 7 | 0 | 0.015 | 15 |
| *NCOR1* | 7 | 11 | 4 | 45 | 0.14 | 0.006 | 16 |
| *OR-108* | 3 | 0 | 6 | 17 | 0 | 0.032 | 17 |
| *CPLX2* | 6 | 0 | 0 | 3 | 0 | 0.012 | 17 |
| *FBXO46* | 4 | 4 | 1 | 15 | 0.067 | 0.028 | 18 |
| *FBN3* | 3 | 0 | 4 | 19 | 0 | 0.013 | 19 |
| *OR-114* | 3 | 0 | 3 | 12 | 0 | 0.024 | 19 |
| *SLC24A5* | 6 | 3 | 0 | 7 | 0 | 0.011 | 20 |
| *CFB* | 6 | 2 | 1 | 12 | 0.028 | 0.003 | 22 |
| *TUT1* | 8 | 2 | 1 | 6 | 0.042 | 0.015 | 22 |
| *HS3ST2* | 10 | 4 | 10 | 18 | 0.222 | 0.049 | 23 |

| | | | | | | | |
|---|---|---|---|---|---|---|---|
| *SPAG17* | 15 | 6 | 5 | 12 | 0.167 | 0.021 | 23 |
| *C11ORF42* | 7 | 1 | 3 | 7 | 0.061 | 0.025 | 24 |
| *TNFRSF1B* | 5 | 3 | 6 | 22 | 0.164 | 0.04 | 26 |
| *ZSCAN12* | 21 | 7 | 9 | 12 | 0.25 | 0.037 | 33 |
| *KLC2* | 7 | 7 | 1 | 22 | 0.045 | 0.002 | 34 |

Table S6. MK genes that had fixed nonsynonymous substitutions in protein domains. There were some genes that had substitutions in multiple protein domains, so protein domain substitution was enumerated. We included the different thematic clusters each gene was assigned to. Protein domains were estimated with InterProScan.

| Gene | Thematic cluster | Substitutions | Mutations in protein domains | Protein domains |
|---|---|---|---|---|
| *ASIC1* | Brain/behavior | 12 | 3 | Acid-sensing ion channel domain |
| *ABCA5* | Brain/behavior | 3 | 1 | ABC-2 Family Transporter |
| *HERC3* | Brain/behavior, Vision, Immune, Metabolism | 21 | 1 | HECT domain profile |
| | | | 18 | HECT, E3 ligase catalytic domain |
| | | | 1 | Regulator of chromosome condensation repeat profile |
| *DACT2* | Hydration, Brain/behavior | 6 | 3 | DAPPER-RELATED |
| | | | 2 | DAPPER |
| *SCNN1D* | Hydration | 7 | 1 | Acid-sensing ion channel domain |
| *ABCA8A* | Metabolism | 19 | 6 | ABC-2 family transporter protein |
| | | | 2 | ABC transporter |
| | | | 1 | ACT-like domain |
| | | | 1 | ABCA1-like, C-terminal R1 regulatory domain |
| *DMXL2* | Metabolism, Brain/behavior | 14 | 2 | YVTN repeat-like/Quinoprotein |

| | | | | |
|---|---|---|---|---|
| | | | | amine dehydrogenase |
| *VWA8* | Metabolism, Vision | 7 | 2 | P-loop containing nucleoside triphosphate hydrolases |
| *DUOX2* | Metabolism | 5 | 5 | Heme-dependent peroxidase |
| *FBN3* | Metabolism, Vision, Development | 3 | 2 | TGF-beta binding domain |
| | | | 1 | Calcium-binding EFG-like domain |
| *DDX58* | Transcription/Chromatin remodeling, Immune | 3 | 2 | P-loop containing nucleotide triphosphate hydrolases |
| | | | 1 | RIG-I-like (RLR) C-terminal regulatory (CTR) domain |
| *METTL22* | DNA repair | 10 | 3 | S-adenosyl L-methionine-dependent methyltransferase |
| *CHD9* | Transcription/Chromatin remodeling | 19 | 1 | Homeodomain-like |
| *ZBTB48* | Transcription/Chromatin remodeling | 7 | 1 | Broad complex, Tramtrack and Bric a brac |
| | | | 1 | Potassium channel Kv1.1; chain A |
| | | | 1 | Classic Zingc Finger |
| *FOXM1* | Transcription/Chromatin remodeling, Speciation, DNA repair | 11 | 1 | Winged helix-like DNA-binding domain |
| *VARS* | Transcription/Chromatin remodeling, Development | 6 | 2 | Soluble glutathione S-transferase C-terminal domain |
| | | | 1 | tRNA synthetase class 1 |
| | | | 1 | Anticodon-binding domain of a subclass of class 1 |

| | | | | |
|---|---|---|---|---|
| | | | | aminoacyl-tRNA synthetases |
| *TUT1* | Transcription/Chromatin remodeling | 8 | 1 | Poly(A) RNA polymerase, mitochondrial-like central palm domain |
| *SLC24A5* | Skin | 6 | 1 | NCX, central ion-bindint retion |
| *COL7A1* | Skin | 17 | 5 | Collagen triple helix repeat |
| *MYO5A* | Skin | 10 | 2 | Myosin. Large ATPases |
| | | | 1 | IQ motif profile |
| *ERCC8* | DNA repair, Vision | 6 | 2 | WD40 repeats |
| | | | 1 | Trp-Asp (WD) repeats profile |
| *SERPING1* | Vision, Immune | 11 | 4 | Serine proteinase inhibitor |
| *CHM* | Vision | 13 | 8 | FAD/NAD(P)-binding domain |
| | | | 3 | Guanine Nucleotide Dissociation Inhibitor, domain 2 |

Table S7. Pruned (residues in conserved protein domains) and full root mean-squared deviations (RMSD) between candidate loci under selection between *Crotalus pyrrhus* and *C. tigris*. Protein structures were predicted with AlphaFold3, and we used ChimeraX to quantify RMSD. See Table 4 for which thematic category these candidate loci under selection are associated with.

| **Gene** | Full RMSD | Pruned RMSD |
|---|---|---|
| *ABCA5* | 10.943 | 0.915 |
| *ABCA8A* | 1.61 | 0.764 |
| *ADAMTS4* | 30.027 | 0.706 |
| *ARHGAP30* | 57.867 | 0.768 |
| *ASIC1* | 10.047 | 0.449 |
| *C11ORF42* | 16.44 | 0.542 |
| *CCDC63* | | |
| *CD4* | 12.57 | 0.727 |
| *CFB* | 10.724 | 0.42 |
| *CHD9* | 58.955 | 0.415 |

| | | |
|---|---|---|
| *CHM* | 17.606 | 0.325 |
| *COL7A1* | 82.749 | 1.146 |
| *CPLX2* | | |
| *CRYBA2* | 14.352 | 1.084 |
| *DACT2* | 45.257 | 1.25 |
| *DDX58* | 10.215 | 0.566 |
| *DMXL2* | 8.54 | 0.841 |
| *DOCK3* | 34.168 | 1.06 |
| *DUOX2* | 4.55 | 0.244 |
| *EFCAB5* | 31.795 | 0.843 |
| *ERCC8* | | |
| *FFBN3* | 20.613 | 0.68 |
| *FBXO46* | 38.43 | 0.39 |
| *HERC3* | 6.771 | 0.684 |
| *HS3ST2* | 63.161 | 0.372 |
| *IFT81* | 44.768 | 0.987 |
| *KLC2* | 44.061 | 0.61 |
| *METTL22* | 25.174 | 0.346 |
| *MYO5A* | 25.492 | 0.647 |
| *MYO5C* | 37.212 | 0.745 |
| *NCOR1* | 46.291 | 1.037 |
| *NOTCH1* | 70.419 | 1.533 |
| *NTRK2* | | |
| *OR-108-CHRM1* | 0.813 | 0.303 |
| *OR-114-CHRM6* | 2.218 | 0.271 |
| *PCDH8* | 58.61 | 0.962 |
| *PPIL6* | 27.375 | 0.701 |
| *PTCD1* | 8.299 | 0.535 |
| *RBCK1* | 14.658 | 0.792 |
| *RC3H2* | 60.907 | 0.501 |
| *SCNN1D* | 23.932 | 0.792 |
| *SERPING1* | 17.316 | 0.298 |
| *SLC24A5* | 34.637 | 0.607 |
| *SPAG17* | 36.061 | 0.832 |
| *CCDC73* | 40.231 | 1.028 |
| *E4F1* | 35.614 | 1.09 |
| *FOXM1* | 64.683 | 0.122 |
| *ZBTB48* | 43.513 | 0.989 |
| *TMEM63B* | | |
| *TNFRSF1B* | 37.461 | 0.632 |
| *TUT1* | 17.097 | 0.298 |
| *ULK2* | 47.609 | 0.896 |
| *VARS* | 2.674 | 0.797 |
| *VWA3A* | 6.721 | 0.577 |
| *VWA8* | 36.162 | 0.578 |

| | | |
|---|---|---|
| *ZSC29* | 34.753 | 0.454 |
| *ZSCAN12* | | |

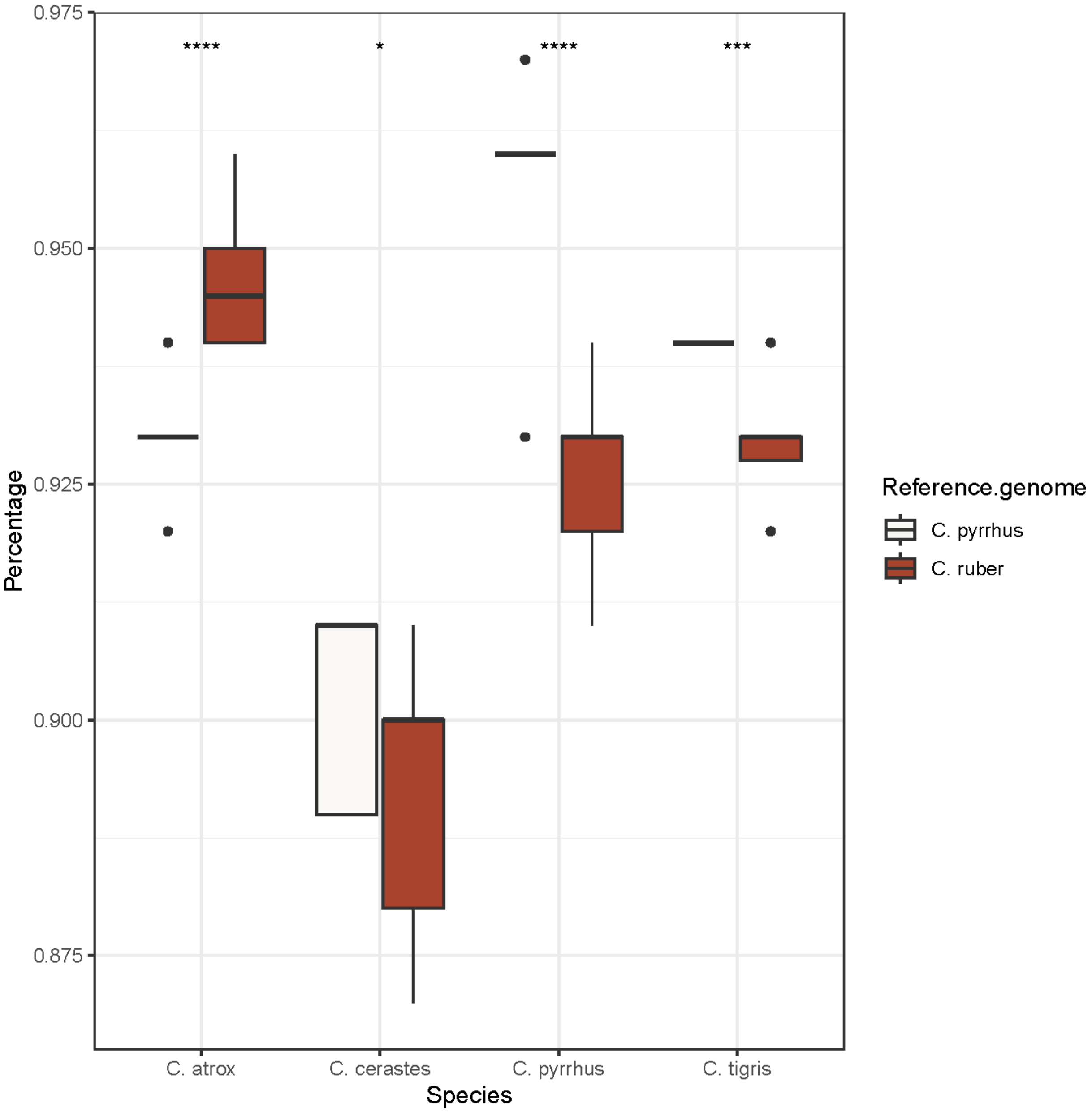



Figure S1. Mapping percentage rates for each sampled *Crotalus* species used in this study compared to two different reference genomes that have differing lineage divergence between our species. We used a Wilcoxon signed-rank test among each species and the reference genome they were mapped to. Statistically significant differences were found among each comparison. We used the reference genome that had the highest mapping percentage for alignment and variant calling. We used the *C.*

*ruber* reference genome for *C. atrox*, and we used the *C. pyrrhus* reference genome for *C. cerastes, C. pyrrhus,* and *C. tigris.*

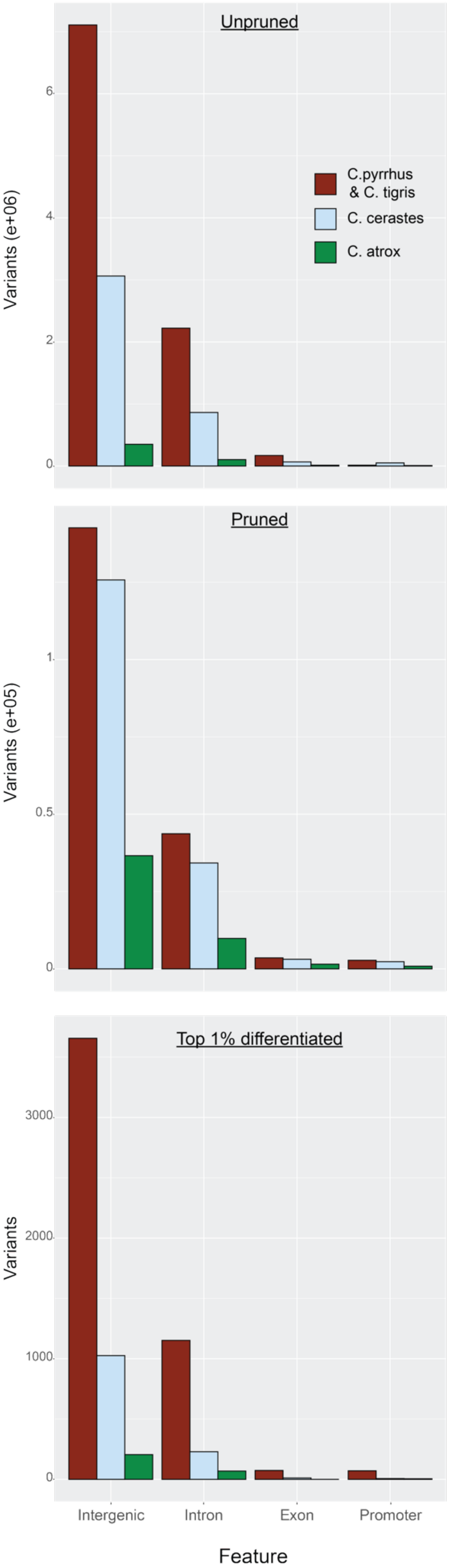

Unpruned
Variants (e+06)
6
4
2
0
C.pyrrhus & C. tigris
C. cerastes
C. atrox
Pruned
Variants (e+05)
1
0.5
0
Top 1% differentiated
Variants
3000
2000
1000
0
Intergenic
Intron
Exon
Promoter
Feature

Figure S2. Number of variants by genomic feature by species and for filtered, unpruned variants, linkage pruned variants, and FST top 1% differentiated loci.

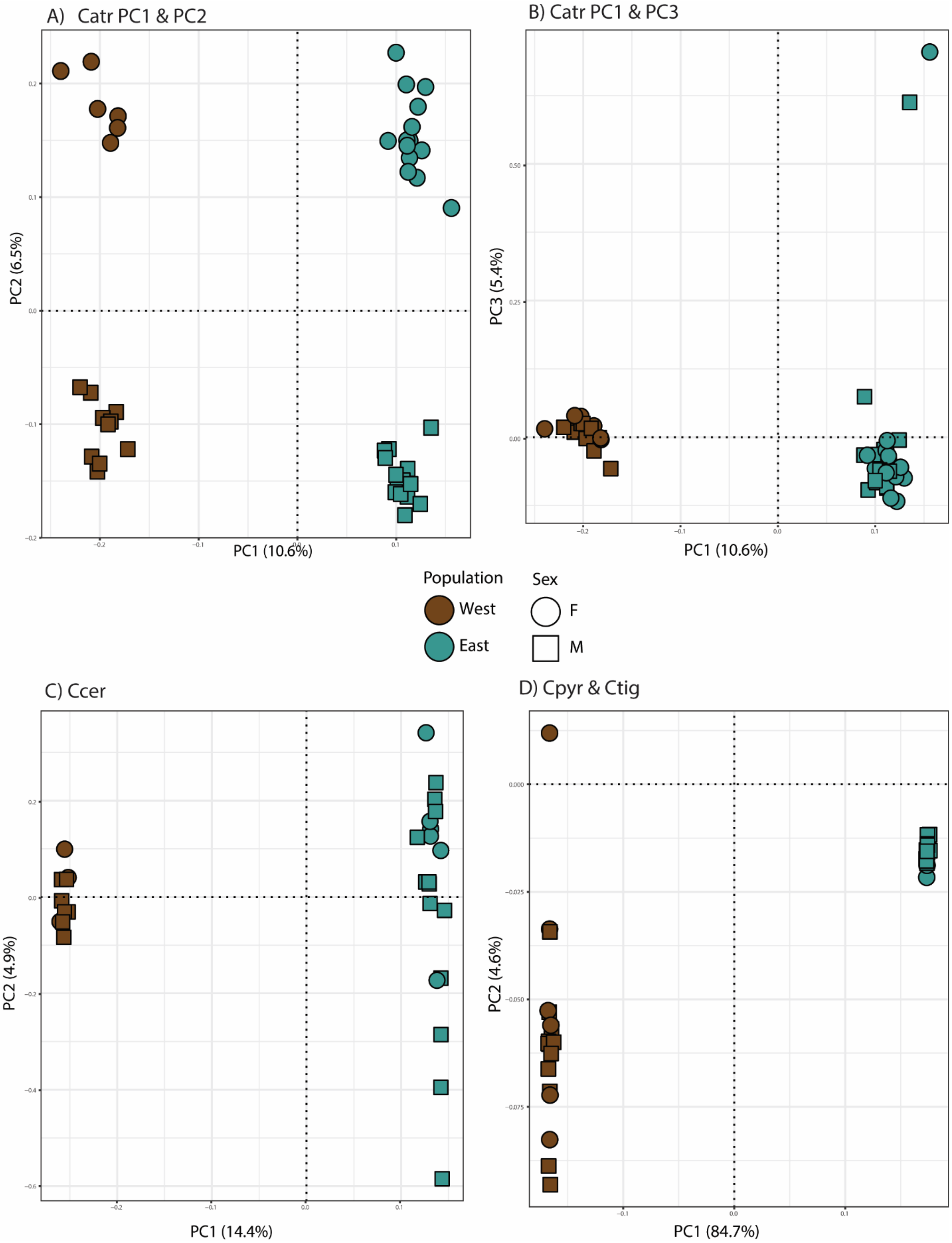

A) Catr PC1 & PC2
PC2 (6.5%)
0.2
0.1
0.0
−0.1
−0.2
−0.2
−0.1
0.0
0.1
PC1 (10.6%)
B) Catr PC1 & PC3
PC3 (5.4%)
0.50
0.25
0.00
−0.2
−0.1
0.0
0.1
PC1 (10.6%)
Population
West
East
Sex
F
M
C) Ccer
PC2 (4.9%)
0.2
0.0
−0.2
−0.4
−0.6
−0.2
−0.1
0.0
0.1
PC1 (14.4%)
D) Cpyr & Ctig
PC2 (4.6%)
0.000
−0.025
−0.050
−0.075
−0.1
0.0
0.1
PC1 (84.7%)

Figure S3. Principal Components Analysis (PCA) generated for each lineage comparison (see Figure 1). Western individuals are brown, and eastern individuals are teal. Females are circle, and males are squares. A) PCA of *Crotalus atrox* shows a population split along PC1 (10.6% variance explained) and sex split along PC2 (6.5% variance explained). B) PCA of *C. atrox* for PC1 and PC3 (5.4% variance explained) shows that the sex signal was specific to PC2. C) PCA of *C. cerastes* shows a population split along PC1 (14.4 % variance explained) and PC2 explained 4.9% of the variance. D) PCA of *C. pyrrhus* and *C. tigris* shows a species split along PC1 (84.7% variance explained) and PC2 explained 4.6% of variance.

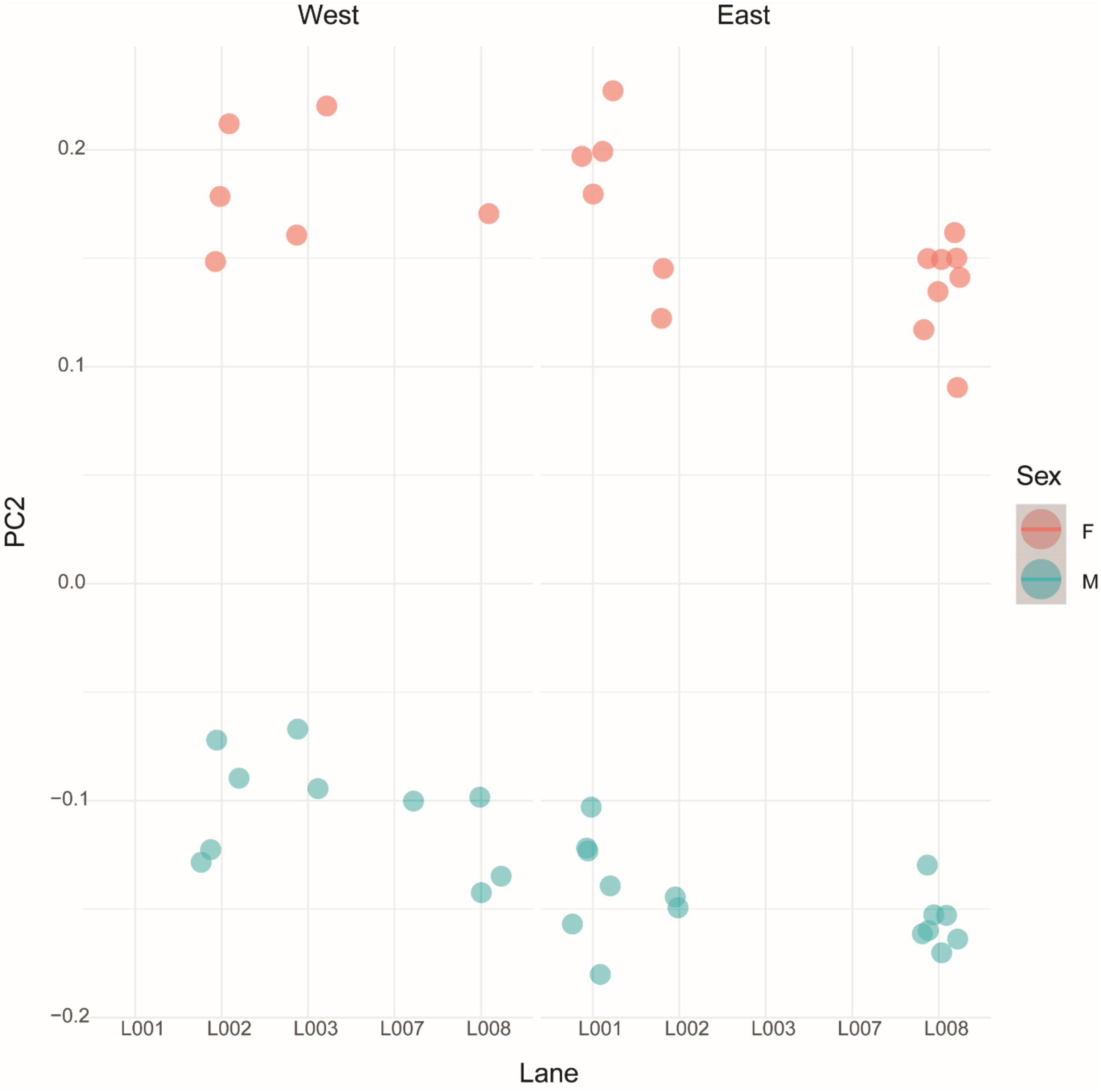

Figure S4. Linear models with PC2 loadings from *Crotalus atrox* by lane and sex are best explained by variation allele frequency by sex rather than sequencing lane.

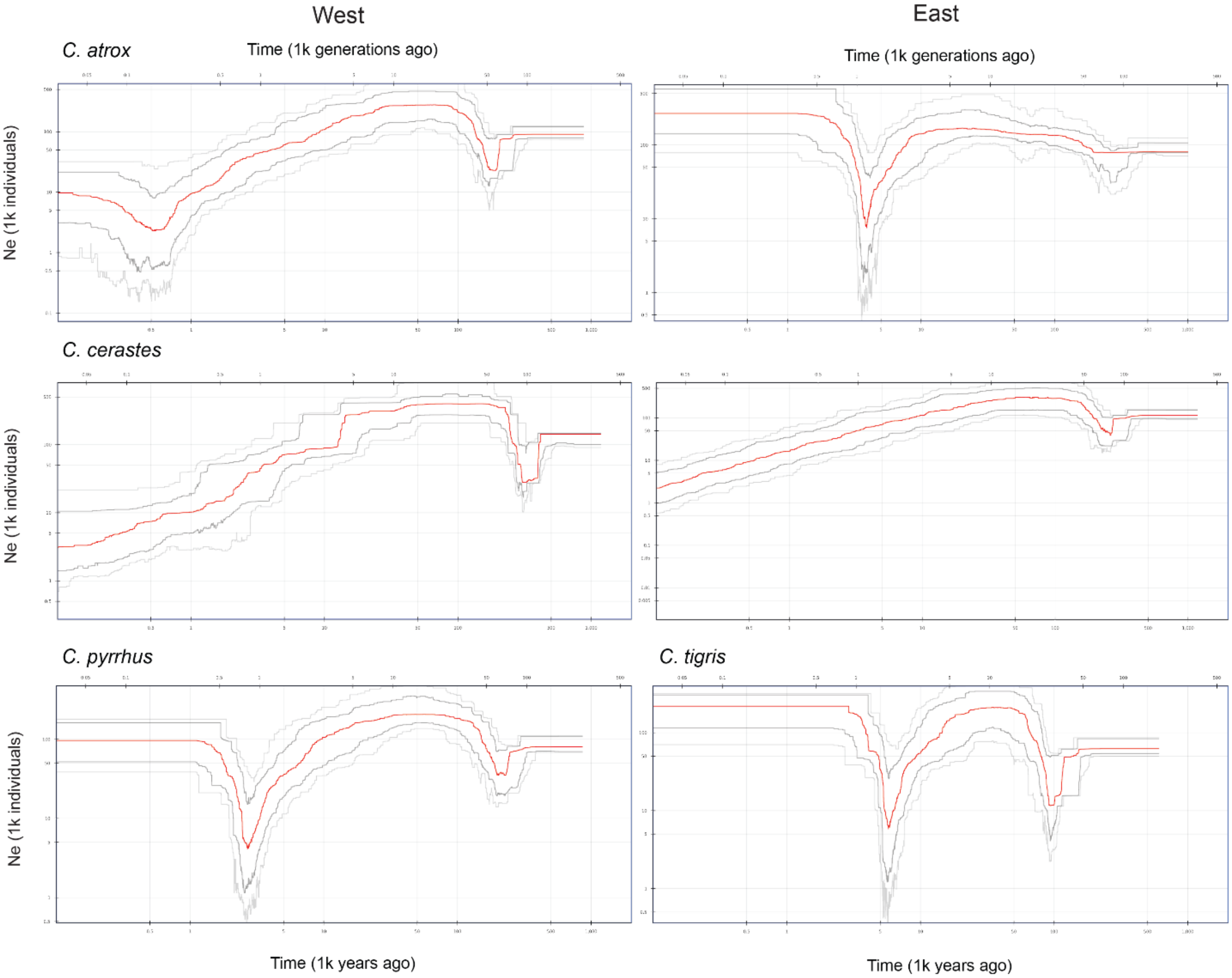


Figure S5. StairwayPlot2 for each *Crotalus* species and population. The top x-axis shows time in generations (3.3 years; Castoe et al., 2007). The bottom x-axis shows time in years. The y-axis is the effective population size (Ne) in 1k individuals.

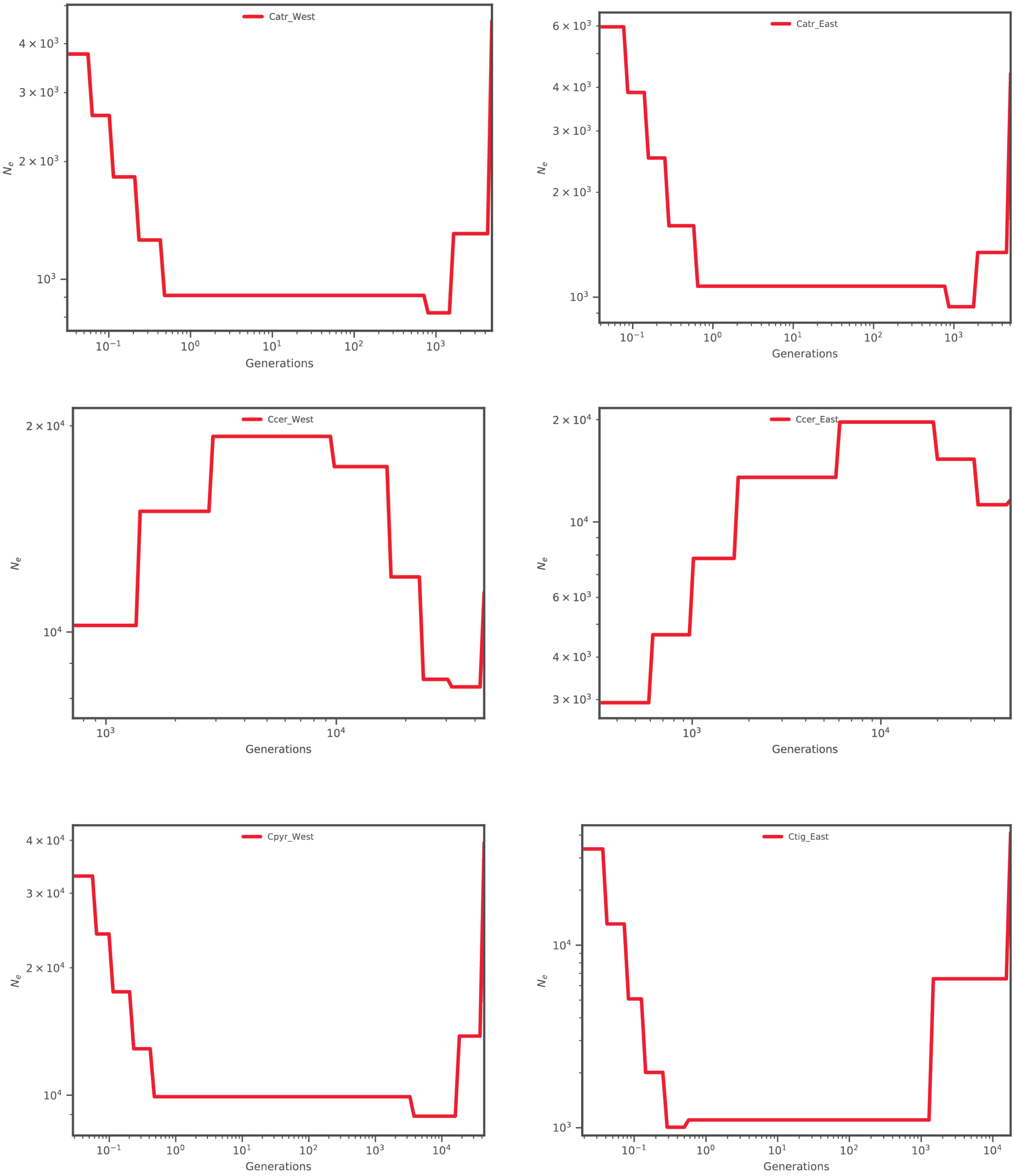


Figure S6. SMC++ for each *Crotalus* species and population. The top x-axis shows time in generations (3.3 years; Castoe et al., 2007). The y-axis is the effective population size (Ne) in a log scale.

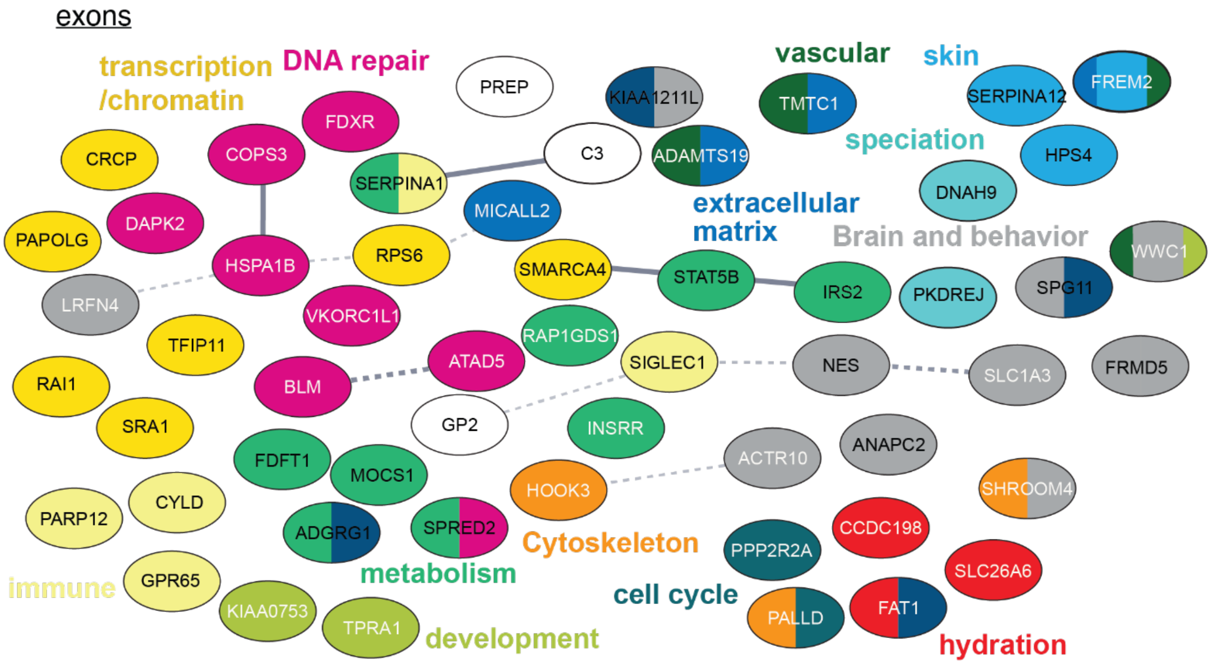


Figure S7. Protein interaction networks for *Crotalus pyrrhus* and *C. tigris*, showing the fixed alleles between species in exonic regions. Genes are colored by the same functional categories as Figures 3 and 4.

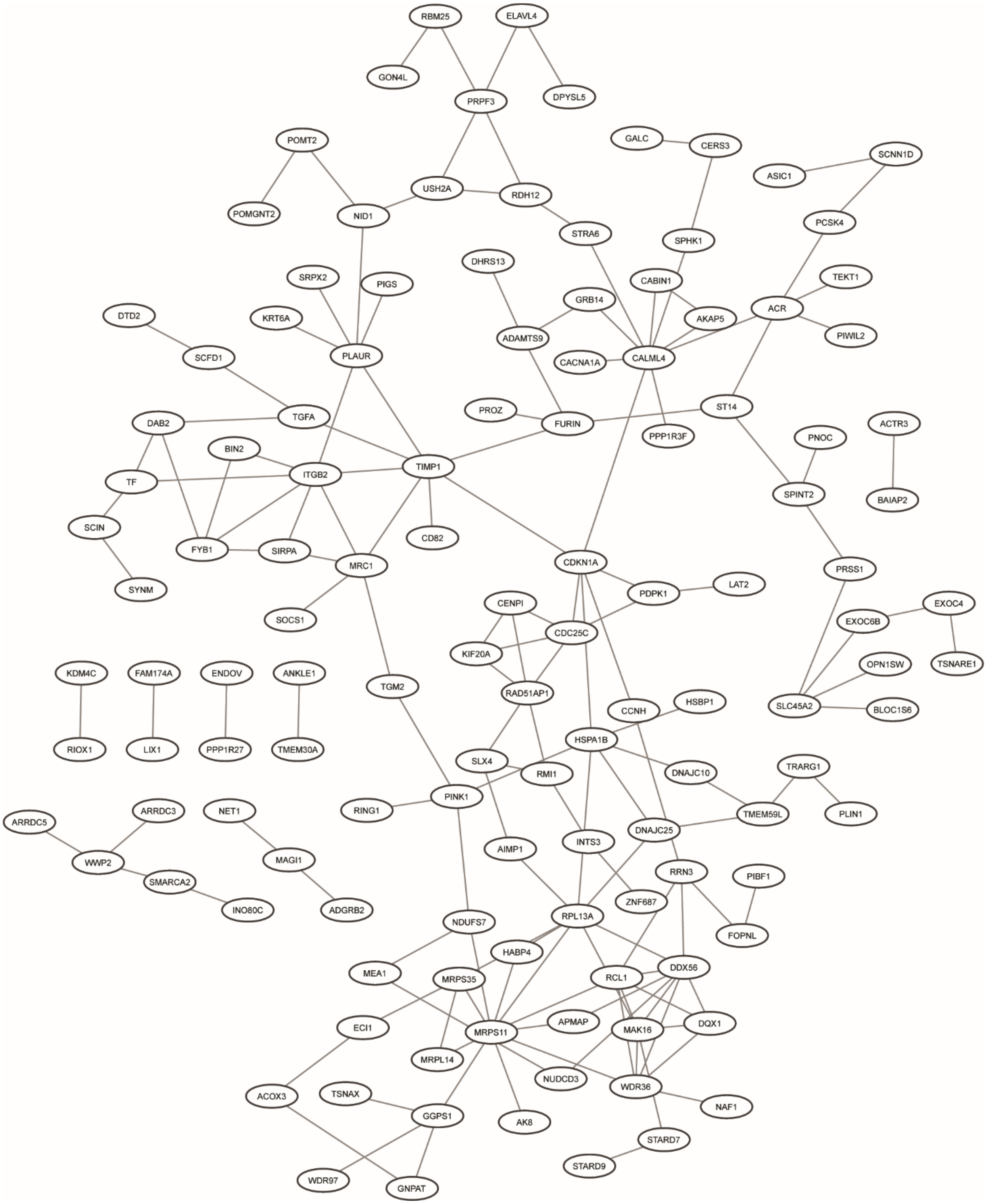


Figure S8. STRING interaction network of the genes under selection between *Crotalus pyrrhus* and *C. tigris* based on dN/dS with GenomegaMap (Wilson et al., 2020). Nodes are proteins, and edges indicate protein-protein interactions.

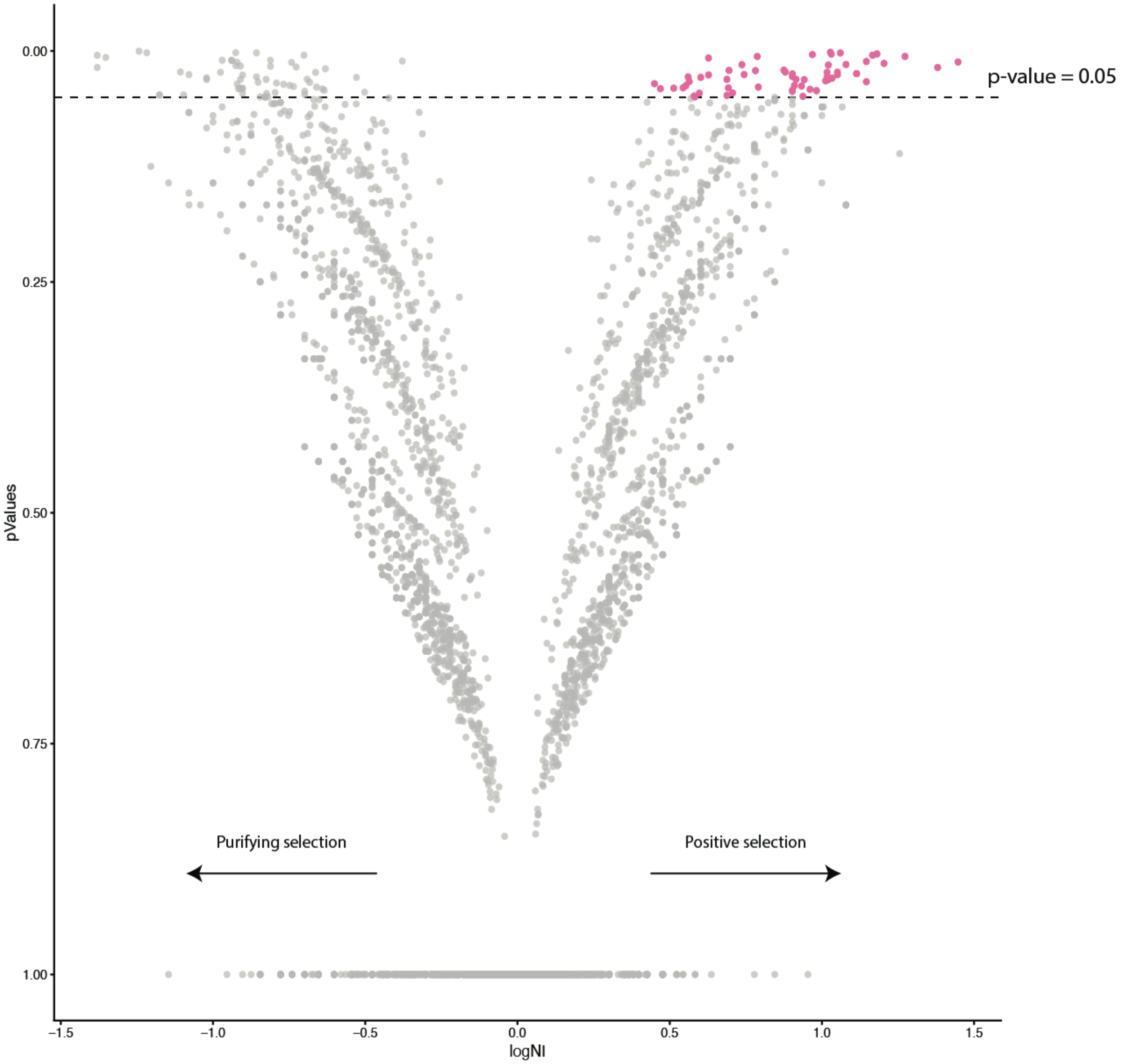


Figure S9. Genes that were used for a McDonald-Kreitman test: e.g., loci that had < 4 nonsynonymous mutations. We used a Fisher’s Exact test to determine significance. Loci with a p-value < 0.05 were considered significant. In addition, we use a log neutrality index (logNI) to determine directionality of selection. logNI > 1 indicated positive selection; logNI < 1 indicated purifying selection. 57 genes were candidates for positive selection and are pink.

Figure S10. Graphics Interchange Format (GIF) of *DACT2* predicted protein structures between *Crotalus pyrrhus* (beige) and *C. tigris* (blue). See Table S7 for RMSD values.

### *<u>ABCA5</u>*

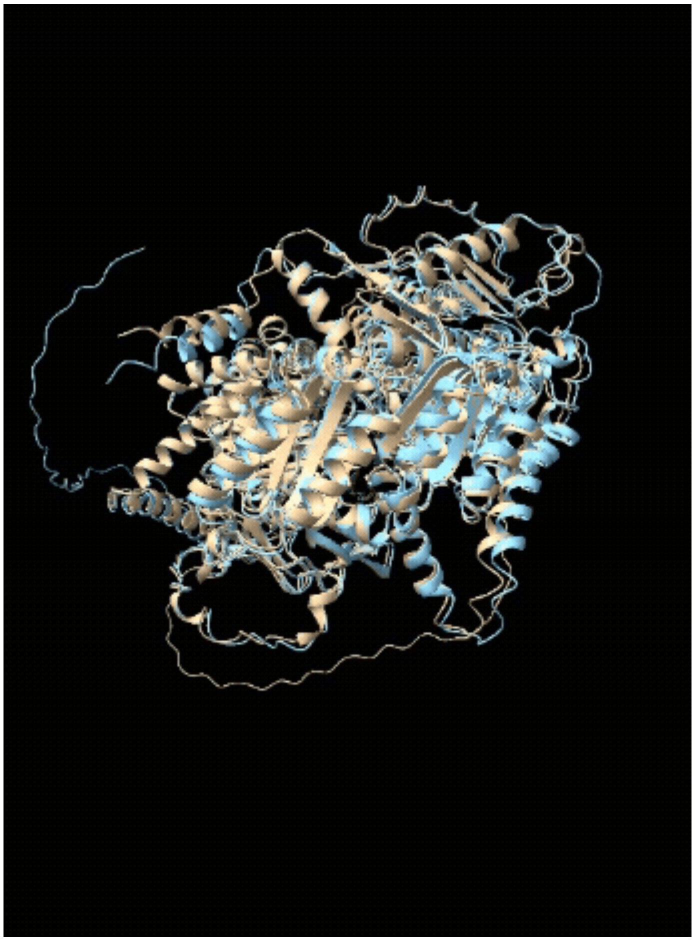

### *<u>ABCA8</u>*

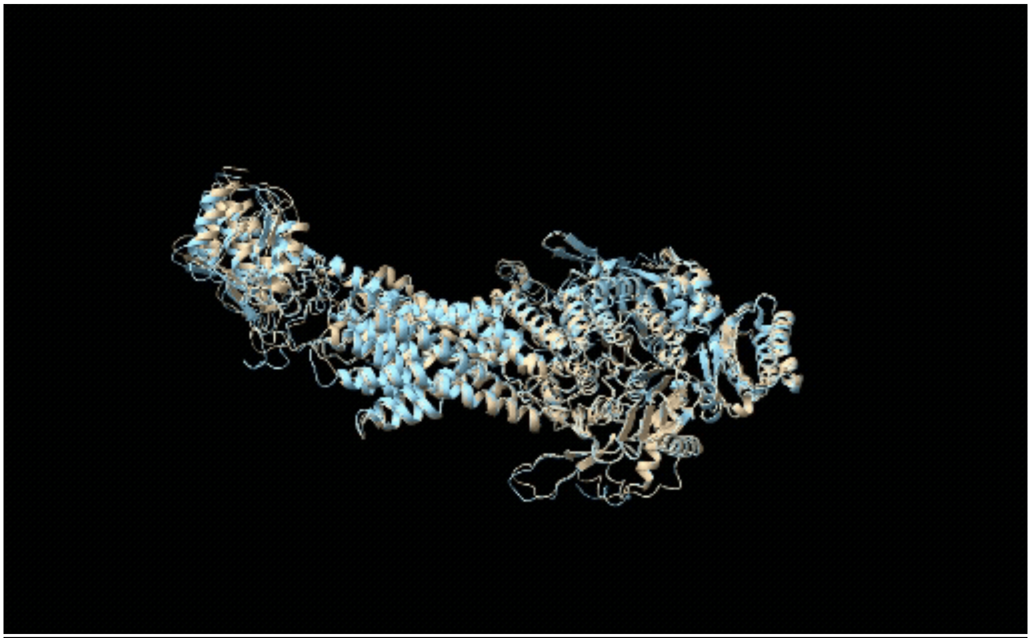

### *ADAMTS4*

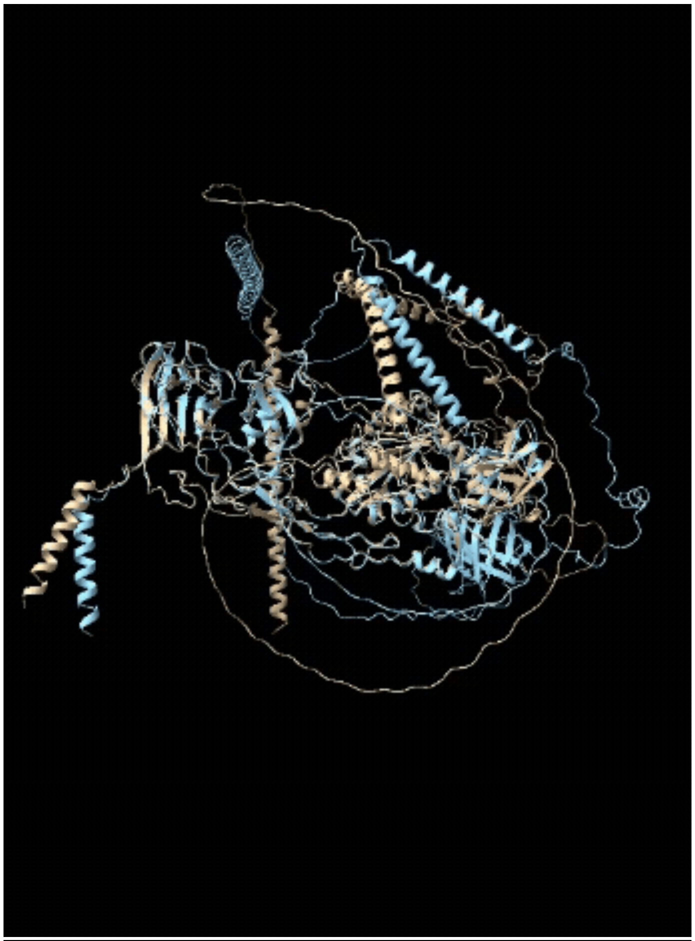

### *ARHGAP30*

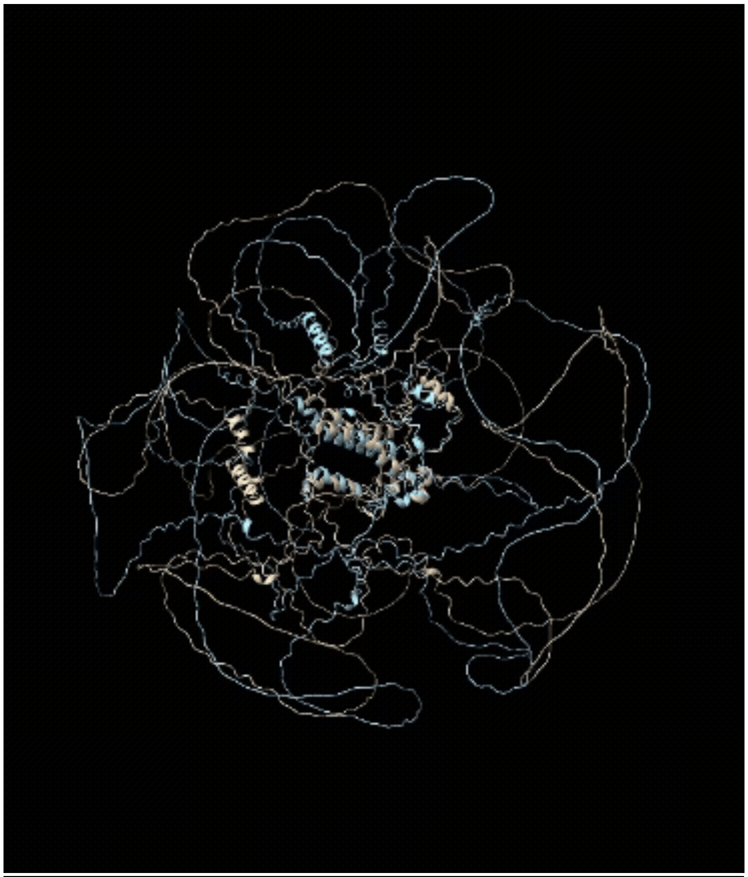

*ASIC1*

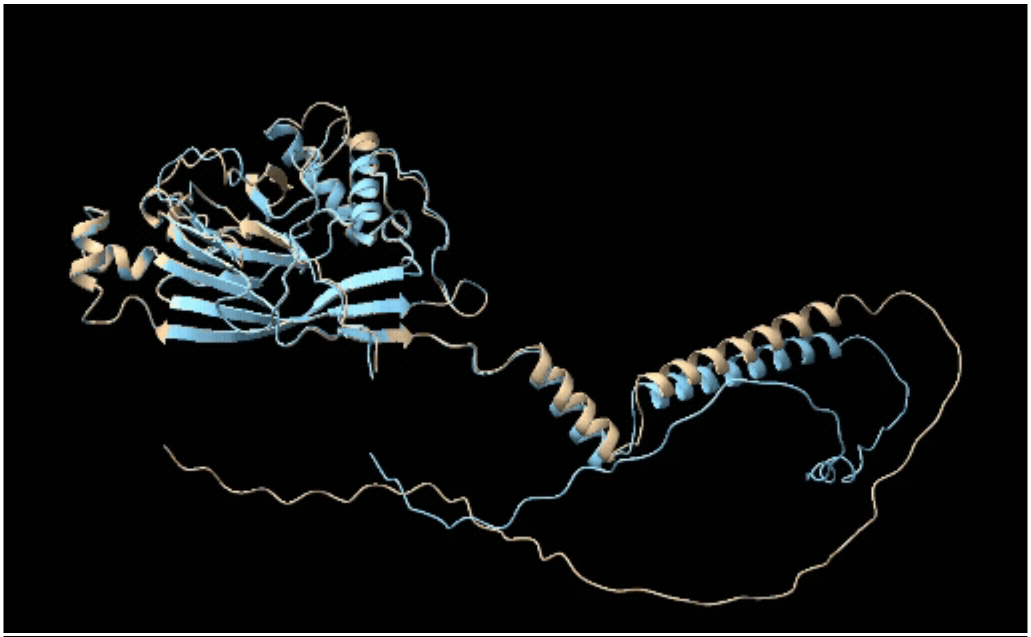

*C11ORF42*

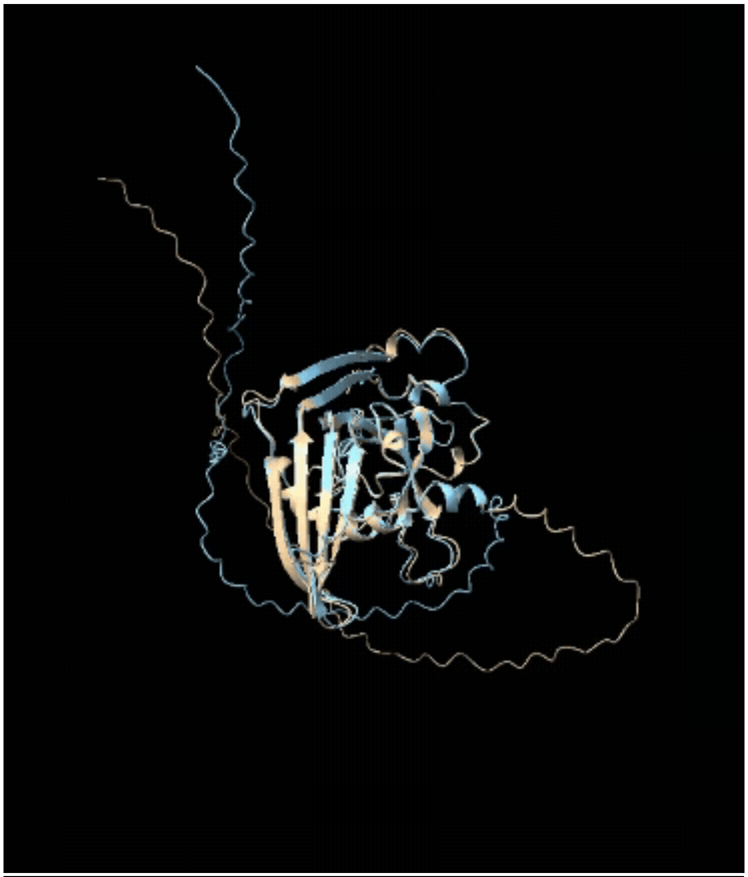

*CD4*

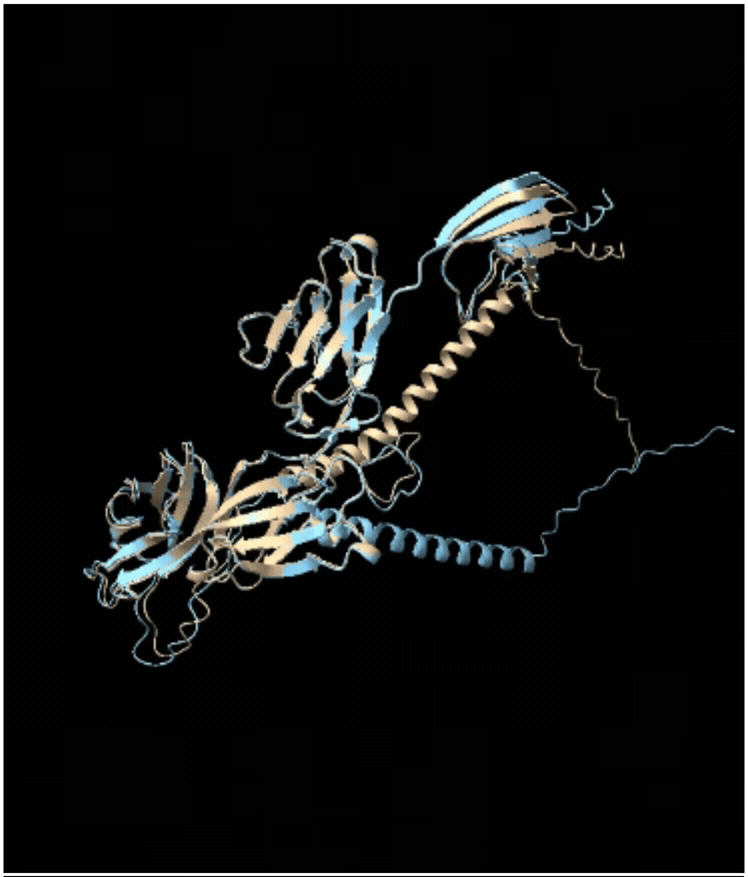

*CFB*

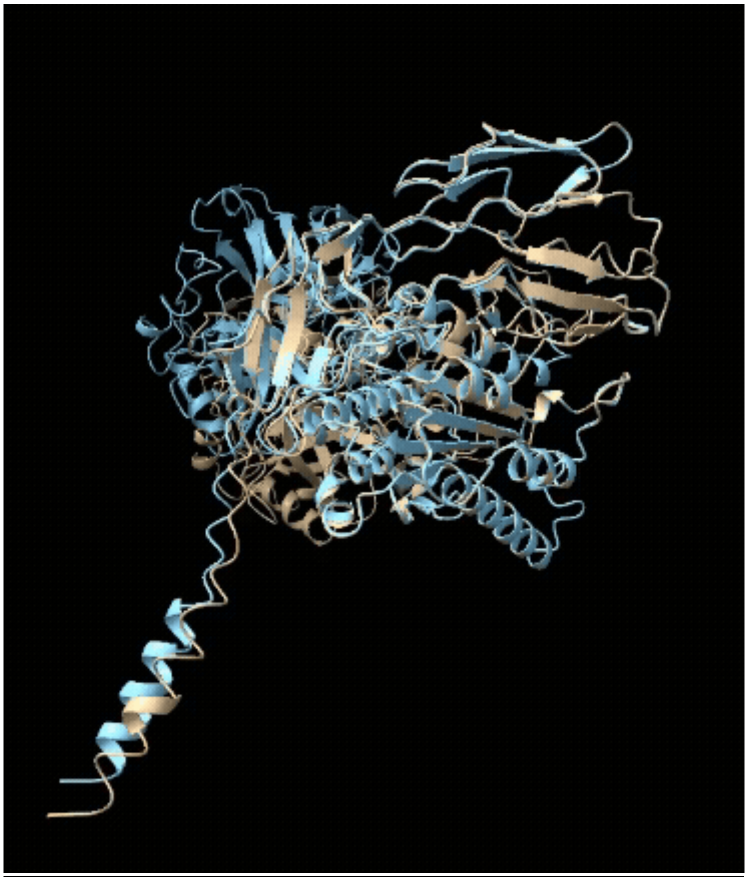

*CHD9*

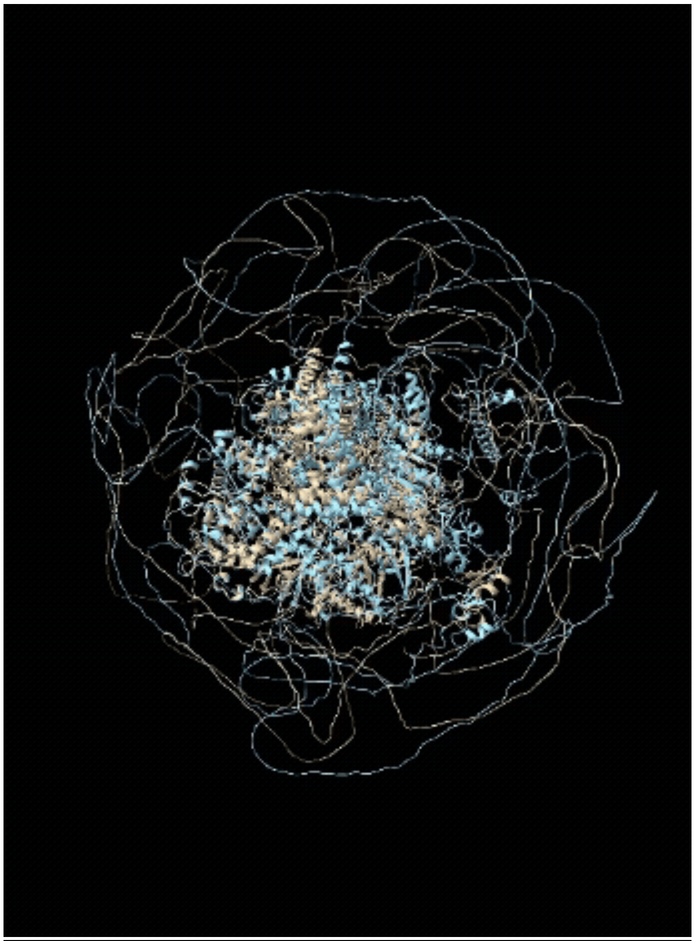

*CHM*

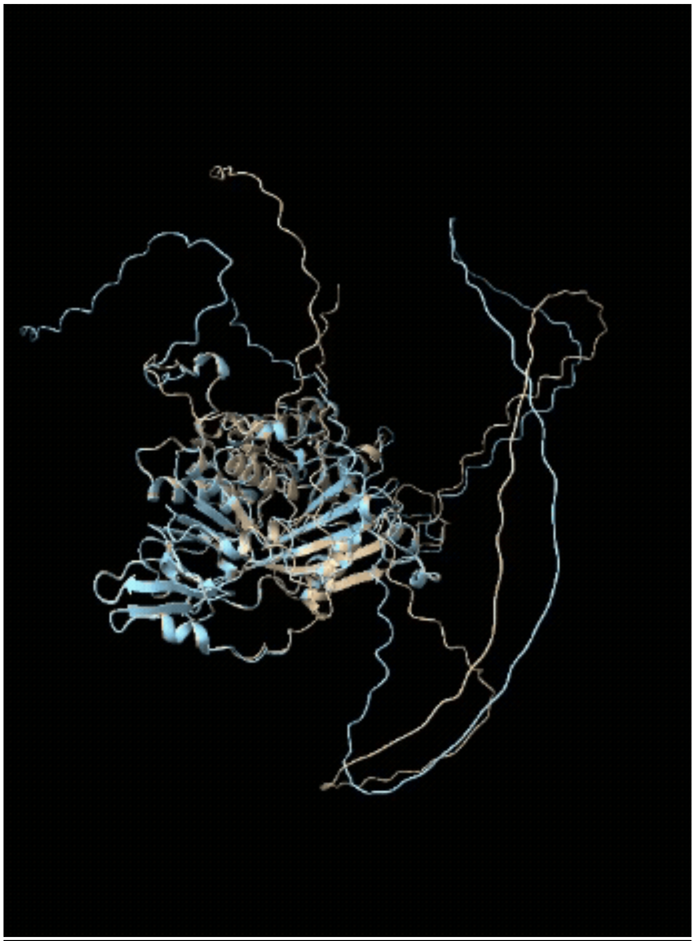

*COL7A1*

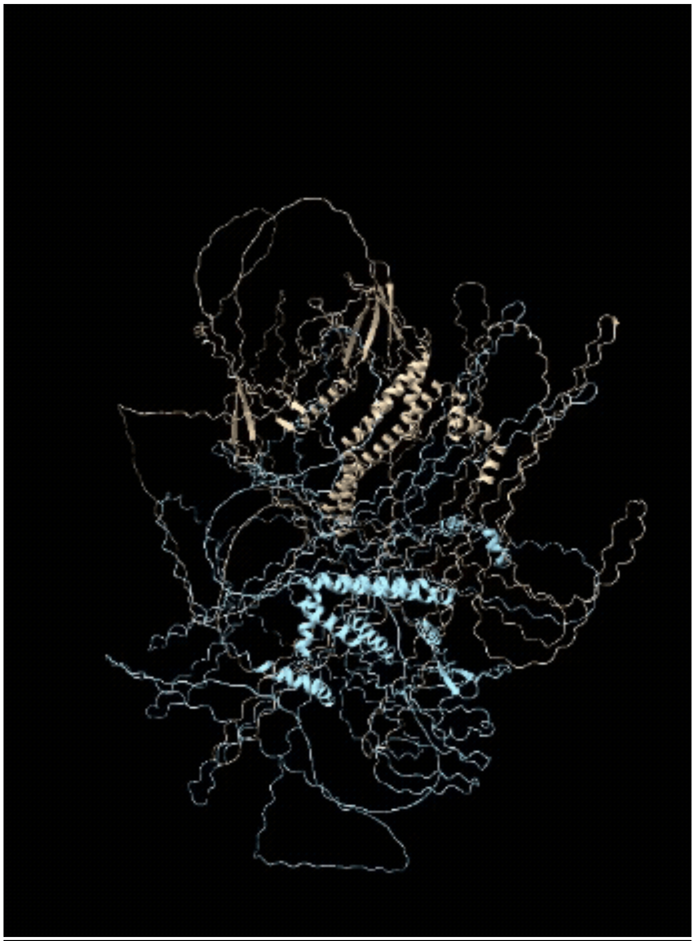

*CRYBA2*

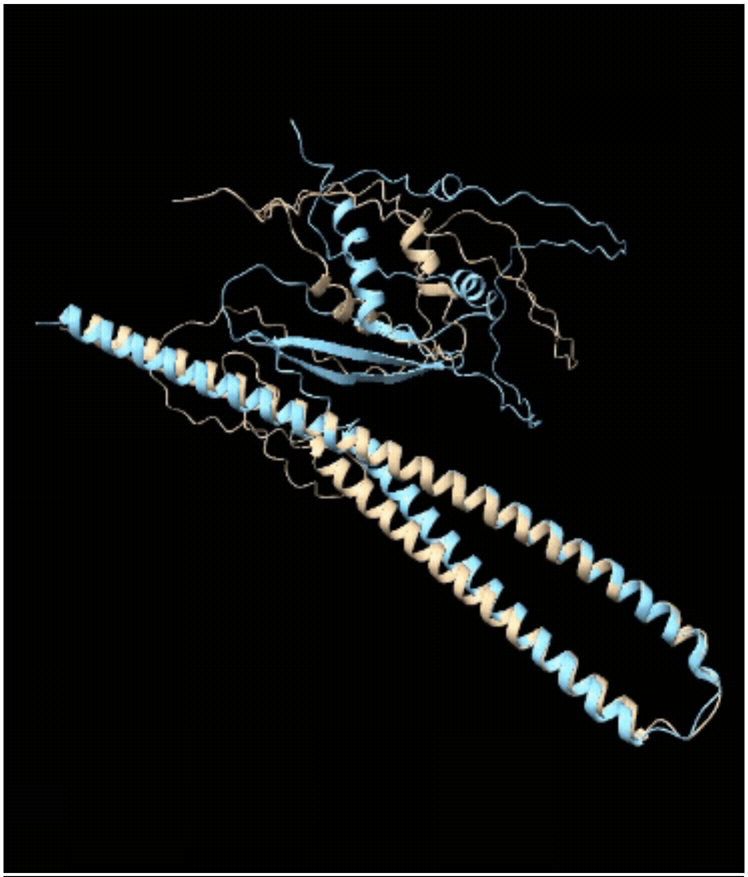

*<u>DACT2</u>*

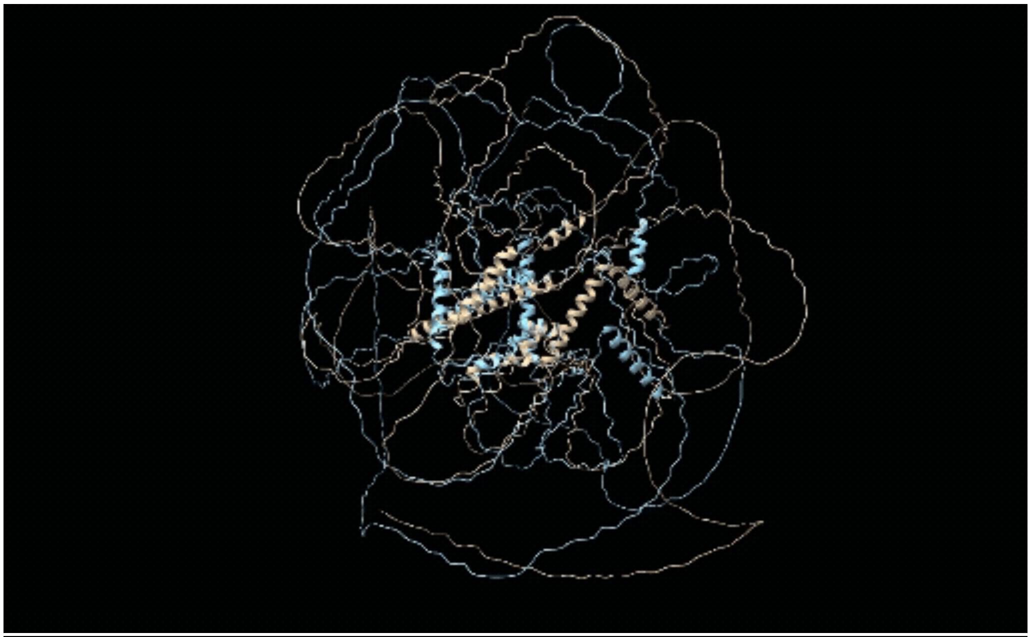

*<u>DDX58</u>*

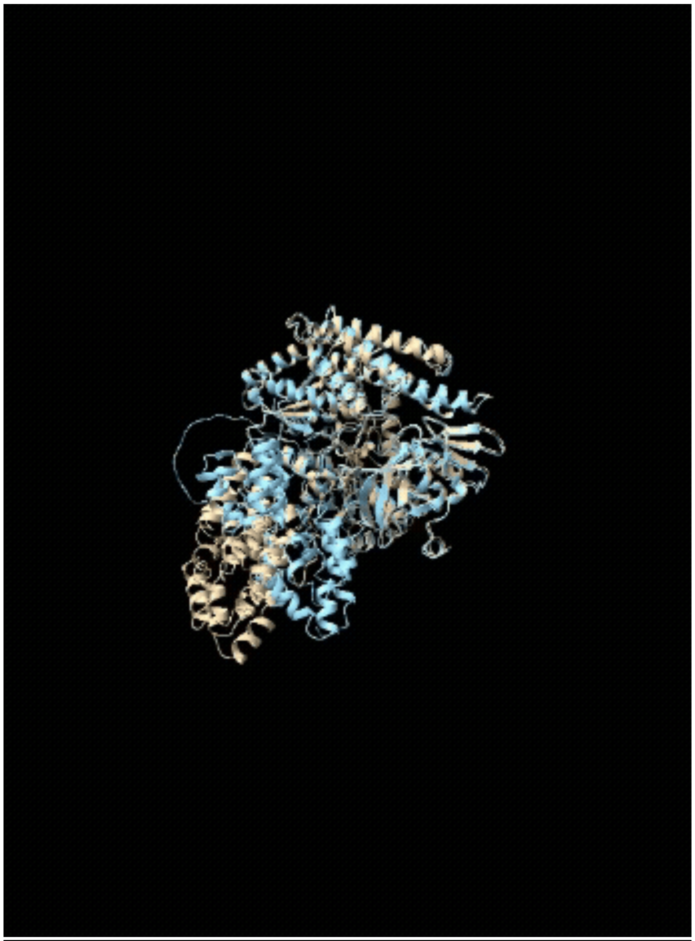

*DMXL2*

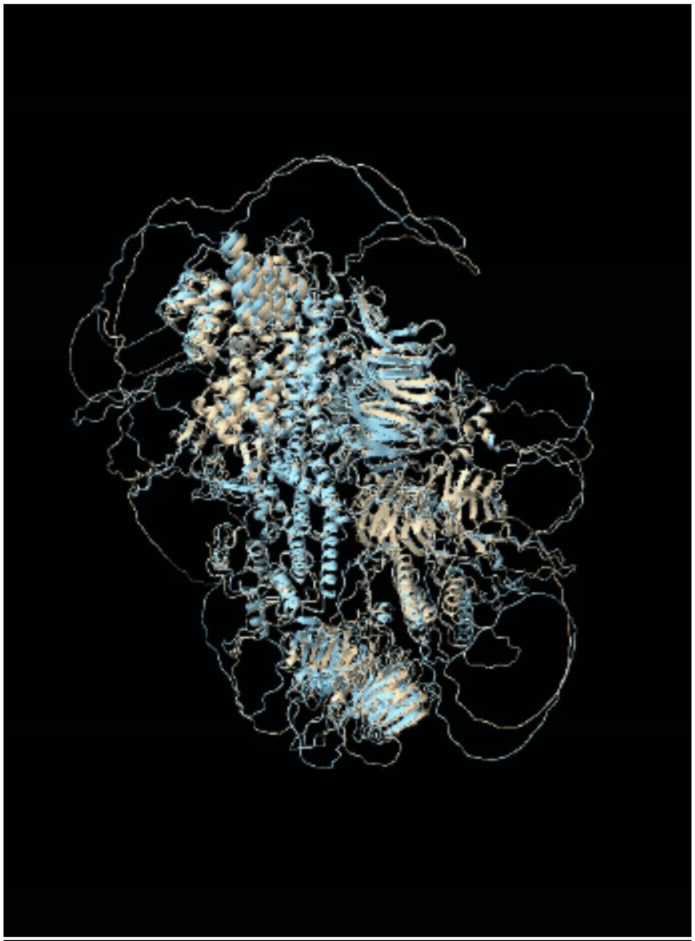

*DOCK3*

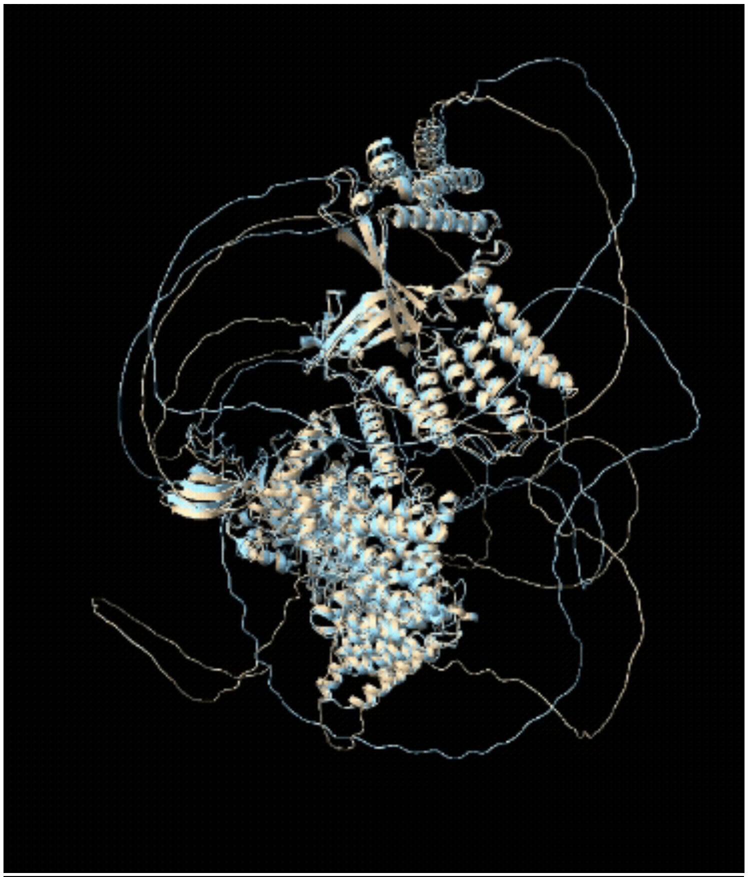

*DUOX2*

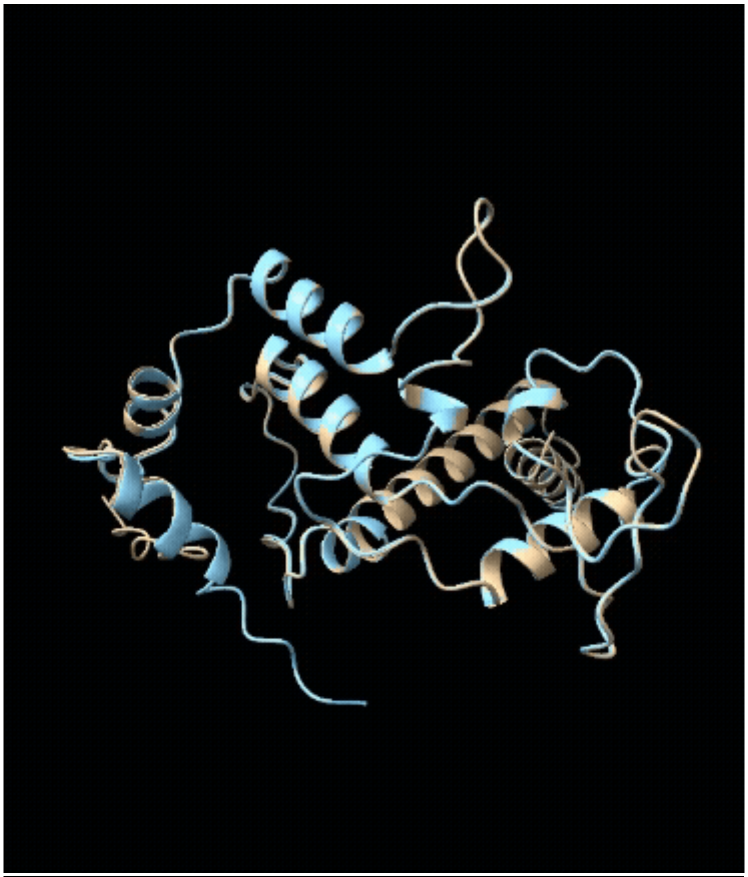

*EFCAB5*

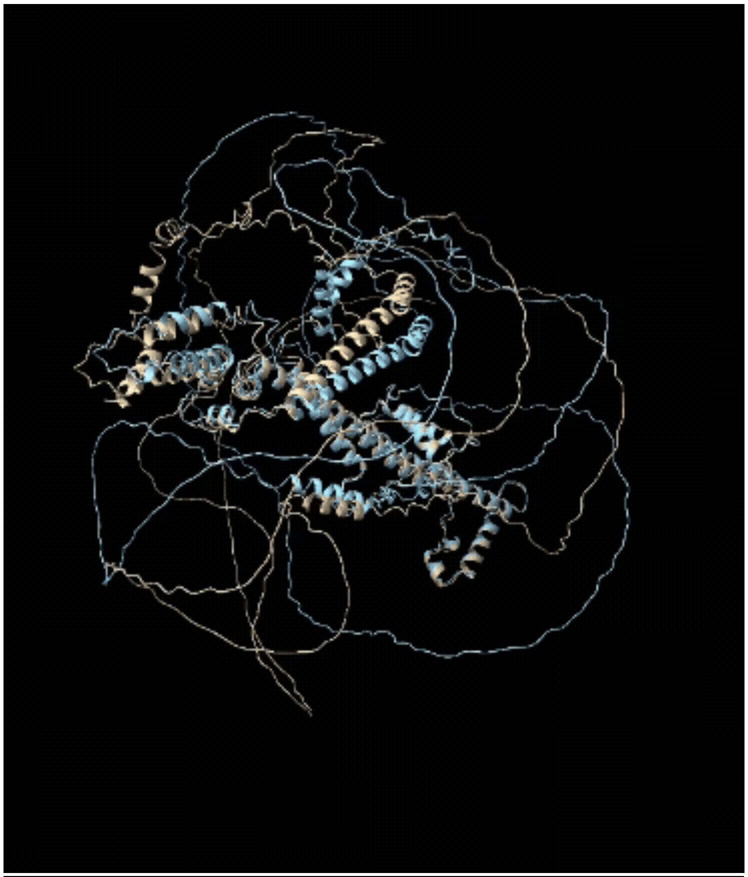

*<u>FBN3</u>*

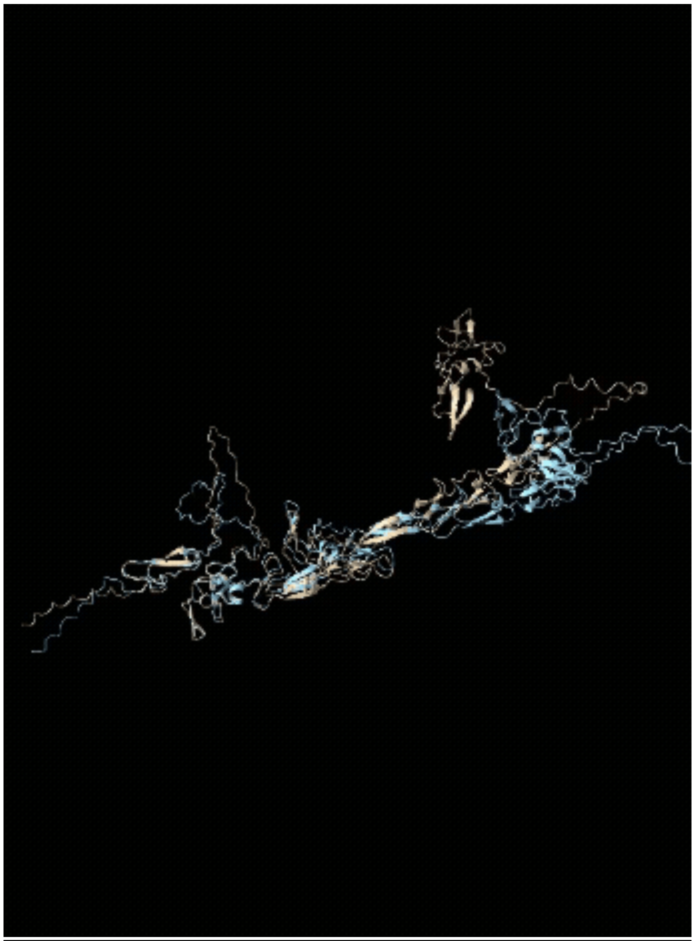

*FBXO46*

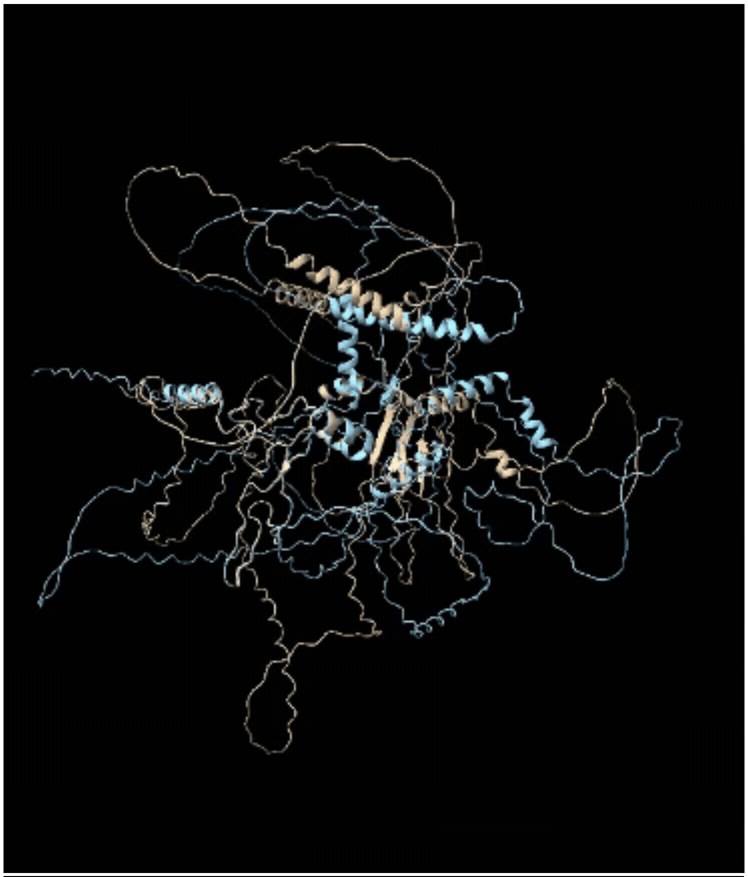

*HERC3*

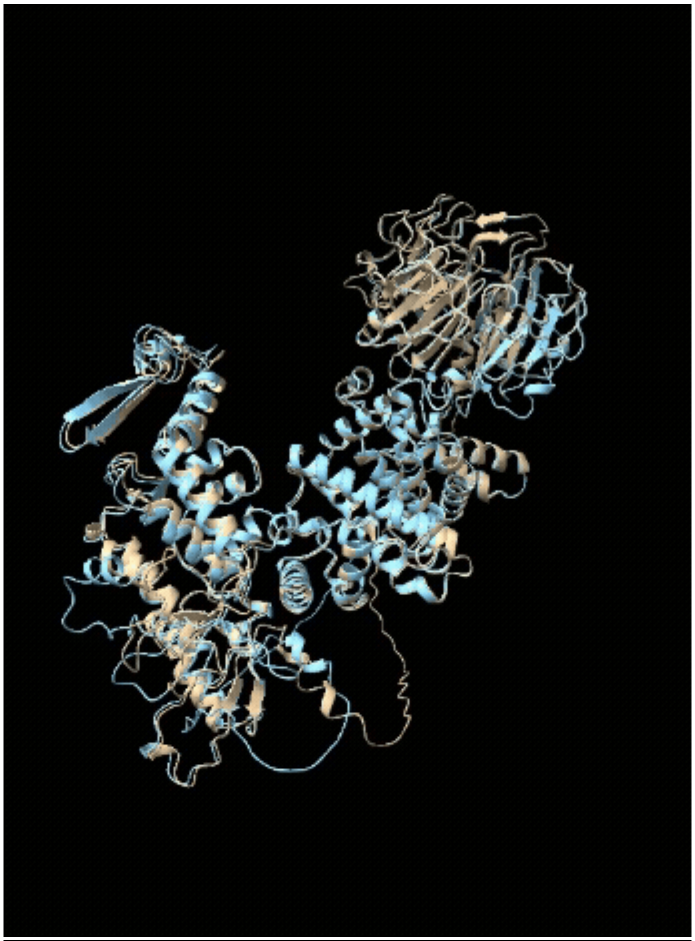

*HS3ST2*

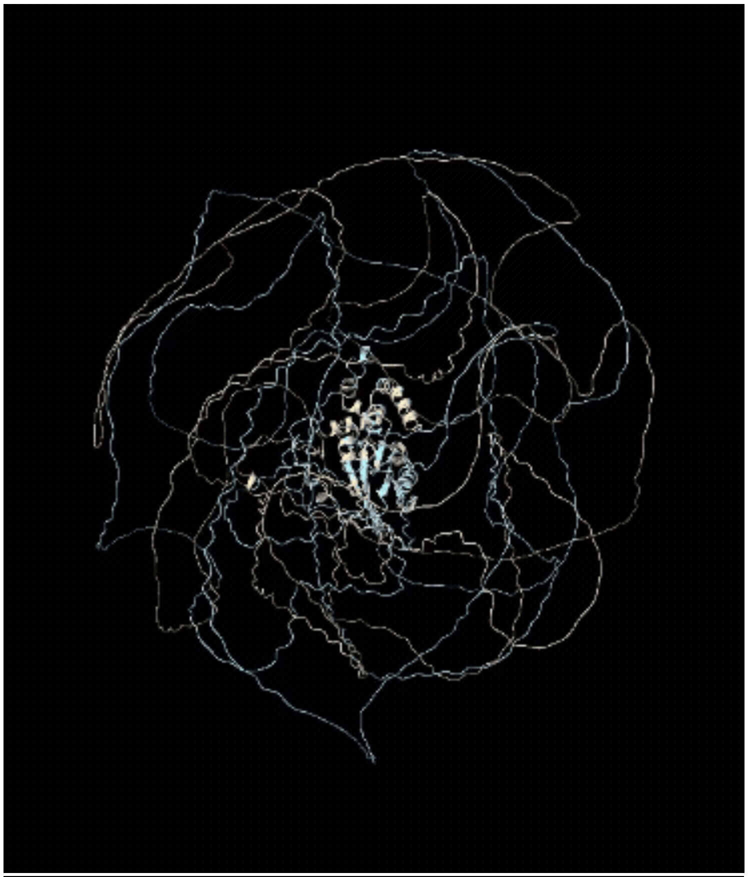

*IFT81*

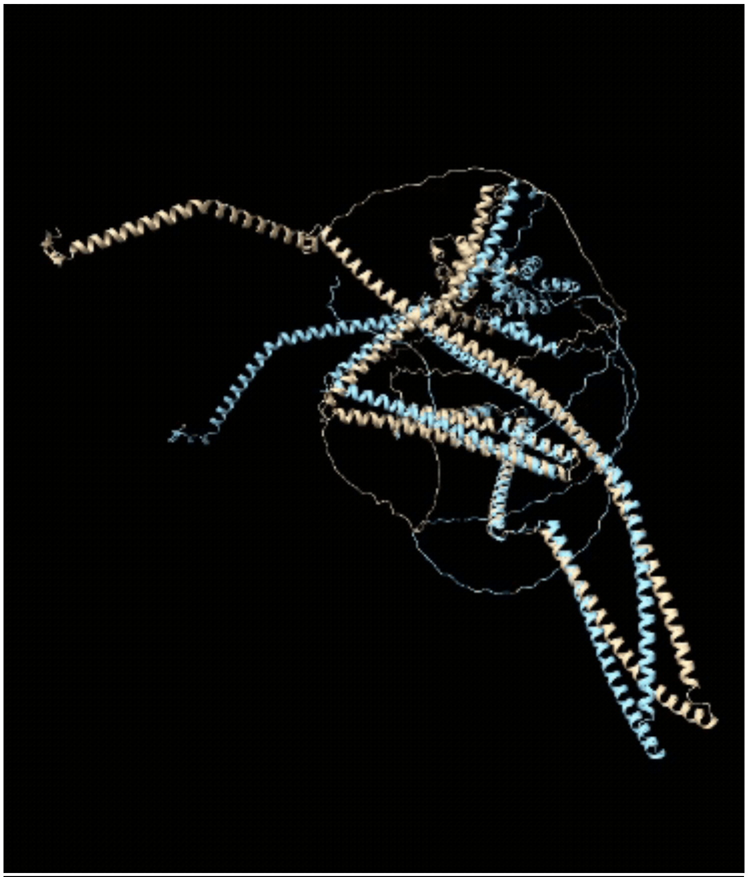

*<u>KLC2</u>*

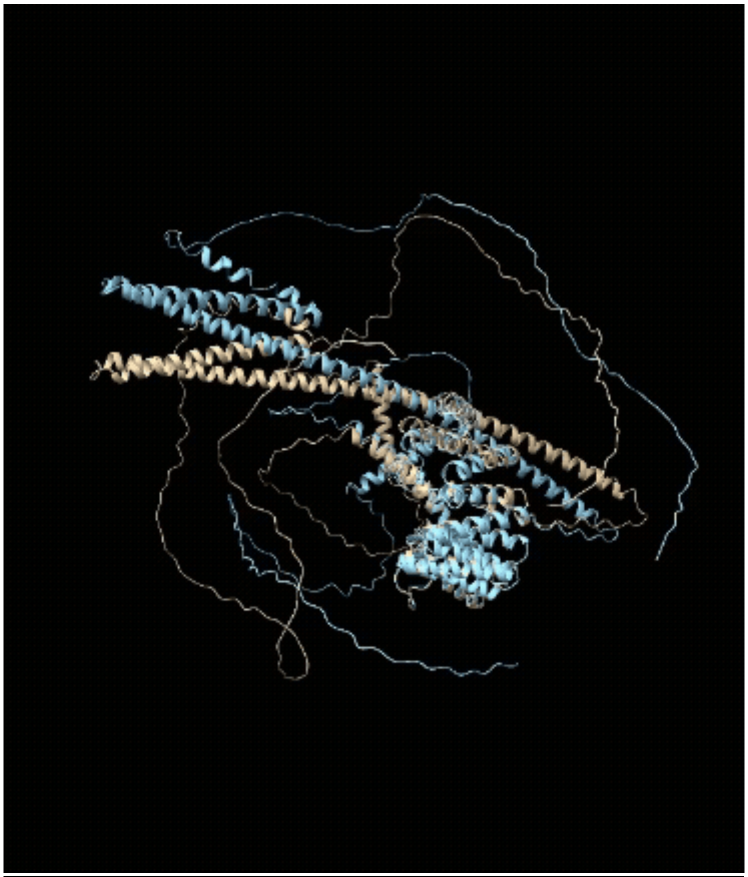

<u>*METTL22*</u>

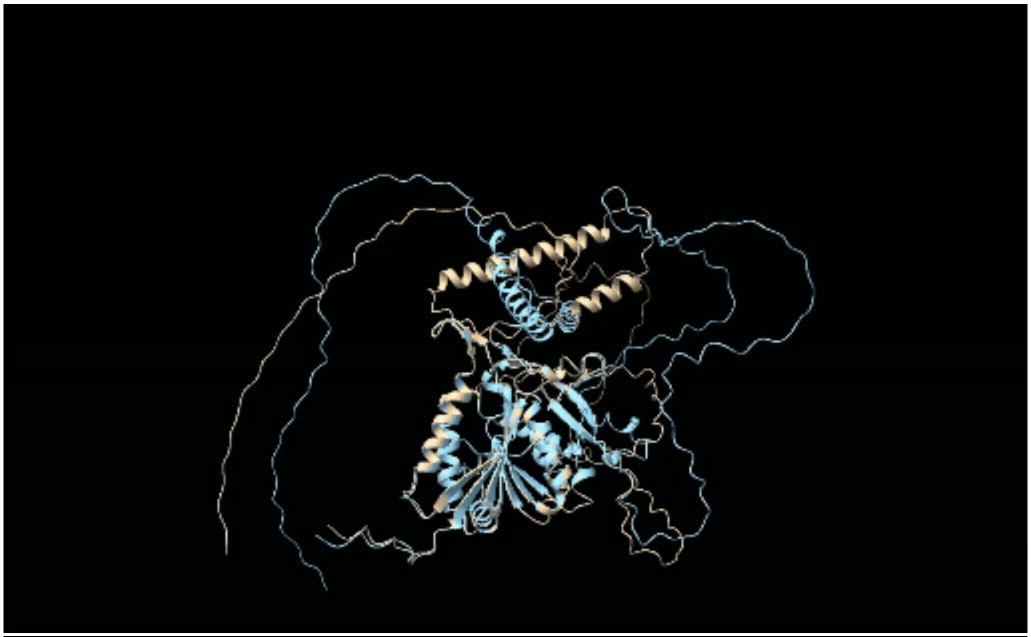

<u>*MYO5A*</u>

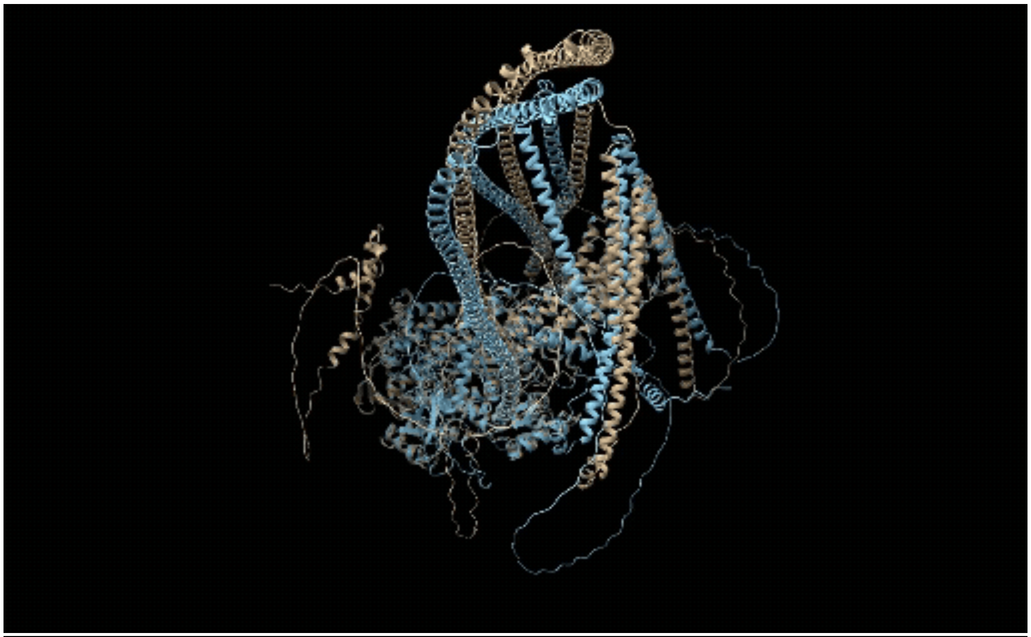

*MYO5C*

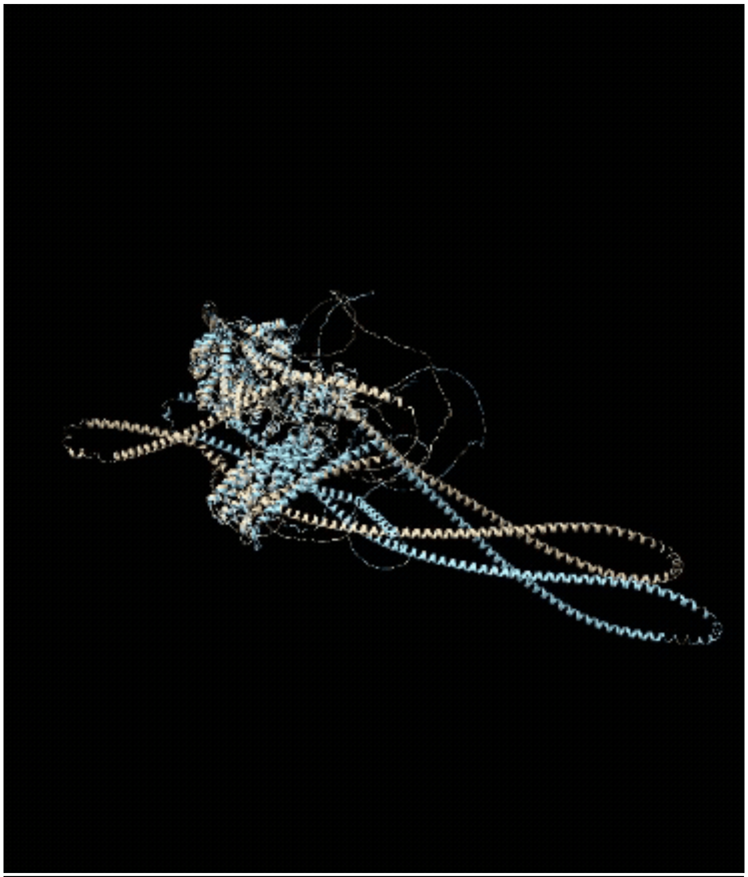

*NCOR1*

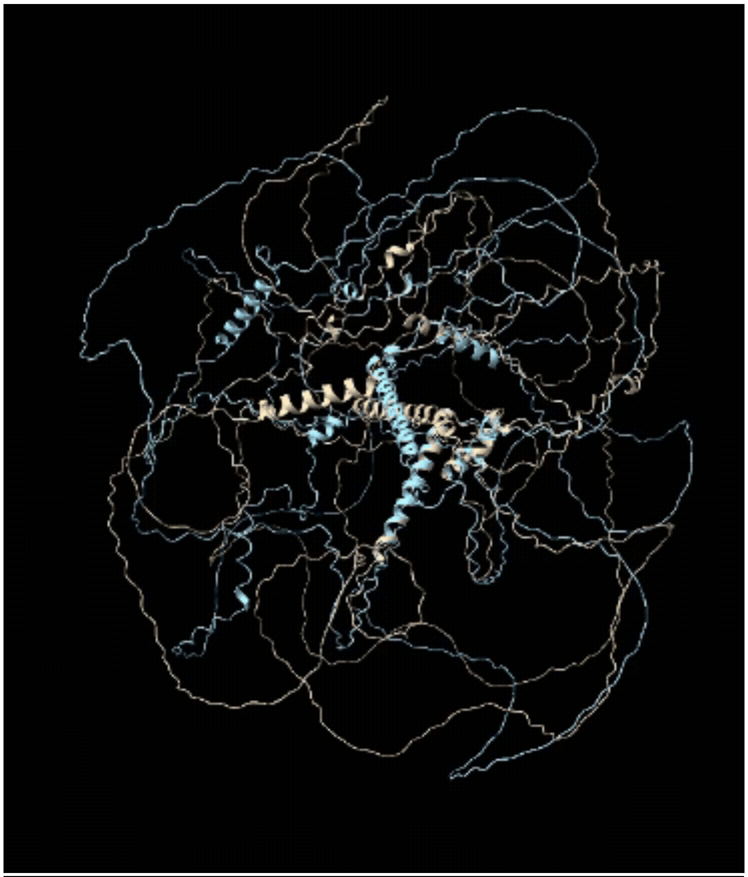

***NOTCH1***

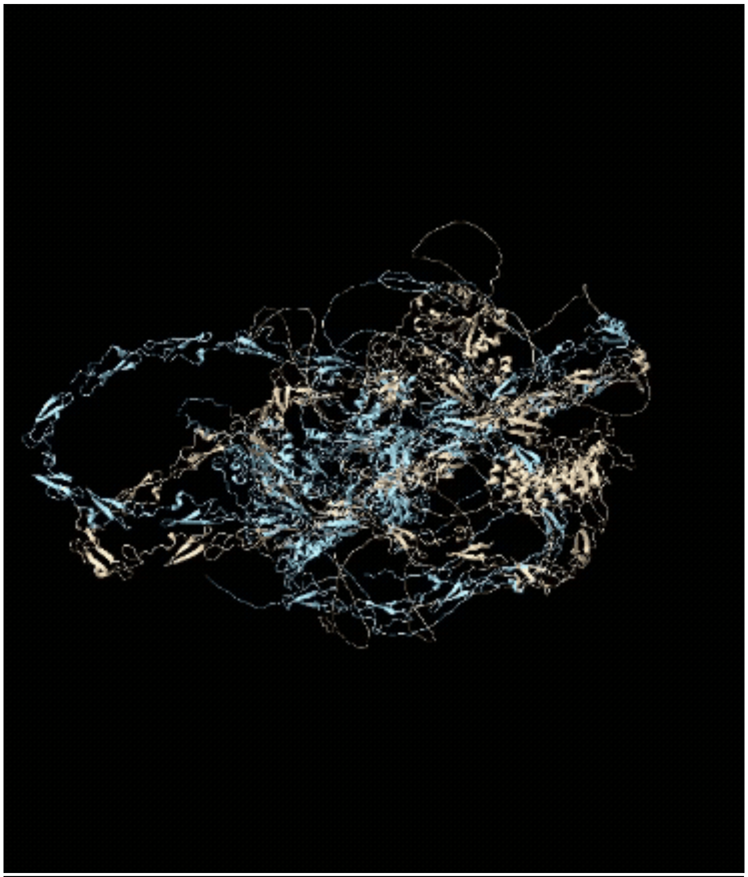

*OR-108-CHRM1*

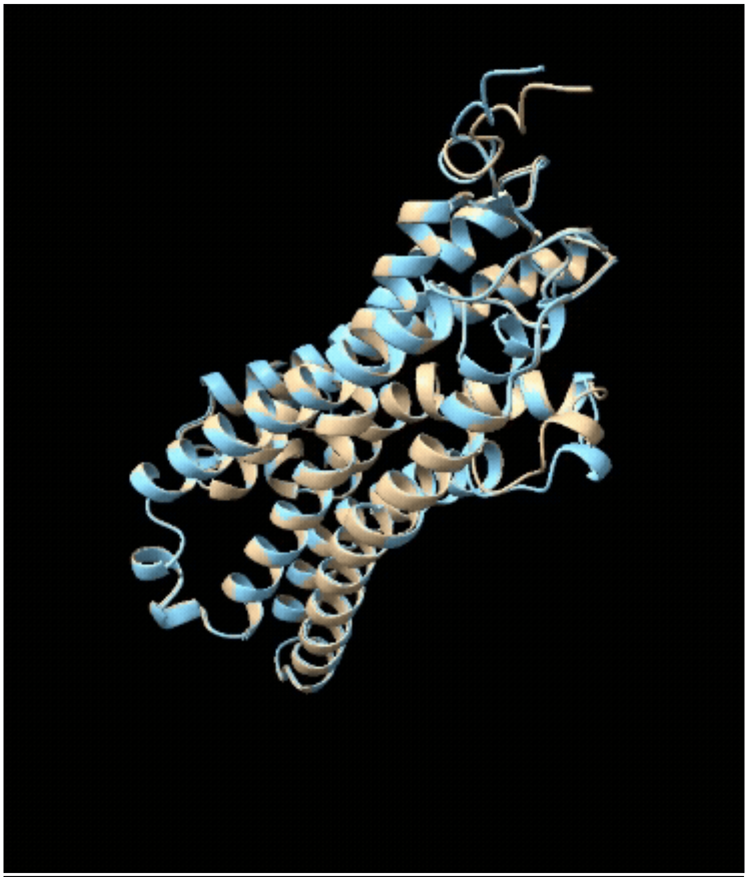

*OR-114-CHRM6*

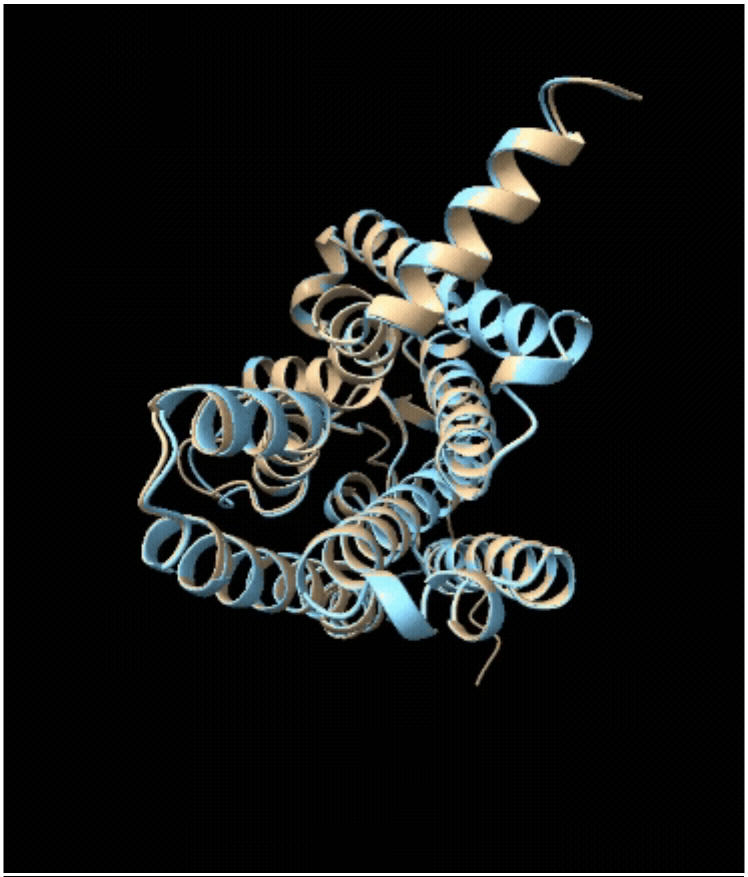

*PCDH8*

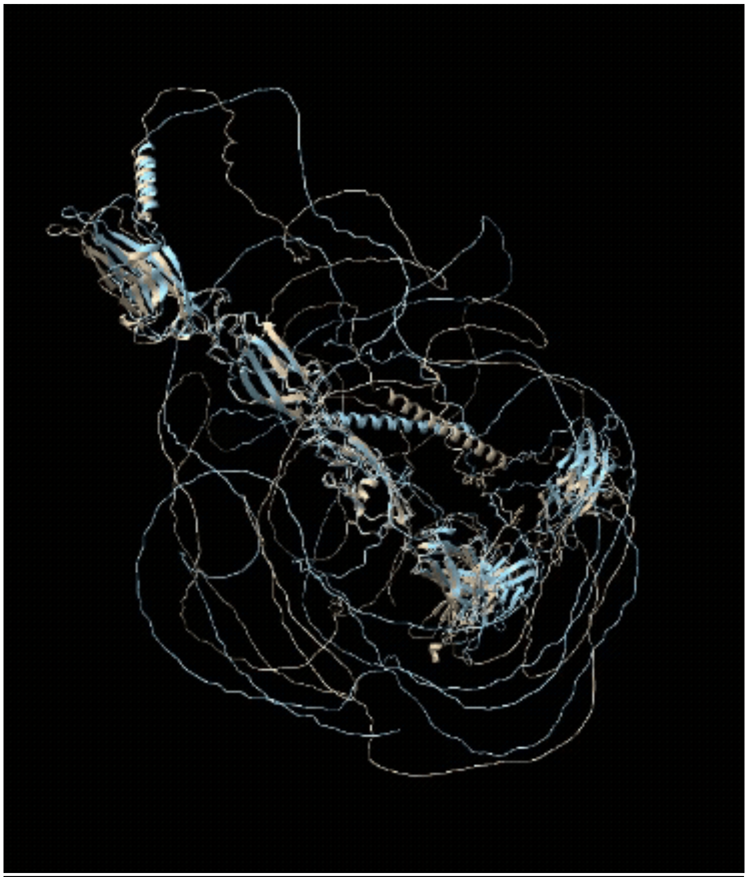

*PPIL6*

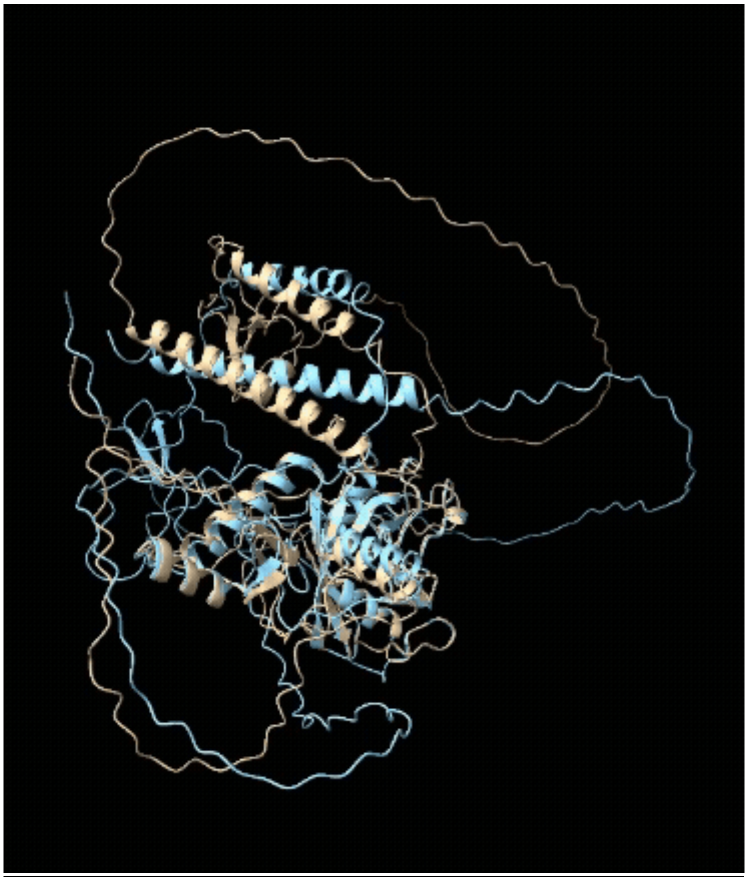

*PTCD1*

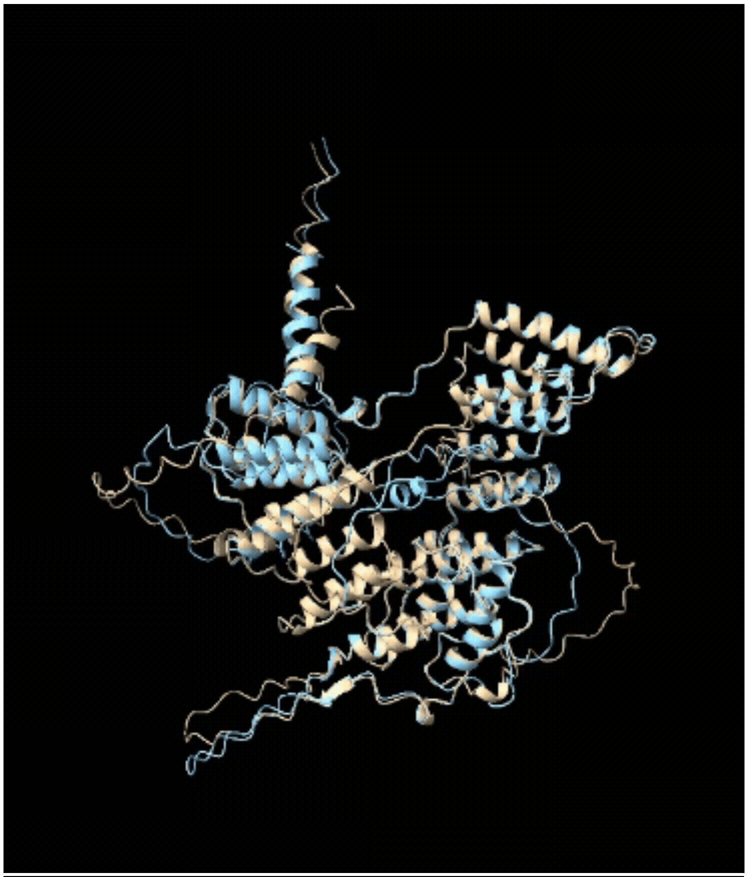

*RBCK1*

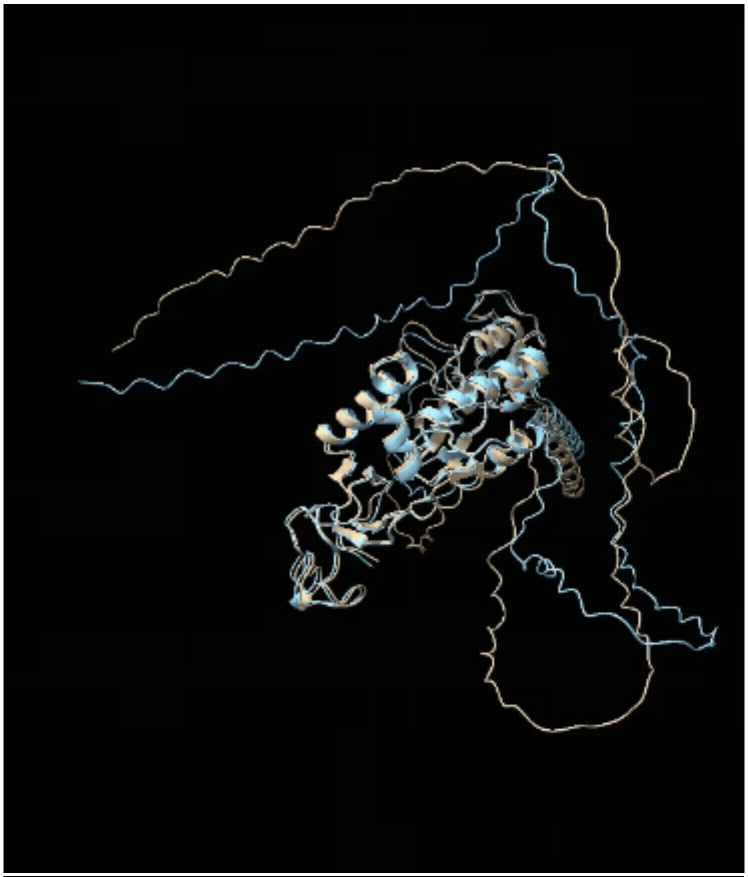

*RC3H2*

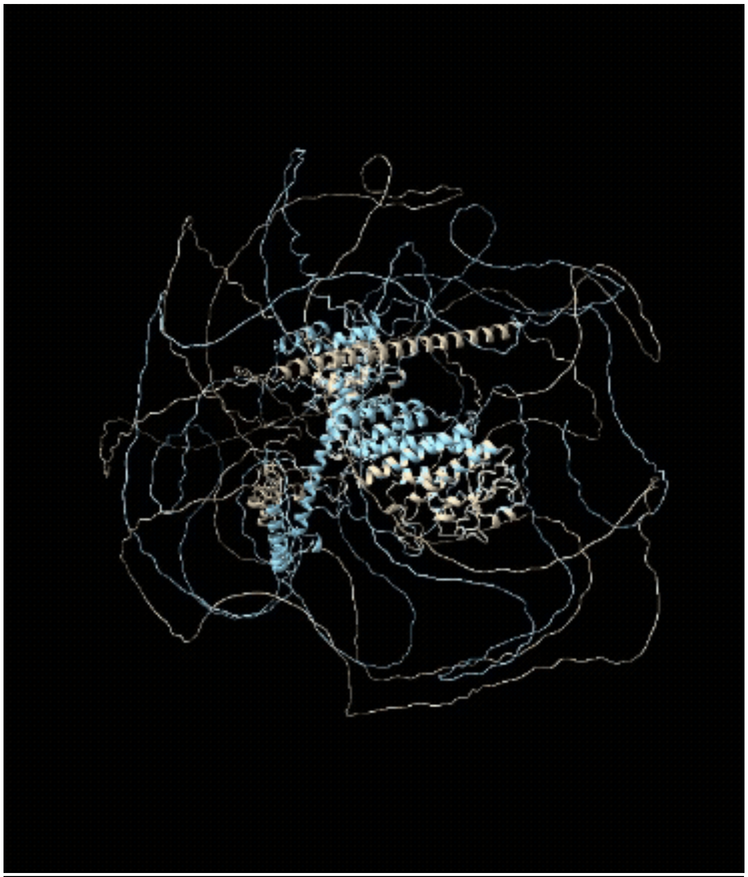

*SCNN1D*

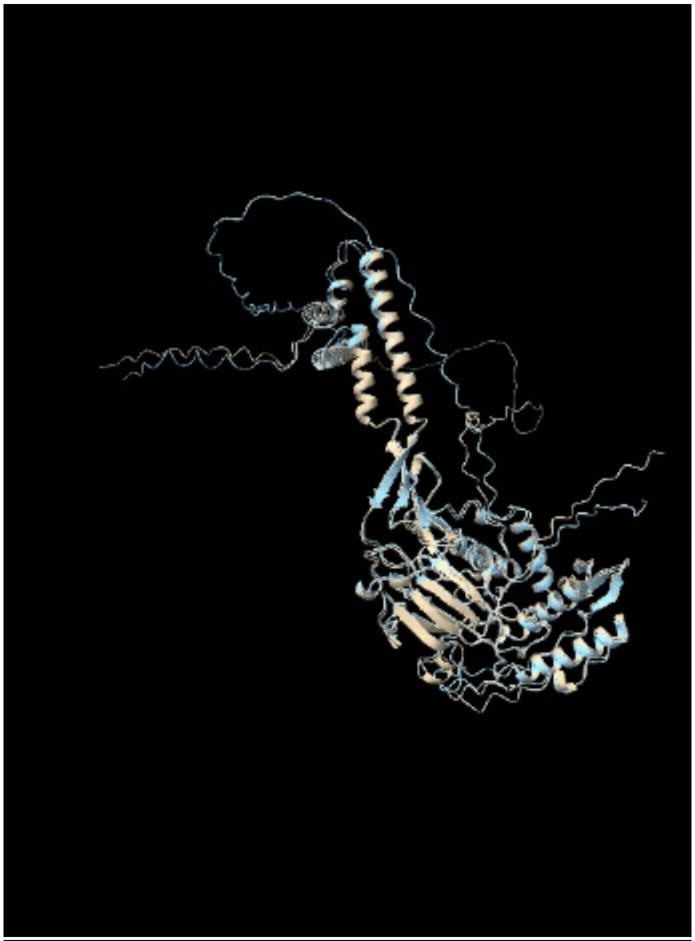

*SERPING1*

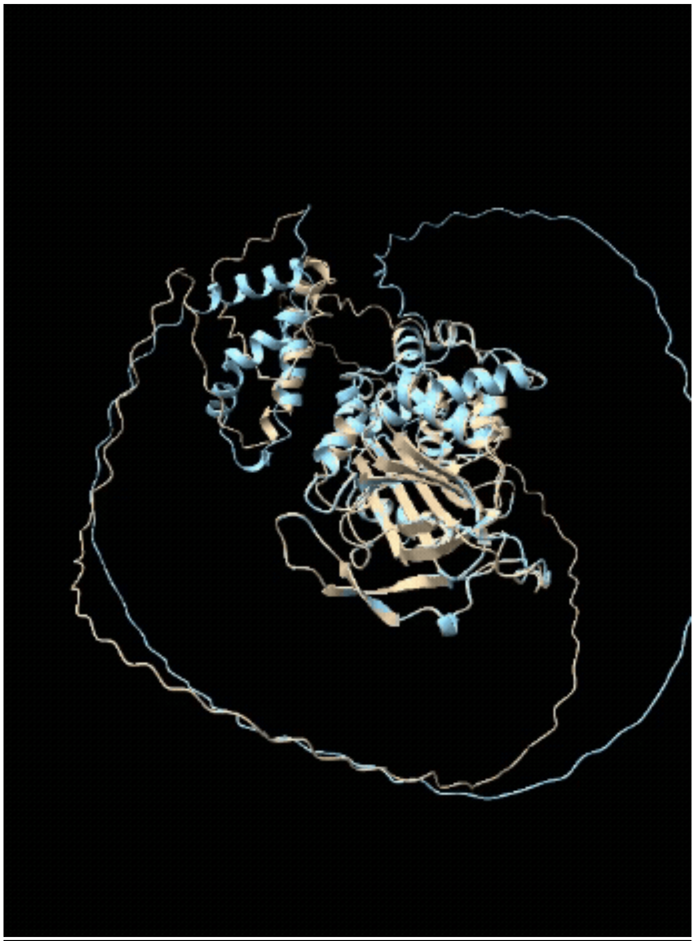

*SLC24A5*

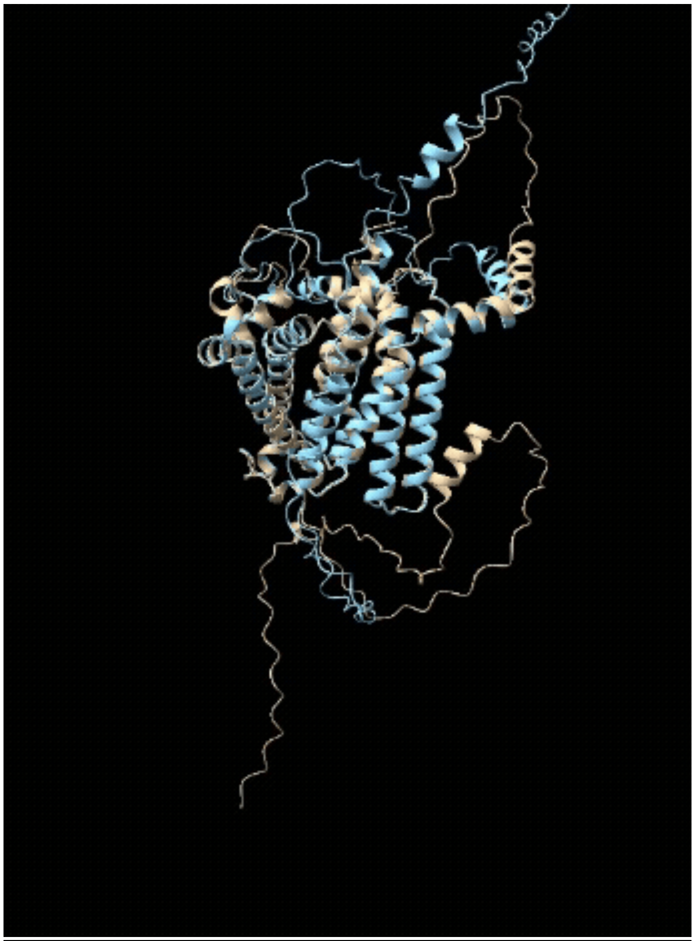

*<u>SPAG17</u>*

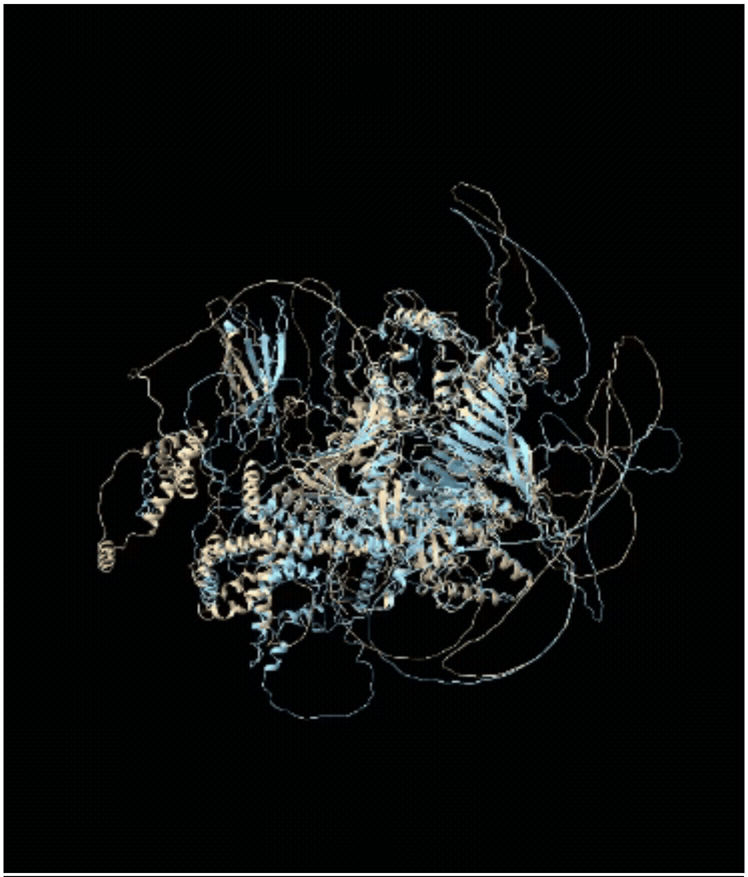

*CCDC73*

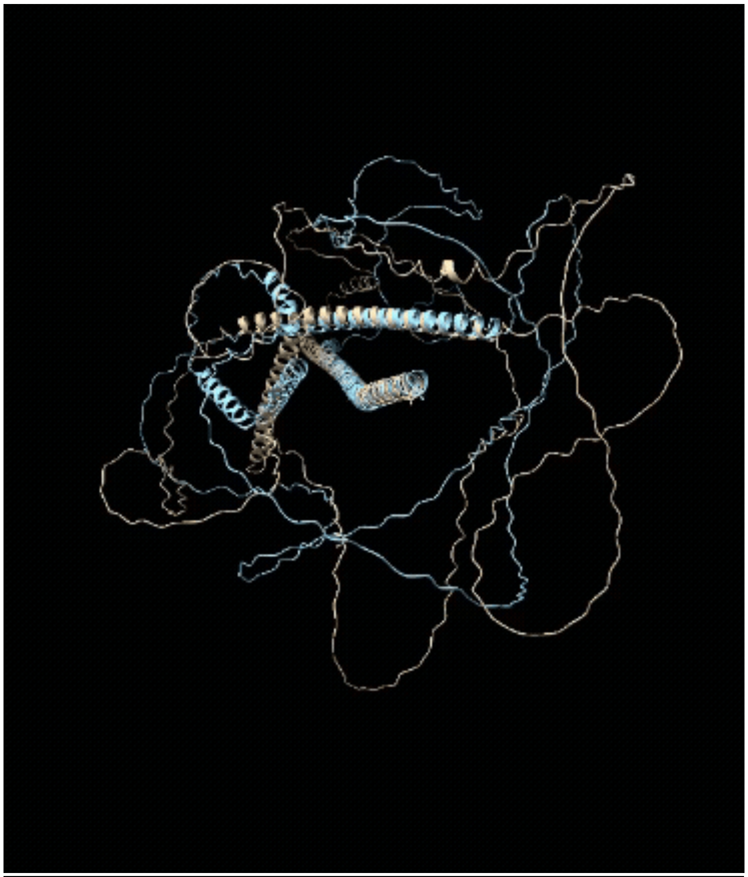

*E4F1*

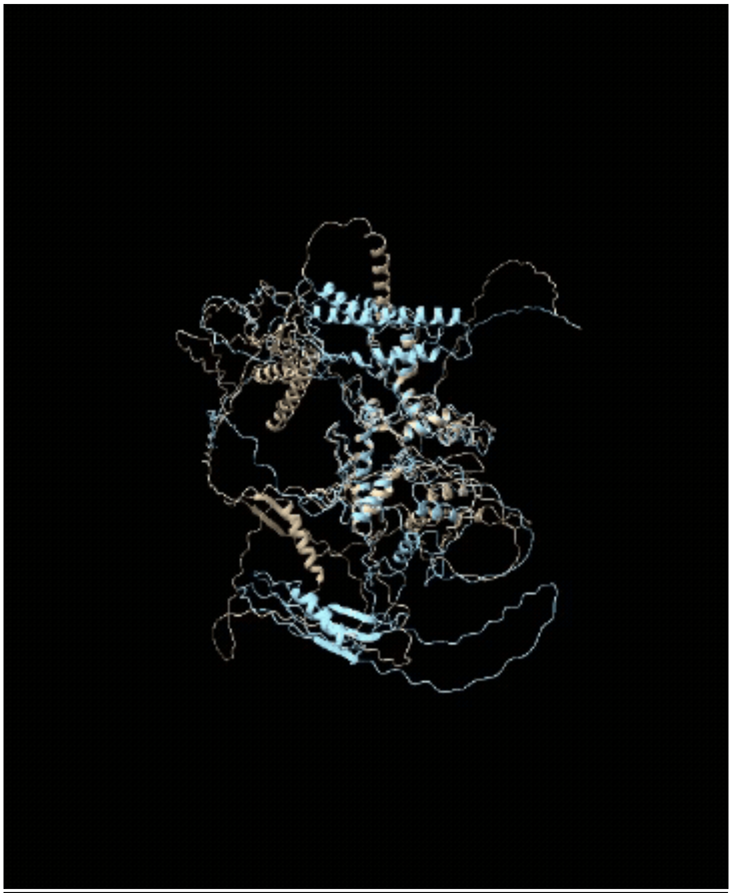

*FOXM1*

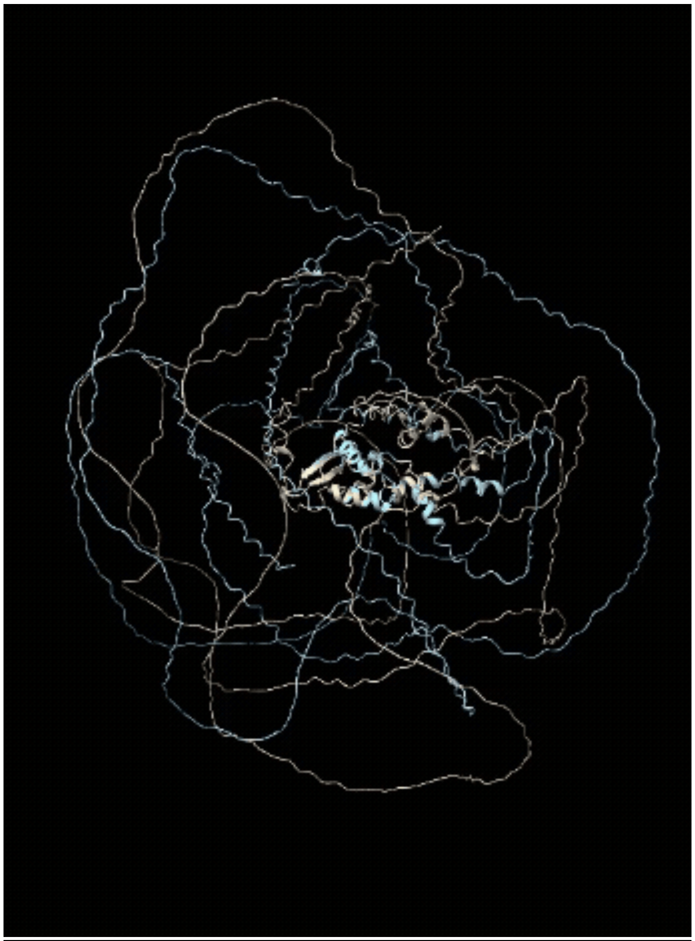

*ZBTB48*

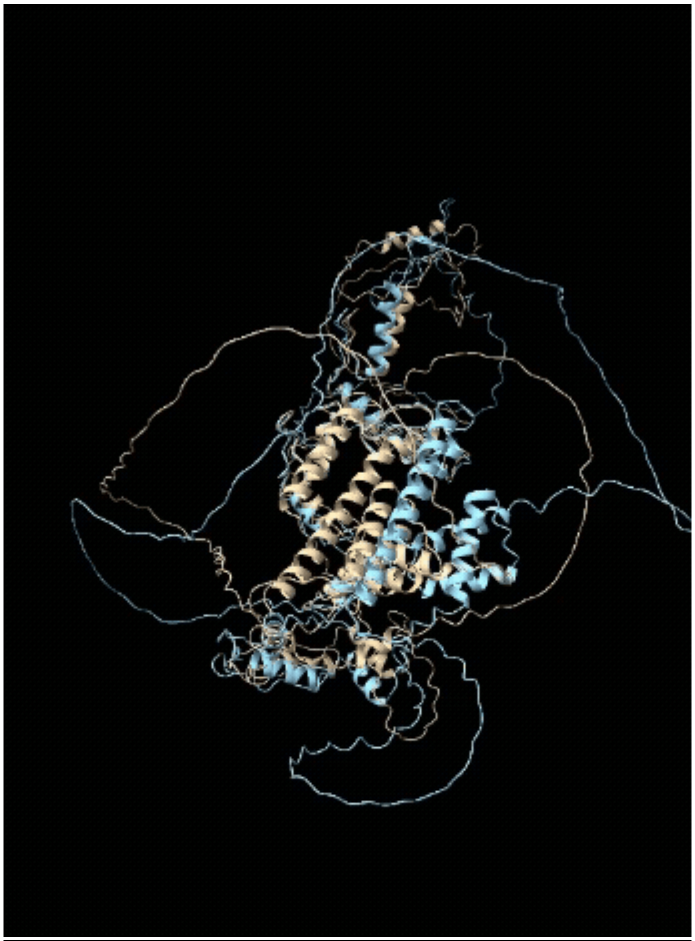

*TNFRSF1B*

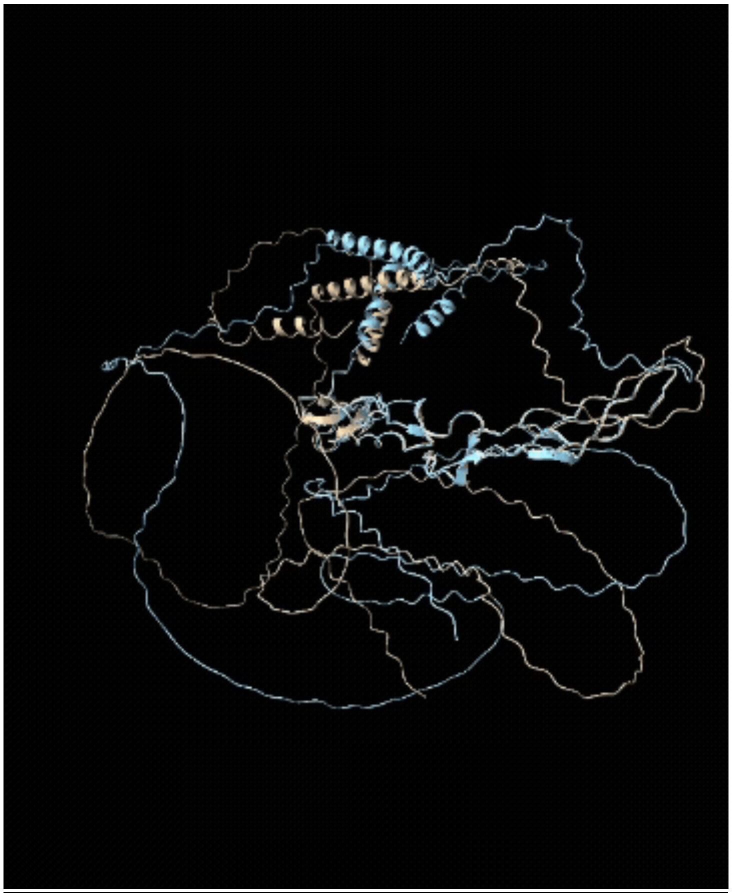

*TUT1*

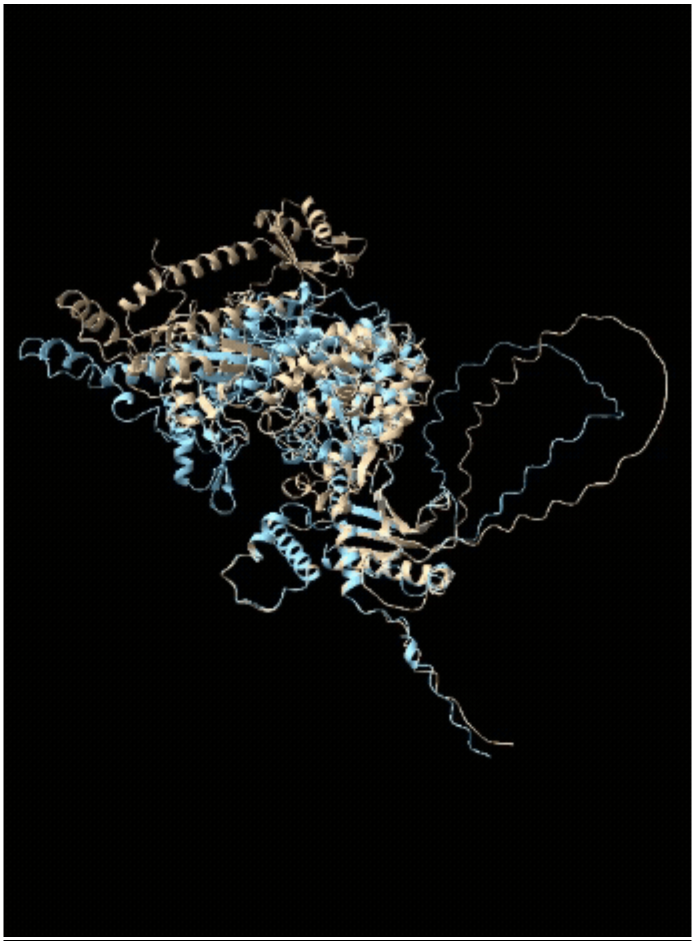

*ULK2*

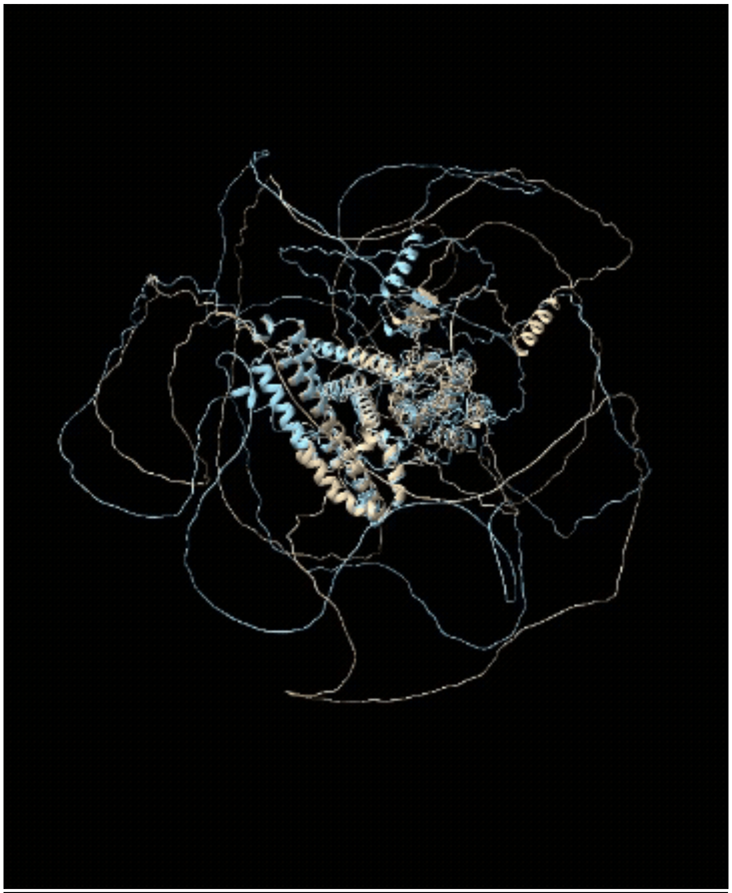

*VARS*

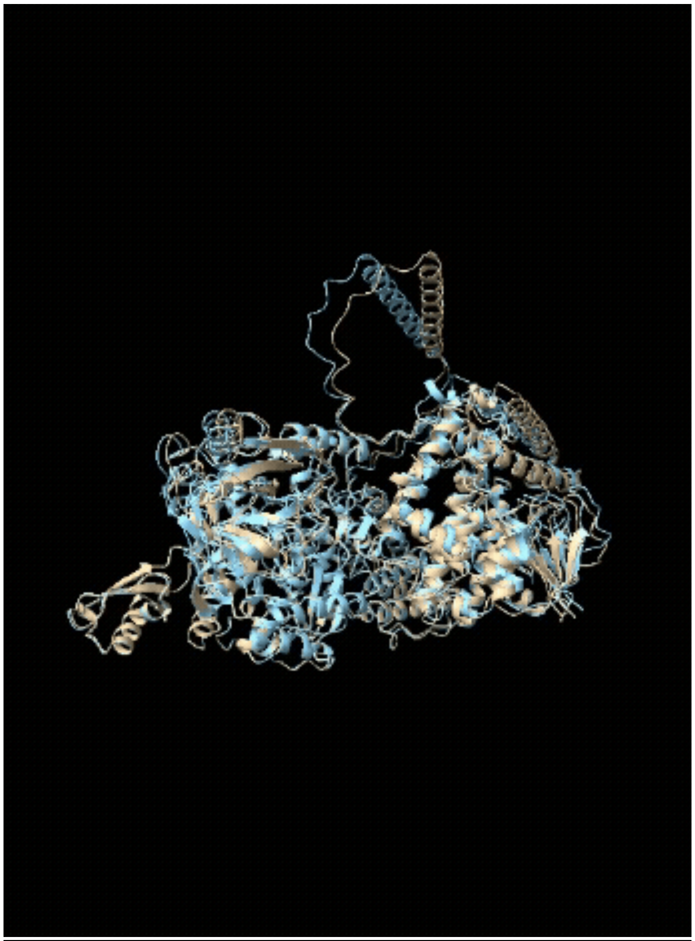

*VWA3A*

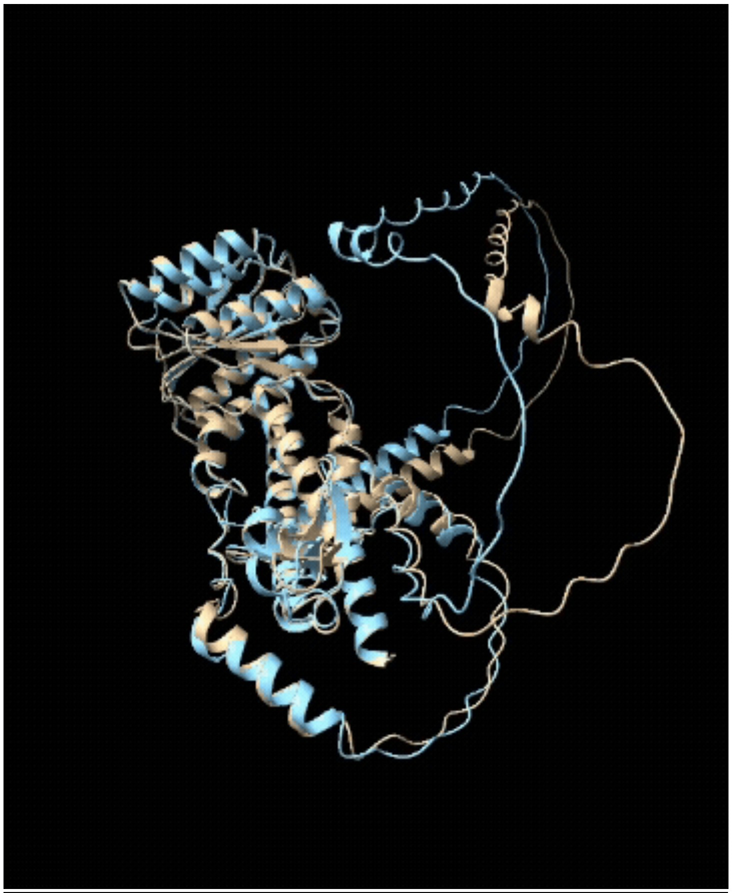

*VWA8*

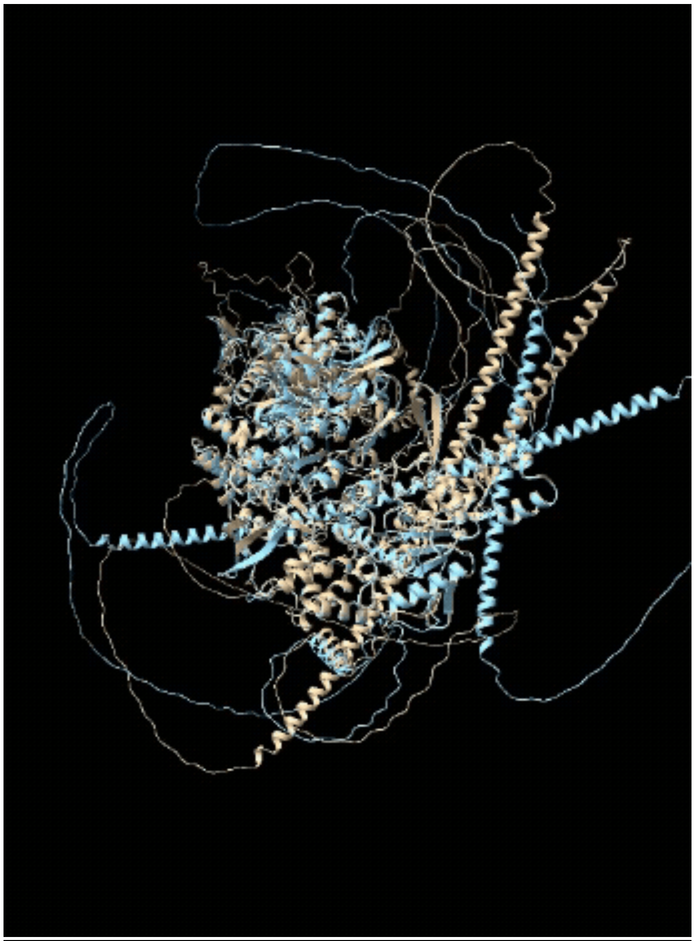

*ZSC9*

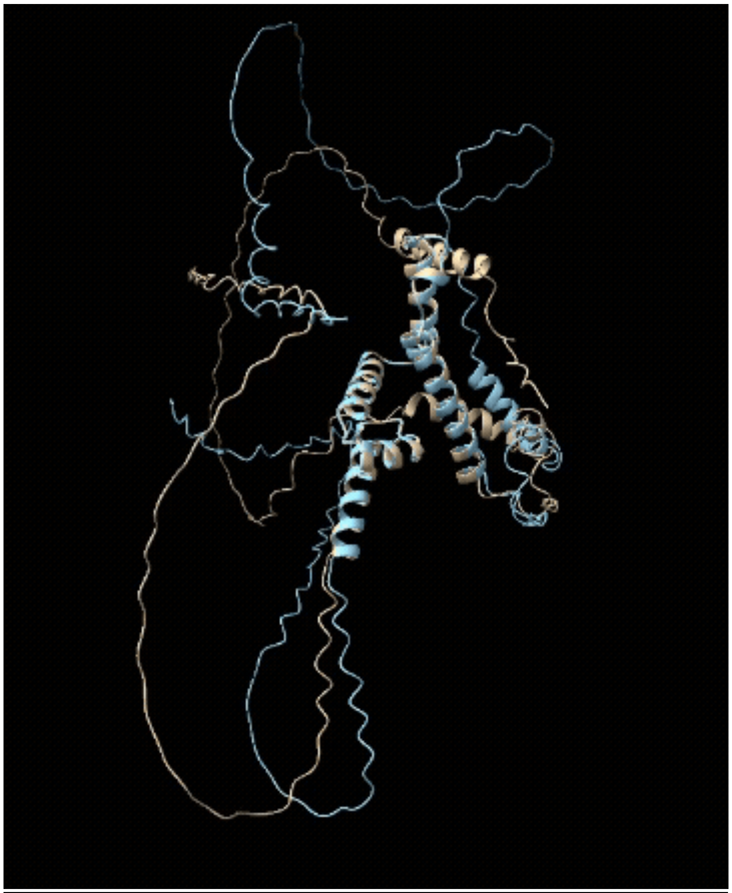
